# Tissue and solid tumor extracellular vesicles are restricted from the circulation by local phagocytes

**DOI:** 10.64898/2026.12.04.769273

**Authors:** Bella H. Won, Klaus Sharra, Janet Sun, Shakti Ramsamooj, Tatiana Lopatina, Samuel B. Hoelscher, Longhui Qiu, Jinghong Tan, Abhilash Barpanda, Sanjana Prudhvi, Edward Kastenhuber, Jason McCormick, Alexander J. Rhee, Diana Wang, Ezequiel C. Dantas, Katelyn Herm, Allison Balocating, Marcus D. Goncalves, Vincent Chan, Aras N. Mattis, Florian A. Karreth, Arun P. Wiita, Michael L. Cheng, Matthew Cooperberg, Mark R. Looney, Lewis C. Cantley, Rohit Bose, Valbona Luga

**Affiliations:** Sandra and Edward Meyer Cancer Center, Weill Cornell Medicine, New York, NY, USA; Department of Medicine, Weill Cornell Medicine, New York, NY, USA; Department of Anatomy, University of California, San Francisco, San Francisco, CA, USA; Medical Scientist Training Program, University of California, San Francisco, San Francisco, CA, USA; Biomedical Sciences Graduate Program, University of California, San Francisco, San Francisco, CA, USA; Department of Medicine, University of California, San Francisco, San Francisco, CA, USA; Department of Laboratory Medicine, University of California, San Francisco, San Francisco, CA, USA; Flow Cytometry Core Facility, Weill Cornell Medicine, New York, NY, USA; Cell and Developmental Biology Program, Weill Cornell Graduate School of Medical Sciences, New York, NY, USA; Helen Diller Family Comprehensive Cancer Center, University of California, San Francisco, San Francisco, CA, USA; Department of Microbiology and Immunology, University of California, San Francisco, San Francisco, CA, USA; Department of Pathology, University of California, San Francisco, San Francisco, CA, USA; Bakar ImmunoX Initiative, University of California, San Francisco, San Francisco, CA, USA; Liver Center, University of California, San Francisco, San Francisco, CA, USA; Eli and Edythe Broad Center of Regeneration Medicine and Stem Cell Research, University of California, San Francisco, San Francisco, CA, USA; Department of Molecular Oncology, H. Lee Moffitt Cancer Center and Research Institute, Tampa, FL, USA; Department of Bioengineering and Therapeutic Sciences, University of California, San Francisco, San Francisco, CA, USA; Department of Urology, University of California, San Francisco, San Francisco, CA, USA; Department of Epidemiology and Biostatistics, University of California, San Francisco, San Francisco, CA, USA; Division of Hematology and Medical Oncology, Department of Medicine, Weill Cornell Medicine, New York, NY, USA; Department of Cell Biology, Harvard Medical School, Boston, MA, USA; Dana-Farber Cancer Institute, Harvard Medical School, Boston, MA, USA; Benioff Initiative for Prostate Cancer Research, University of California, San Francisco, San Francisco, CA, USA; Division of Hematology and Oncology, Department of Medicine, University of California, San Francisco, San Francisco, CA, USA; Bakar Aging Research Institute, University of California, San Francisco, San Francisco, CA, USA

## Abstract

Extracellular vesicles (EVs) from solid tumors are promising liquid biopsy analytes, yet their circulating fraction remains poorly defined. In patients with prostate or lung adenocarcinoma, epithelial EV signal was scarce in plasma despite robust local production. We developed EVRep, a multifunctional reporter, and a matched control, FLG, to distinguish vesicle-associated signal from free reporter, enabling sensitive quantification, fluorescence imaging, and affinity purification. Across ten matched genetically engineered mouse models spanning parenchymal tissues, hematopoietic compartments, and autochthonous solid tumors, tissue EVs were abundant locally but scarce in plasma, whereas hematopoietic EVs predominated. Malignant transformation did not overcome this restriction. Local phagocytes intercepted tissue and solid tumor EVs, with tissue-resident alveolar macrophages showing the greatest uptake in lung models. Pharmacologic phagocyte depletion markedly increased circulating EV representation. These findings identify local phagocytic interception as a modifiable biological barrier between local EV production and systemic dissemination, suggesting opportunities to improve liquid biopsy.

**HIGHLIGHTS:** Epithelial EVs are scarce in patient plasma despite robust local production

Paired EVRep/FLG reporters enable genetic tracing of tissue-specific EVs and their fate in vivo

Local phagocytes restrict tissue and solid tumor EV access to circulation

Pharmacologic targeting of phagocytes increases tissue and solid tumor EVs in plasma

**IN BRIEF:** Won et al. show that diverse tissue and solid tumor EVs are scarce in blood despite robust local production, whereas hematopoietic EVs predominate. Local phagocytes impose a biological barrier between EV production and entry into the circulation.

Pharmacological targeting of this barrier increases circulating tissue and tumor EVs, suggesting a potential route to improve liquid biopsy.

## INTRODUCTION

Extracellular vesicles (EVs) are membrane-enclosed nanoparticles released by virtually all cell types and mediate intercellular communication in diverse processes, including metabolic homeostasis, immune suppression, tumor-stromal signaling, and metastatic niche formation (Chen et al., 2018; Dror et al., 2026; Luga et al., 2012; Poggio et al., 2019; Thomou et al., 2017; Tkach & Théry, 2016). EVs retain both cell-surface features and cargo from their cells of origin, protected within intact lipid bilayers (Casanova-Salas et al., 2024; Skog et al., 2008). These features make solid tumor EVs promising analytes for multimodal tumor profiling complementary to circulating tumor DNA (Allenson et al., 2017; Casanova-Salas et al., 2024; Vitale et al., 2021), with potential applications in early cancer detection and molecular characterization (Greening et al., 2025; Möller & Lobb, 2020; Rayamajhi et al., 2024).

The promise of EV-based liquid biopsies depends on solid tumor EVs reaching the circulation. Numerous studies have detected tumor-associated nucleic acids and proteins in EV-enriched blood preparations (Allenson et al., 2017; Casanova-Salas et al., 2024; Hoshino et al., 2020; Melo et al., 2015; Sharma et al., 2020; Skog et al., 2008; Yang et al., 2017). However, the fraction of the circulating EV pool originating from solid tumors remains poorly defined, and diverges by method (Auber & Svenningsen, 2022; Imanbekova et al., 2025; Y. Li et al., 2020; Sharma et al., 2020). Recent studies have noted limited solid tumor EV signal in blood, even in metastatic disease (Bajo-Santos et al., 2023; Ferguson et al., 2022; Rikkert, de Rond, et al., 2020; Vitale et al., 2021). This limited detection has been attributed to analytical challenges in quantifying rare tumor EVs within complex biofluids (Ferguson et al., 2022; Imanbekova et al., 2025; Rikkert, Beekman, et al., 2020; Zarovni et al., 2025). Notably, clinically available EV-based assays such as those for prostate cancer, e.g. ExoDx (Kretschmer et al., 2022) and miR Sentinel (Wang et al., 2020), analyze urine rather than blood. Whether low circulating tumor EV signal also reflects host biological barriers to tissue-to-blood dissemination remains largely unexplored (van Niel et al., 2022).

Here, we compared epithelial EV signal in plasma with EV production by patient-matched tumors and detection into local biological fluids, finding that epithelial EV signal was uniquely low in plasma. To distinguish circulating scarcity from limited detection sensitivity, and tracing EVs in vivo from defined cellular populations, we developed the paired EVRep and FLG reporters, enabling sensitive quantification, fluorescence imaging, and affinity recovery of EV populations while controlling for non-EV-associated reporter signal. We incorporated each reporter across ten genetically engineered mouse models spanning parenchymal tissues, hematopoietic compartments, and autochthonous solid tumors. Across these models, robust local tissue and tumor EV production contrasted with minimal representation in plasma, whereas hematopoietic EVs dominated the circulation. We identify local phagocyte interception as a mechanism restricting tissue and solid tumor EV dissemination into the circulation. Pharmacological disruption of this barrier markedly increases the circulating representation of tissue and solid tumor EVs. These findings distinguish local EV production from systemic access and identify a modifiable biological constraint with implications for liquid biopsy.

## RESULTS

### Epithelial extracellular vesicles are scarce in adenocarcinoma patient plasma despite robust local production

To assess the circulating representation of epithelial EVs in patients with solid tumors, we examined plasma from patients with localized prostate adenocarcinoma (majority with high-risk of recurrence (Punnen et al., 2014)) or metastatic lung adenocarcinoma (Tables S1-S2). EpCAM was selected as an epithelial surface-protein marker that is enriched on carcinoma EVs (Supplementary Fig. 1-1) (Menz et al., 2024). Plasma was stained with antibodies against EpCAM and other EV surface markers including CD81, followed by ultracentrifugation to recover EV-enriched material for nanoscale flow cytometry. Using two independent EpCAM antibodies, EpCAM-positive EV signal was detected only marginally above matched isotype controls in plasma from patients with either cancer type, despite robust CD81-positive EV signal (Fig. 1A–C; Supplementary Fig. 1-2A–B). EpCAM-positive EV signal was similarly scarce in plasma from healthy donors, whereas EV signals bearing hematopoietic markers, including CD45 and CD41 (Arraud et al., 2014; Berckmans et al., 2019; Holcar et al., 2025), were readily detected.

**Figure 1.**
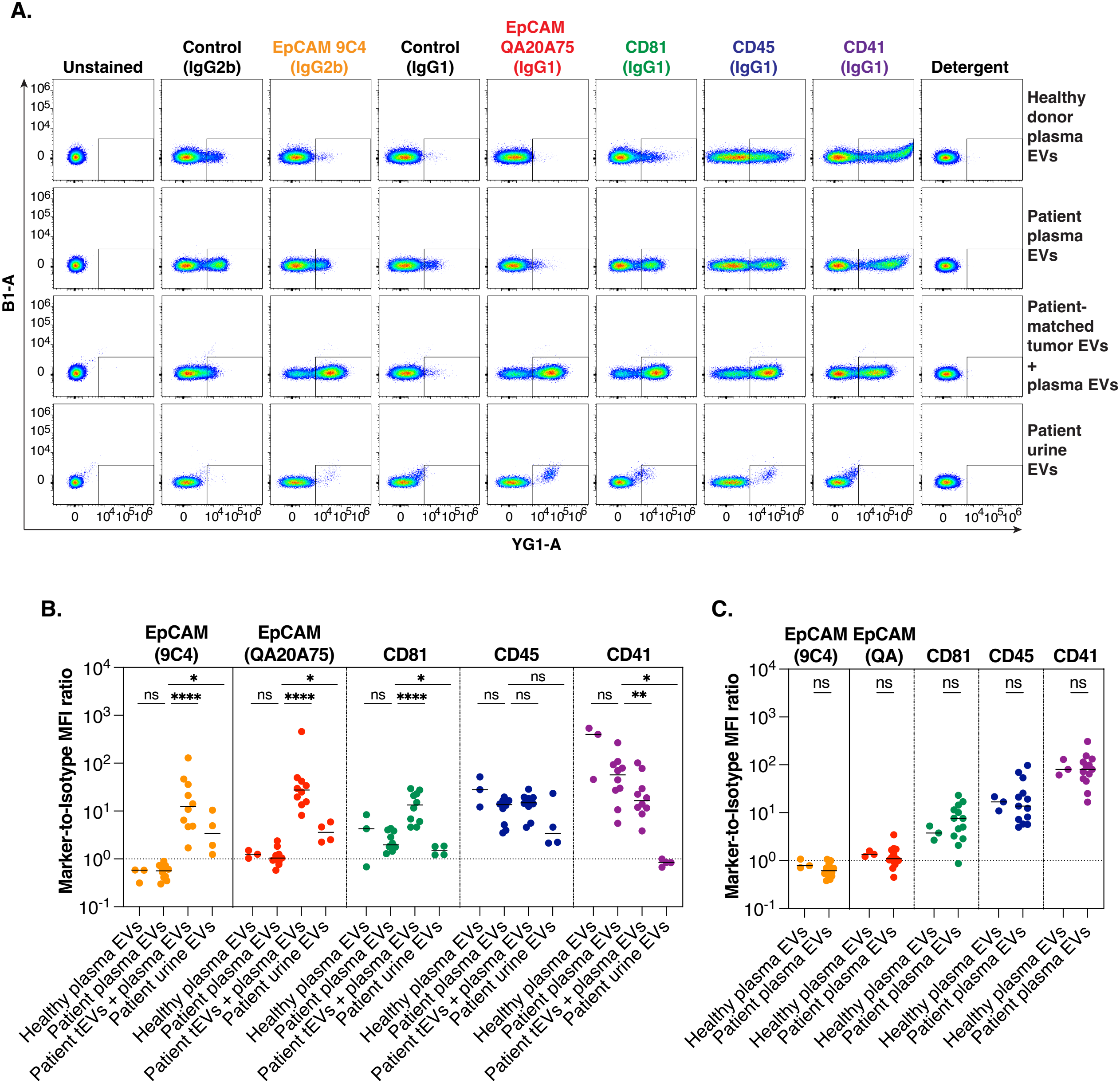
Adenocarcinoma-derived extracellular vesicles are minimally represented in patient plasma. **(A)** Representative nanoscale flow cytometry of EV-enriched preparations from healthy donor plasma, prostate adenocarcinoma patient plasma, patient plasma supplemented with patient-matched tumor EVs, and patient-matched urine. Samples were stained for EpCAM (clones 9C4 and QA20A75), CD81, CD45, or CD41 with matched isotype controls. Detergent treatment assessed membrane-associated signal. YG1-A, yellow-green detector channel used for PE-antibody fluorescence; B1-A, blue detector channel used for autofluorescence. Gates are shown for visualization; quantitative analysis is defined in Supplementary Fig. 1-2. **(B)** Quantification of EpCAM (clones 9C4 and QA20A75), CD81, CD45, and CD41 staining in healthy donor plasma (n = 3), prostate adenocarcinoma patient plasma (n = 10), patient plasma supplemented with patient-matched tumor EVs (n = 10), and patient-matched urine (n = 4). Data are marker-to-isotype mean fluorescence intensity (MFI) ratios; horizontal lines indicate medians. Welch’s t tests were used to compare healthy donor and patient plasma; paired t tests were used to compare patient plasma with matched tumor-EV (tEV)-supplemented plasma and matched urine. All tests were performed after log10 transformation. ns, not significant; *P < 0.05, **P < 0.01, ****P ≤ 0.0001. **(C)** Quantification of EpCAM (clones 9C4 and QA20A75), CD81, CD45, and CD41 staining in healthy donor plasma (n = 3) and metastatic lung adenocarcinoma patient plasma (n = 13). Data are marker-to-isotype MFI ratios; horizontal lines indicate medians. Welch’s t tests were performed after log10 transformation; ns, not significant.

To distinguish low circulating abundance from limited assay sensitivity, we examined EpCAM-positive EV signal in other patient-matched biological samples. EpCAM-positive EV signal was readily detected in plasma supplemented with EVs from the patient-matched tumor (Fig. 1A–B) and endogenously within patient-matched urine. EpCAM-positive EV signal was also readily detected in conditioned media from LNCaP prostate adenocarcinoma and H2009 lung adenocarcinoma cells (Supplementary Fig. 1-2C–D). Consistent with these findings, total plasma nanoparticle concentrations were not increased in patients with prostate or lung cancer relative to healthy donors (Supplementary Fig. 1-3, Table S3). Together, these results demonstrate that robust local production and secretion of epithelial EVs do not translate into readily detectable EV signal in plasma, raising the possibility that tissue-to-blood EV dissemination is biologically restricted.

### EVRep is a trifunctional reporter for extracellular vesicle isolation, visualization, and quantification

To enable multimodal analysis of EVs in nanoparticle-rich biofluids such as plasma, we engineered the trifunctional <u>E</u>xtracellular <u>V</u>esicle <u>Rep</u>orter (EVRep), which integrates a 3×FLAG affinity tag, NanoLuc luciferase, and eGFP fluorescence with a truncated form of PTGFRN, an EV-enriched single-pass transmembrane protein used to target the reporter to EVs (Fig. 2A; Supplementary Fig. 2-1A) (Abache et al., 2007; Charrin et al., 2001; Luga et al., 2012). As a matched non-targeted control, we generated the FLG reporter, which contains the same 3×<u>F</u>LAG-Nano<u>L</u>uc-e<u>G</u>FP module but lacks the PTGFRN EV-targeting domain. We also generated alternative PTGFRN-, CD81-, and palmitoylation-based reporters to benchmark EVRep performance (Dooley et al., 2021; Lai et al., 2015; Luga et al., 2012) (Supplementary Figs. 2-1 and 2-2).

**Figure 2.**
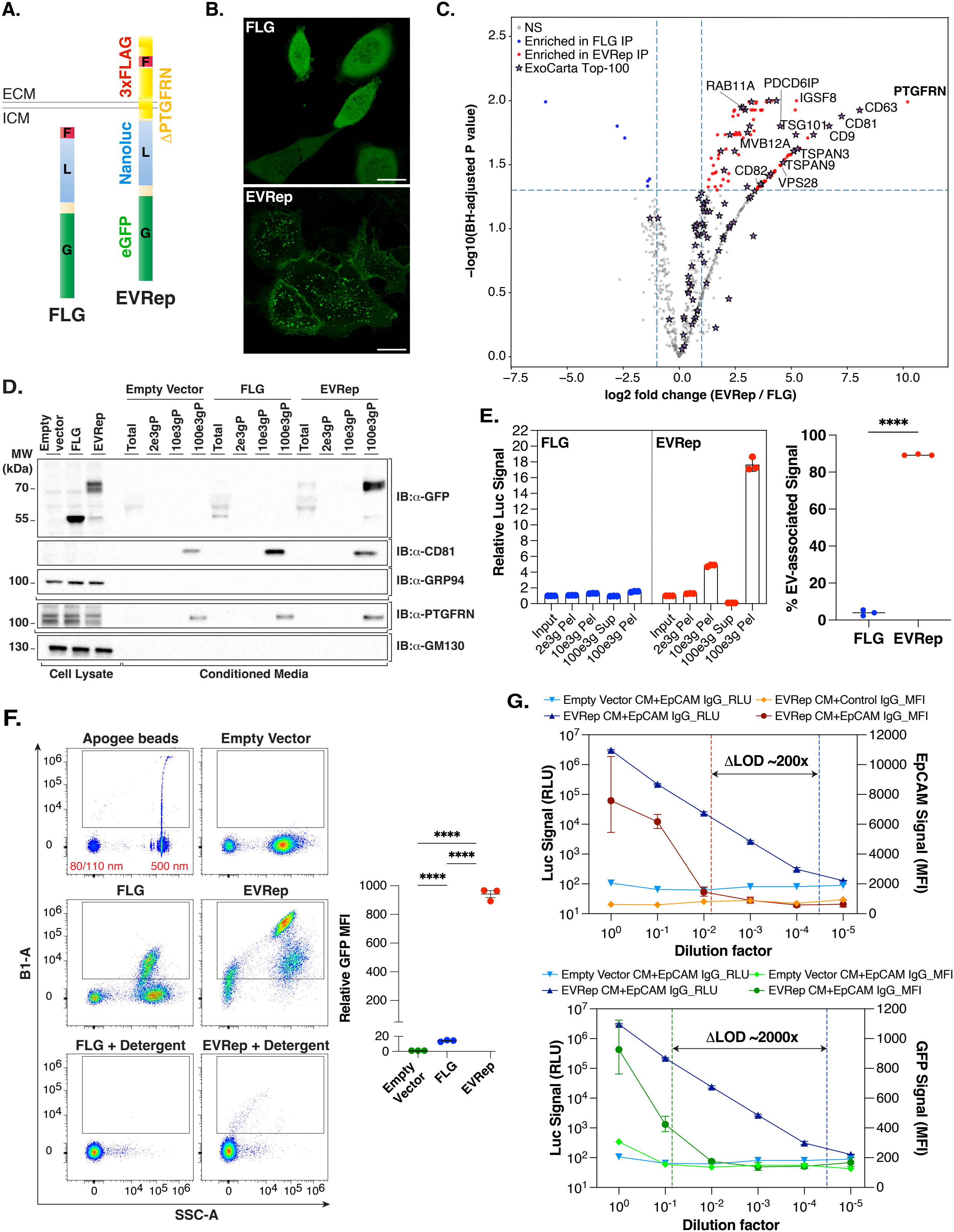
EVRep is a highly sensitive, multimodal reporter for extracellular vesicle visualization, quantification, and biochemical isolation. **(A)** Schematic of FLG and EVRep reporter constructs. EVRep contains N- and C-terminal PTGFRN-derived segments fused to a 3×FLAG (F) epitope tag, NanoLuc (L) luciferase, and monomeric eGFP (G); FLG contains the same reporter module without PTGFRN-derived sequences. ECM, extracellular matrix; ICM, intracellular matrix. **(B)** Representative GFP confocal images of live A549 cells expressing FLG or EVRep. Scale bar, 20 μm. Representative videos are shown in Movies S1 and S2. **(C)** Proteomic analysis of anti-FLAG immunoprecipitates (IP) from conditioned medium of FLG- and EVRep-expressing 293CT cells (n = 3 independent cultures and immunoprecipitation preparations per group). Volcano plot shows proDA-estimated log₂ fold change in protein abundance (EVRep/FLG) versus −log₁₀(Benjamini–Hochberg-adjusted P value). Positive and negative fold changes indicate enrichment in EVRep and FLG immunoprecipitates, respectively. Differential enrichment was assessed using two-sided Wald tests in proDA, which models abundance-dependent missingness without imputation. Dashed lines indicate thresholds of adjusted P = 0.05 and log₂ fold change = ±1. Proteins meeting adjusted P < 0.05 and |log₂ fold change| ≥ 1 are shown in red (EVRep-enriched) or blue (FLG-enriched); remaining proteins are shown in gray. Selected EV-associated proteins are labeled, and ExoCarta Top-100 proteins are marked with stars. **(D)** Immunoblot analysis of conditioned-medium fractions from empty-vector-, FLG-, and EVRep-expressing 293CT cells following sequential centrifugation at 2,000 × g, 10,000 × g, and 100,000 × g. Blots were probed for GFP and endogenous CD81, PTGFRN, GRP94 and GM130. P, pellet; MW, molecular weight. **(E)** NanoLuc activity across unwashed conditioned-medium fractions from FLG- and EVRep-expressing 293CT cells (n = 3 biological replicates). Left, activity normalized to input, shown as mean ± SEM. Right, EV-associated signal, calculated as the percentage of input activity depleted from the 100,000 × g Sup; horizontal lines indicate medians. Statistics: paired t test; ****P = 0.0002. **(F)** Representative nanoscale flow cytometry of EV-enriched preparations from empty-vector-, FLG-, and EVRep-expressing 293CT cells. Detergent treatment was used to assess membrane-associated GFP signal. Apogee reference bead sizes are indicated. SSC-A, side scatter area; B1-A, blue detector channel used for GFP and autofluorescence. Right, GFP MFI normalized to empty-vector control (n = 3 biological replicates); data are mean ± SEM. Statistics: ordinary one-way ANOVA with Tukey’s multiple-comparisons test after log10 transformation; ****P < 0.0001. **(G)** Limit-of-detection analysis of NanoLuc activity, EpCAM immunofluorescence, and EVRep-associated GFP fluorescence in serial dilutions of H2009 conditioned medium (CM) in human serum solution. EVRep CM stained with EpCAM was analyzed in n = 3 independent dilution series; empty-vector CM stained with EpCAM and EVRep CM stained with control IgG were each analyzed in n = 1 dilution series. EV-enriched pellets were divided for NanoLuc assay and nanoscale flow cytometry. Top, NanoLuc versus EpCAM detection; bottom, NanoLuc versus GFP detection. For EVRep CM stained with EpCAM, data are mean ± SEM. Dashed lines indicate assay detection limits. RLU, relative light units.

Consistent with their respective targeting sequences, EVRep exhibited a predominantly punctate intracellular distribution, whereas FLG was diffusely localized throughout the cytoplasm (Fig. 2B; Supplementary Fig. 2-1B, Movies S1-S2). Anti-FLAG affinity purification from conditioned medium followed by mass spectrometry revealed strong enrichment of canonical EV proteins in EVRep immunoprecipitates relative to FLG, including multiple tetraspanins, ESCRT-associated proteins, and members of the ExoCarta Top-100 EV proteome (Keerthikumar et al., 2016) (Fig. 2C; Supplementary Fig. 2-3). Consistent with these findings, sequential ultracentrifugation of conditioned medium revealed preferential partitioning of EVRep into EV-enriched fractions together with endogenous PTGFRN, CD81 and CD63 (Fig. 2D; Supplementary Fig. 2-2B). In contrast, FLG partitioning was comparable to endogenous actin (Supplementary Fig. 2-2B). NanoLuc activity from EVRep-expressing cells preferentially partitioned into EV-enriched fractions and showed substantially greater EV association than FLG and other EV-based reporter designs (Fig. 2E; Supplementary Fig. 2-2C-D). By nanoscale flow cytometry, GFP fluorescence was readily detected in EV preparations from EVRep-expressing cells and was abolished by detergent, consistent with association with membrane-enclosed EVs (Fig. 2F, Supplementary Fig. 2-4E). Neither EVRep nor FLG reporter altered extracellular particle concentration or size distribution (Supplementary Fig. 2-4A-D).

Finally, we compared the analytical sensitivity of EVRep NanoLuc with direct detection of the epithelial EV marker EpCAM. Serial dilution of conditioned medium from EVRep-expressing H2009 adenocarcinoma cells into human serum demonstrated that NanoLuc activity remained detectable across a ∼200-fold greater dilution range than EpCAM nanoscale flow cytometry and a ∼2000-fold greater range than EVRep GFP fluorescence by nanoscale flow cytometry (Fig. 2G; Supplementary Fig. 2-5). Thus, EVRep enables highly sensitive luciferase-based quantification while simultaneously allowing for fluorescence visualization and affinity purification of EV cargo.

### EVRep enables organism-wide tracking of extracellular vesicles

To track EVs in vivo, we generated doxycycline-inducible EVRep and FLG reporter mice by targeting the reporter cDNAs to the Col1a1 locus of KH2 embryonic stem cells under control of a tetracycline-responsive promoter (Beard et al., 2006). KH2 cells harbor M2rtTA downstream of the endogenous Rosa26 promoter, enabling temporally controlled systemic reporter expression following doxycycline administration (Fig. 3A). EVRep was robustly induced across multiple tissues, as demonstrated by whole-body bioluminescence imaging, GFP immunohistochemistry, and biochemical analysis (Fig. 3B-C; Supplementary Fig. 3-1). Consistent with temporal control of reporter expression, serum NanoLuc signal was low before induction and increased markedly following doxycycline administration in both FLG- and EVRep-expressing mice (Fig. 3D).

**Figure 3.**
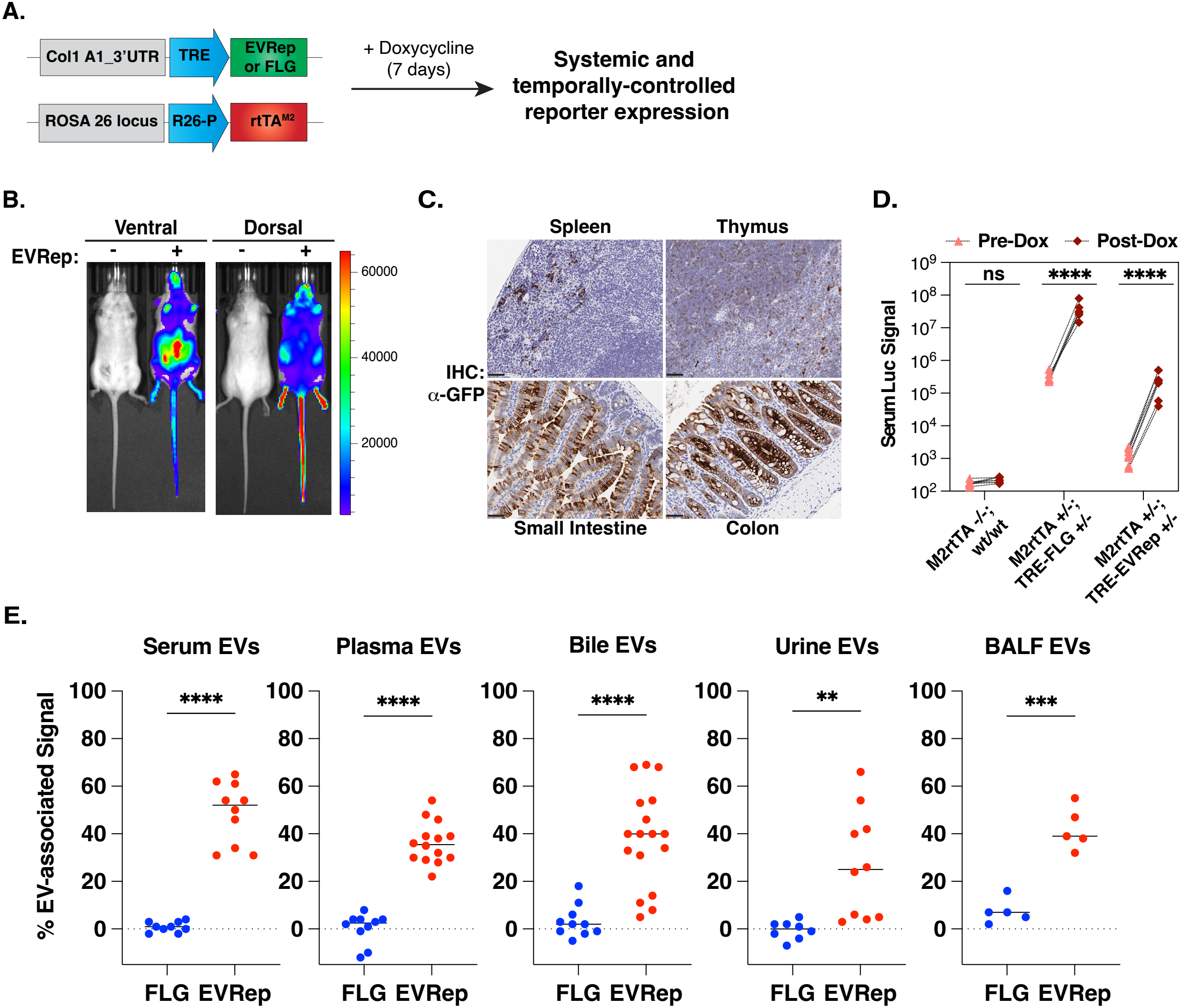
EVRep enables quantitative tracking of extracellular vesicles in vivo. **(A)** Schematic of the systemic doxycycline-inducible reporter model, with TRE-EVRep or TRE-FLG targeted to the Col1a1 3′ UTR and M2rtTA at the Rosa26 locus. R26-P: Rosa26 promoter. **(B)** Representative whole-body bioluminescence imaging of control and EVRep-expressing mice following doxycycline treatment. **(C)** Representative GFP immunohistochemistry of spleen, thymus, small intestine, and colon from control and EVRep-expressing mice (n = 2) following doxycycline treatment. Scale bars, 100 μm. **(D)** Serum NanoLuc activity before and after doxycycline treatment in control (n = 8), FLG (n = 6), and EVRep (n = 7) mice; measurements are paired. Statistics: two-way repeated-measures ANOVA with Šídák’s multiple-comparisons test after log10 transformation; ns, not significant; ****P < 0.0001. **(E)** EV-associated reporter signal in serum (FLG, n = 9; EVRep, n = 10), plasma (n = 10; 14), bile (n = 10; 17), urine (n = 8; 10), and BAL fluid (n = 5; 5) from FLG- and EVRep-expressing mice. Horizontal lines indicate medians. Statistics: two-tailed Welch’s t tests; **P = 0.0041, ***P = 0.0002, ****P < 0.0001.

Reporter expression did not alter body weight or circulating nanoparticle concentration or size distribution (Supplementary Fig. 3-2).

We next asked whether the paired EVRep/FLG system could track EVs across diverse biofluids in vivo. Serum, plasma, bile, urine, and bronchoalveolar lavage (BAL) fluid were collected from systemically expressing EVRep and FLG mice and subjected to sequential ultracentrifugation. Across every biofluid examined, EVRep-associated NanoLuc activity preferentially partitioned into EV-enriched fractions, with substantially greater EV association than FLG (Fig. 3E; Supplementary Fig. 3-3A-E). These findings establish the paired EVRep/FLG system for organism-wide tracing EVs across diverse biofluids in vivo.

### Tissue-derived extracellular vesicles are scarce in plasma, whereas hematopoietic extracellular vesicles are abundant

Our analysis of adenocarcinoma patients and healthy donors suggested that epithelial EVs are minimally represented in plasma despite their ready detection in local biological compartments (Fig. 1). We therefore asked whether limited circulating representation is a broader property of tissue EVs. To trace EVs from defined tissues, we crossed TRE-EVRep and TRE-FLG mice with the Cre-dependent CAGs-LSL-rtTA3 allele, enabling doxycycline-inducible reporter expression within Cre-targeted cell populations (Dow et al., 2014) (Fig. 4A).

**Figure 4.**
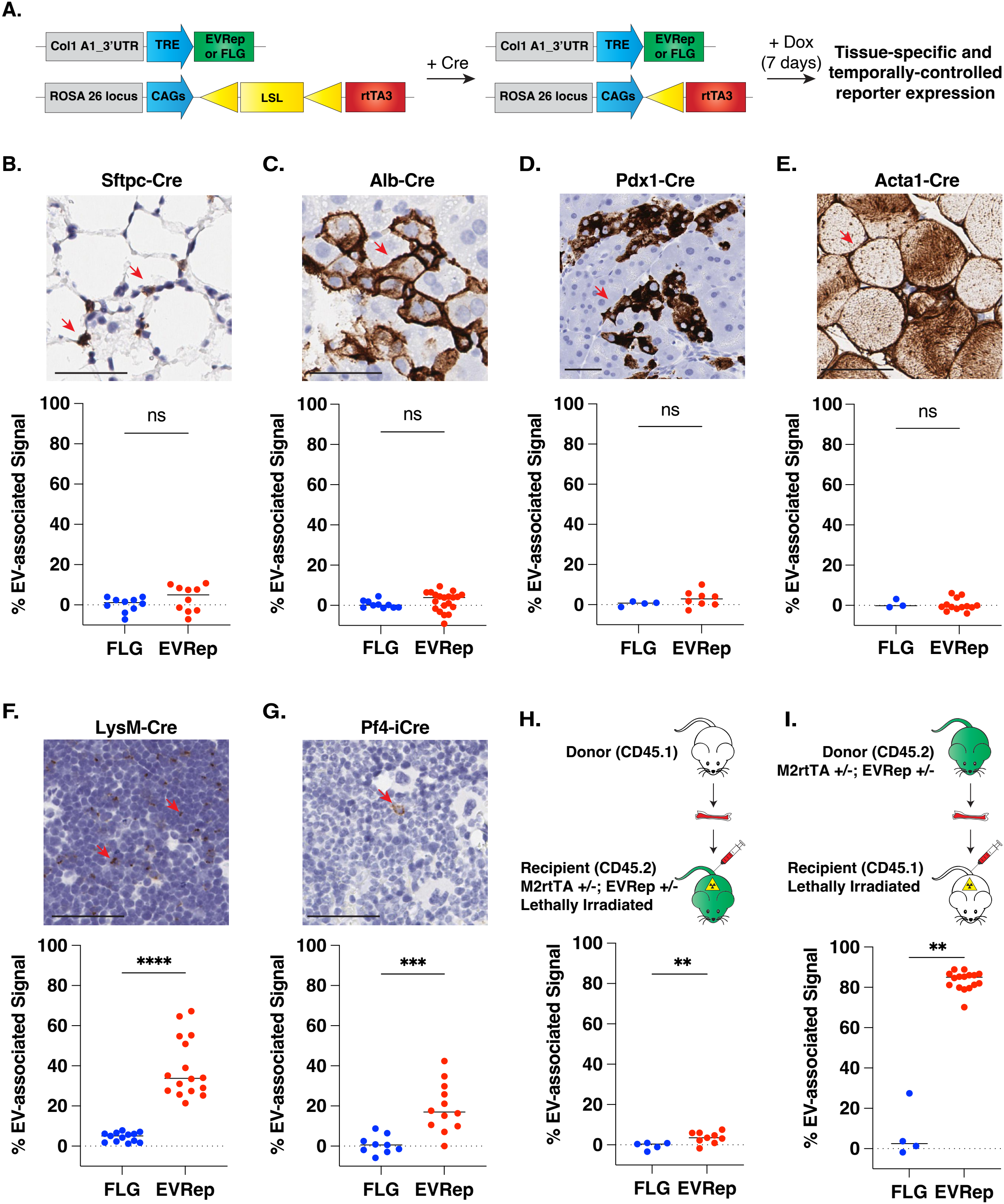
Tissue-derived extracellular vesicles are scarce in circulation, whereas hematopoietic extracellular vesicles are abundant **(A)** Schematic of the tissue-restricted, doxycycline-inducible reporter strategy. Tissue-specific Cre-mediated excision of the LSL (loxP-Stop-loxP) cassette enables rtTA3 expression from the CAGs promoter and doxycycline-dependent induction of TRE-EVRep or TRE-FLG. **(B–G)** Representative GFP immunohistochemistry and plasma EV-associated reporter signal from FLG- and EVRep-expressing mice targeted by Sftpc-CreERT2 (**B**; lung; n = 10/group), Alb-Cre (**C**; liver; FLG, n = 10; EVRep, n = 20), Pdx1-Cre (**D**; pancreas; FLG, n = 4; EVRep, n = 8), Acta1-Cre (**E**; skeletal muscle; FLG, n = 3; EVRep, n = 13), LysM-Cre (**F**; thymus; FLG, n = 13; EVRep, n = 16), or Pf4-iCre (**G**; bone marrow; FLG, n = 9; EVRep, n = 12). Scale bars, 50 μm (**B, C, E–G**) and 100 μm (**D**). Horizontal lines indicate medians. Statistics: Welch’s t tests; **B–E**, ns, not significant; **F**, ****P < 0.0001; **G**, ***P = 0.00024. **(H–I)** Reciprocal bone marrow chimeras restricting reporter expression to radioresistant host tissues (**H**; FLG, n = 5; EVRep, n = 9) or donor-derived hematopoietic cells (**I**; FLG, n = 4; EVRep, n = 16). Bottom, plasma EV-associated reporter signal. Horizontal lines indicate medians. Statistics: Welch’s t tests; **H**, **P = 0.00775; **I**, **P = 0.00117.

We first examined EVs originating from parenchymal tissues using Cre drivers targeting alveolar epithelial cells (Sftpc-CreERT2), hepatocytes (Alb-Cre), digestive-system tissues (Pdx1-Cre), and skeletal muscle (Acta1-Cre). In each model, tissue-restricted reporter expression was confirmed by GFP immunohistochemistry, tissue NanoLuc activity and/or biochemical analysis (Fig. 4B-E; Supplementary Figs. 4-1–4-4). Despite robust tissue-restricted reporter expression, EVRep signal in plasma EV fractions remained low and not significantly greater than matched FLG signal across all four parenchymal models (Fig. 4B-E).

Importantly, the minimal representation of tissue EVs in plasma did not reflect limited local EV production. In Sftpc-CreERT2 mice, EVRep signal was strongly enriched in EV fractions isolated from bronchoalveolar lavage (BAL) fluid relative to matched FLG animals (Supplementary Fig. 4-1F). Similarly, in Alb-Cre mice, EVRep signal preferentially partitioned into EV-enriched fractions isolated from liver tissue (Supplementary Fig. 4-2E). Together with the robust tissue-restricted reporter expression in the Pdx1-Cre and Acta-Cre models, these results demonstrate that EVs produced by diverse parenchymal tissues can be abundant locally yet remain minimally represented in the circulation.

We next examined hematopoietic EVs across two additional mouse models using Cre drivers targeting myeloid cells (LysM-Cre) and megakaryocyte/platelet-associated lineages (Pf4-iCre). In contrast to the parenchymal models, EVRep signal was readily detected in plasma EV fractions from both LysM-Cre and Pf4-iCre mice (Fig. 4F-G; Supplementary Figs. 4-5 and 4-6). EVRep signal also preferentially partitioned into EV-enriched fractions from hematopoietic compartments, including bone marrow and thymus (Supplementary Figs. 4-5F-G and 4-6F-G). However, because both Cre models revealed reporter activity outside hematopoietic compartments, they could not definitively establish the cellular origin of circulating EVs.

To distinguish hematopoietic from non-hematopoietic sources of circulating EVs, we generated reciprocal bone marrow chimeras in which EVRep expression was restricted either to radioresistant host parenchymal tissues or to donor-derived hematopoietic cells (Fig. 4H-I; Supplementary Fig. 4-7A-B). When EVRep expression was confined to radioresistant host parenchymal tissues, EVRep signal remained near background in plasma EV fractions (Fig. 4H; Supplementary Fig. 4-7C). In contrast, when EVRep expression was confined to donor-derived hematopoietic cells, EVRep signal was strongly enriched in circulating EV fractions (Fig. 4I; Supplementary Fig. 4-7D).

Together, these findings demonstrate that tissue of origin strongly shapes the circulating EV pool. EVs from diverse parenchymal tissues remained minimally represented despite robust local production, whereas hematopoietic EVs were strongly represented in the circulation.

### Solid tumor extracellular vesicles are scarce in plasma despite robust local production

We next asked whether malignant transformation overcomes the limited representation of tissue EVs in circulation. To trace solid tumor EVs in vivo, we crossed the EVRep/FLG alleles with three Cre-driven genetically engineered mouse models spanning distinct tumor types and oncogenic drivers: Braf^V600E^;Pten-deficient melanoma, Rb1/Pten/Trp53-deficient lung tumors, and Kras^G12D^;Stk11-deficient lung tumors (Fig. 5A,C,E).

**Figure 5.**
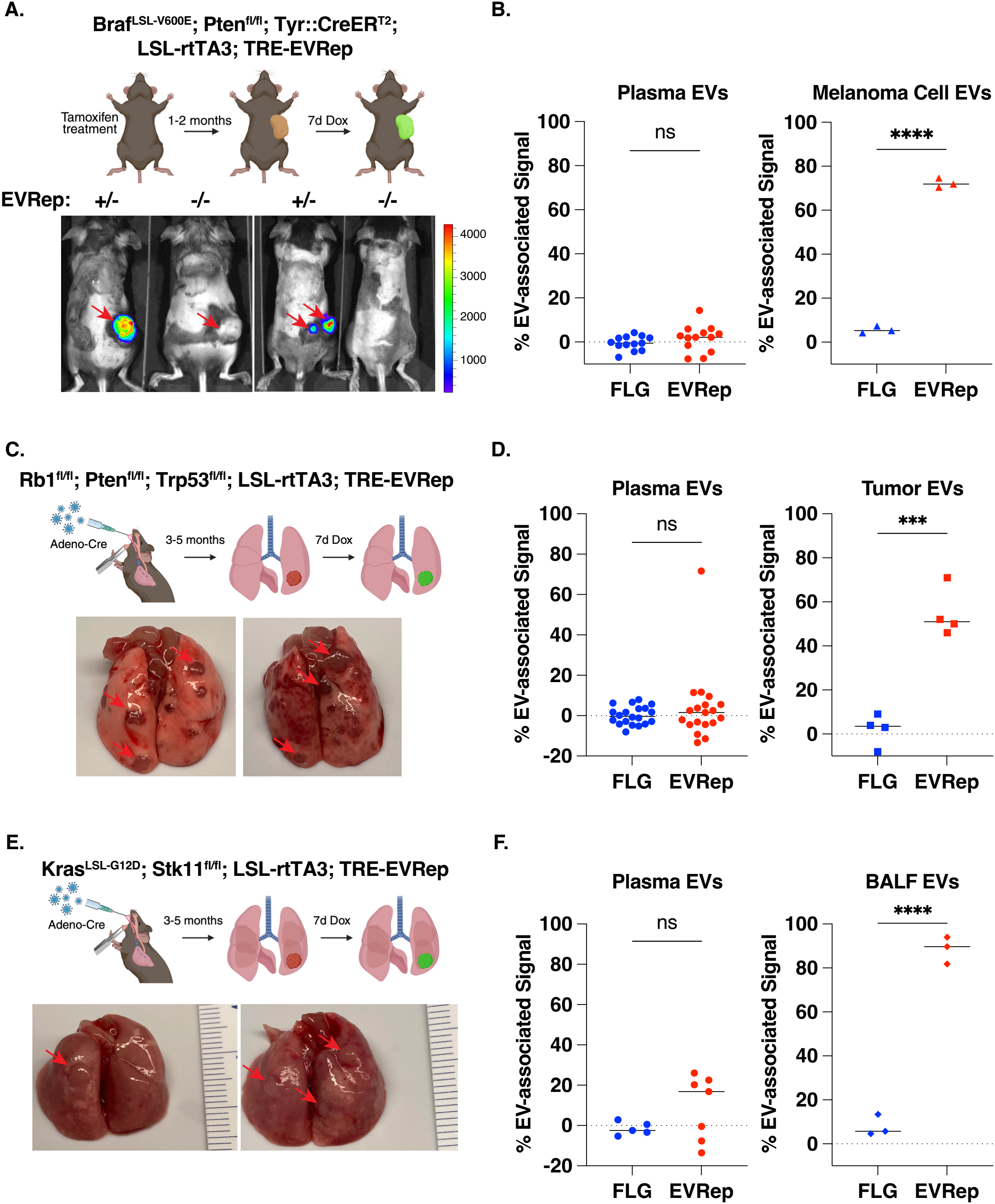
Solid tumor extracellular vesicles are minimally represented in plasma despite robust local production. **(A)** Schematic of the Braf^LSL-V600E^;Pten-deficient melanoma model and representative whole-body bioluminescence images (n = 3). Controls include a reporter-negative tumor-bearing mouse and a Braf-WT, reporter-negative mouse. Arrows point to tumors. Dox, doxycycline. **(B)** Plasma EV-associated reporter signal from melanoma-bearing mice (FLG, n = 12; EVRep, n = 12) and EV-associated reporter signal in conditioned medium from tumor-derived melanoma cultures (FLG, 3 independent lines Mel_F1/Mel_F2/Mel_F3; EVRep, 3 independent lines Mel_E1/Mel_E2/Mel_E3). Horizontal lines indicate medians. Statistics: Welch’s t test; plasma, ns (not significant); cell lines, ****P <0.0001. **(C)** Top, schematic of the Rb1/Pten/Trp53-deficient lung tumor model; bottom, representative tumor-bearing lungs. Arrows indicate lung tumors. **(D)** Plasma (FLG, n = 20; EVRep, n = 19) and tumor-tissue (n = 4/group) EV-associated reporter signal. Horizontal lines indicate medians. Statistics: Welch’s t tests; plasma, ns (not significant); tumor tissue, ***P = 0.0004. **(E)** Top, schematic of the Kras^LSL-G12D^; Stk11-deficient lung tumor model. Bottom, representative lung tumors. Arrows indicate lung tumors. **(F)** Plasma (FLG, n = 5; EVRep, n = 7) and BALF (n = 3/group) EV-associated reporter signal from Kras/Stk11 lung tumor-bearing mice. Horizontal lines indicate medians. Statistics: Welch’s t tests; plasma, ns (not significant); BALF, ****P < 0.0001.

We first examined the melanoma model (Dankort et al., 2009), confirming that EVRep was robustly expressed in both melanotic and amelanotic tumors by immunohistochemistry, NanoLuc activity, and immunoblotting (Fig. 5A; Supplementary Fig. 5-1A-C). EVRep signal was strongly enriched in EV fractions from conditioned medium of ex vivo melanoma cells relative to FLG, demonstrating robust solid tumor EV production (Fig. 5B; Supplementary Fig. 5-1F). Despite this, EVRep signal remained minimal in plasma EV fractions (Fig. 5B; Supplementary Fig. 5-1D-E).

We next examined the Rb1/Pten/Trp53-deficient lung tumor model (Cui et al., 2014; Meuwissen et al., 2003). EVRep signal was readily detected in tumor tissue and in EV fractions isolated directly from tumor tissue (Fig. 5C-D; Supplementary Fig. 5-2A-F). However, EVRep signal was minimal in matched plasma EV fractions (Fig. 5D; Supplementary Fig. 5-2D-F) and plasma nanoparticle concentration was not increased in tumor-bearing mice compared to mice lacking visible tumors (Supplementary Fig. 5-4). Similarly, Kras^G12D^;Stk11-deficient lung tumors (Ji et al., 2007) robustly expressed EVRep, and EVRep signal was strongly enriched in EV fractions isolated from BAL fluid of tumor-bearing mice (Fig. 5E-F; Supplementary Fig. 5-3). Despite robust local EV release, tumor EVRep signal remained low in plasma EV fractions (Fig. 5F; Supplementary Fig. 5-3C-D).

Collectively, these findings demonstrate that malignant transformation does not overcome the limited representation of solid tumor EVs in circulation. Across three genetically engineered solid tumor models, tumor EVs were robustly produced and readily detected in local compartments, yet remained minimally represented in plasma.

### Phagocytes locally restrict dissemination of tissue and solid tumor extracellular vesicles into the circulation

The minimal representation of tissue and solid tumor EVs in plasma, despite robust local production, suggested they may be intercepted before reaching the circulation. Because phagocytes efficiently internalize EVs (Imai et al., 2015; Scott et al., 2021; Takahashi et al., 2013; Verweij et al., 2019), we hypothesized that phagocytes locally restrict tissue-to-blood EV dissemination. To test this, we depleted phagocytes using clodronate-loaded liposomes (Van Rooijen & Sanders, 1994) (Supplementary Fig. 6-1). Across Cre-driven models expressing EVRep specifically in lung epithelium, hepatocytes, or digestive-system tissues, clodronate treatment substantially increased the proportion of circulating EVRep signal in EV-enriched fractions relative to the matched FLG animals (Fig. 6A; Supplementary Fig. 6-2A-C). Similar increases were observed in mice bearing EVRep-expressing melanoma or Rb1/Pten/Trp53-deficient lung tumors (Fig. 6A; Supplementary Fig. 6-2D-E). Thus, phagocyte depletion increases the circulating representation of tissue and solid tumor EVs that are otherwise scarce in plasma.

**Figure 6.**
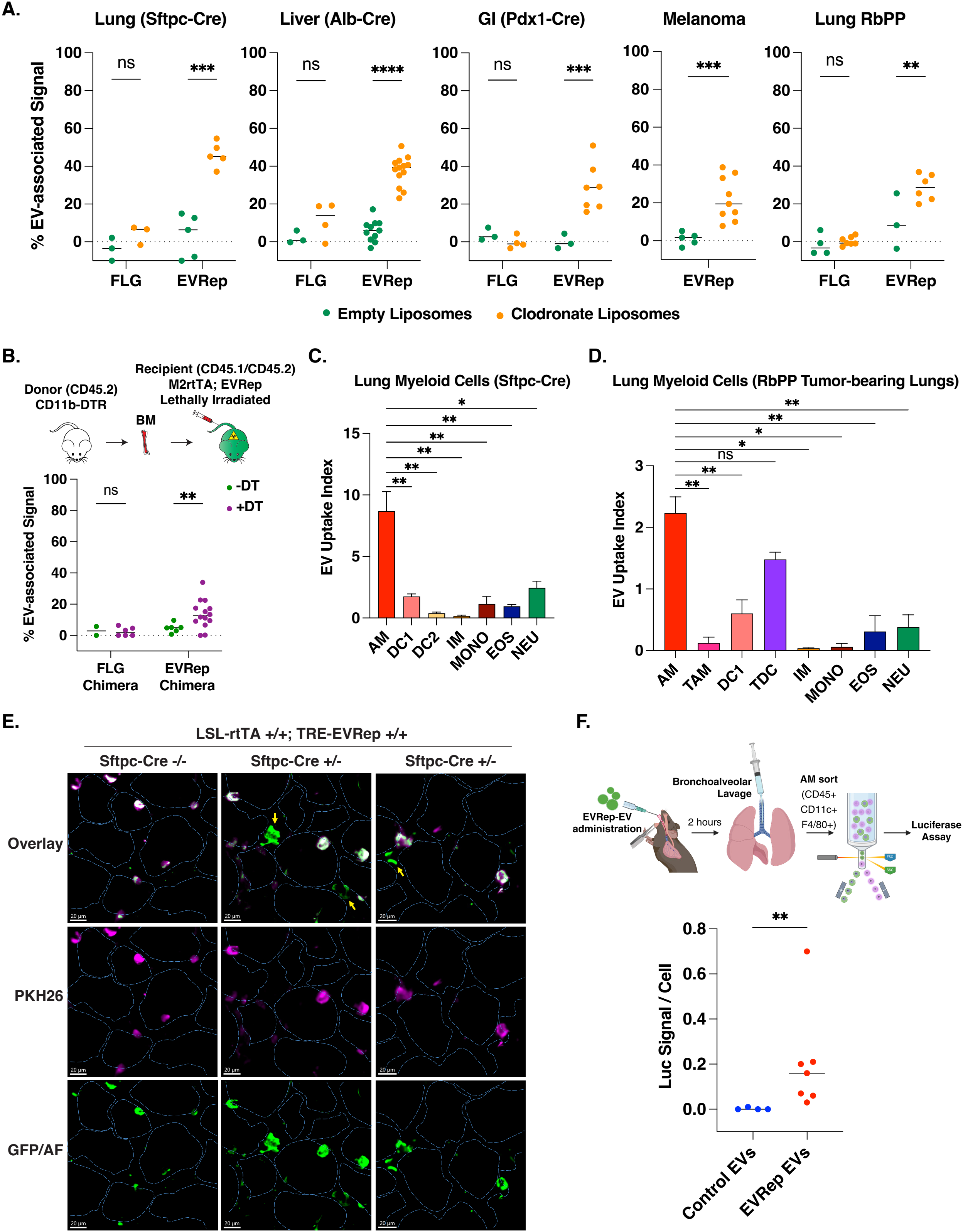
Local phagocytes restrict dissemination of tissue and tumor extracellular vesicles into the circulation. **(A)** Plasma EV-associated reporter signal following empty- or clodronate-liposome treatment in Sftpc-CreERT2 (FLG, n = 3/group; EVRep, n = 5/group), Alb-Cre (FLG, n = 3/4; EVRep, n = 11/13), Pdx1-Cre (FLG, n = 3/4; EVRep, n = 3/7), melanoma (EVRep, n = 5/9), and RbPP lung tumor (FLG, n = 4/7; EVRep, n = 3/6) models; n values indicate empty/clodronate groups, respectively. Horizontal lines indicate medians. Statistics: Welch’s t tests; FLG comparisons, ns; EVRep: Sftpc-CreERT2, ***P = 0.0003; Alb-Cre, ****P < 0.0001; Pdx1-Cre, ***P = 0.0006; melanoma, ***P = 0.0004; RbPP, **P = 0.0044. ns, not significant. **(B)** Top, bone marrow (BM) chimera strategy for diphtheria toxin-mediated depletion of donor-derived CD11b-DTR cells in EVRep-expressing recipients. Bottom, plasma EV-associated reporter signal in saline- (−DT) and DT-treated (+DT) mice (FLG chimera, n = 2/6; EVRep chimera, n = 6/14). Horizontal lines indicate medians. Statistics: Welch’s t tests; FLG, ns; EVRep, **P = 0.0049. ns, not significant. **(C–D)** EVRep uptake index of lung myeloid populations from Sftpc-CreERT2 mice (**C**; n = 11) and RbPP tumor-bearing mice (**D**; n = 3). Data are mean ± SEM. Statistics: repeated-measures one-way ANOVA with Geisser–Greenhouse correction and Dunnett’s multiple-comparisons test versus AM; *P < 0.05, **P < 0.01; ns, not significant. AM, alveolar macrophages; TAM, tumor-associated macrophages; DC1/2, dendritic cells; TDC, tumor-associated dendritic cells; IM, interstitial macrophages; MONO, monocytes; EOS, eosinophils; NEU, neutrophils. **(E)** Representative intravital lung microscopy of Sftpc-CreERT2-negative (n = 1) and -positive (n = 2) TRE-EVRep mice showing GFP/autofluorescence (AF) (green) and PKH26-labeled alveolar macrophages (magenta). White, merged image of the green and magenta channels. Cyan dashed lines outline the alveolar structure. Yellow arrows indicate EVRep-expressing alveolar type II (AT2) epithelial cells. Scale bars, 20 μm. **(F)** Top, EVRep-positive or control EV preparations were delivered intratracheally, followed by sorting of alveolar macrophages. Bottom, quantification of EVRep-associated signal in AMs from mice receiving control EVs (n = 4) or EVRep-positive EVs (n = 7). Horizontal lines indicate medians. Statistics: two-tailed Mann-Whitney test; **P = 0.0061.

We next asked whether circulating bone marrow-derived phagocytes accounted for this restriction. To selectively deplete bone marrow-derived myeloid populations while preserving radioresistant host tissues, we generated bone marrow chimeras in which EVRep expression was confined to the host and donor-derived CD11b-positive cells expressed the diphtheria toxin receptor (Fig. 6B; Supplementary Fig. 6-3A-C). Depletion of CD11b-positive bone marrow-derived cells produced only a modest increase in circulating EVRep signal compared with clodronate treatment (Fig. 6B). Depletion of CD11c-positive or conventional dendritic cell populations similarly produced little or no increase in circulating EVRep signal (Supplementary Fig. 6-3D-G) and diphtheria toxin itself did not alter circulating EVRep or FLG signal in control mice (Supplementary Fig. 6-3H). Together, these results suggested that circulating bone marrow-derived phagocytes account for only a limited component of tissue-to-blood EV restriction.

Focusing on the lung epithelial and Rb1/Pten/Trp53-deficient lung tumor models, we therefore examined whether local phagocyte populations (Misharin et al., 2013) acquire EVRep in vivo. In the Sftpc-CreERT2 mice expressing EVRep in type II alveolar epithelial cells, EVRep uptake across lung phagocyte populations was quantified by integrating NanoLuc activity per cell with the relative abundance of each population.

Tissue-resident alveolar macrophages exhibited the highest EVRep uptake index, followed by dendritic cell populations with substantially lower uptake in interstitial macrophages, monocytes, eosinophils, or neutrophils (Fig. 6C; Supplementary Fig. 6-4). A similar pattern was observed in Rb1/Pten/Trp53-deficient tumor-bearing lungs, with alveolar macrophages again exhibiting the highest EVRep uptake index, with substantial uptake also in tumor-associated dendritic cells (Fig. 6D; Supplementary Fig. 6-5). Thus, the highly EV-associated EVRep reporter transfers from genetically defined epithelial and tumor cells to local phagocytes in vivo.

We next used intravital lung microscopy to examine the spatial relationship between EVRep-expressing AT2 epithelial cells and local phagocytes (Chioccioli et al., 2024; Looney et al., 2011; Neupane et al., 2020). EVRep-positive AT2 cells, observed only in Sftpc-CreERT2-positive mice, were distributed within and between alveoli, in close proximity to PKH26-labeled alveolar macrophages (Fig. 6E; Supplementary Fig. 6-6; Movies S3-S5). This close spatial relationship, together with the preferential accumulation of EVRep signal in alveolar macrophages (Fig. 6C), supports a model in which locally positioned phagocytes can intercept tissue-derived EVs before systemic dissemination. Because the substantial intrinsic autofluorescence of alveolar macrophages (Supplementary Fig. 6-4C) (Duan et al., 2012) precluded direct visualization of EVRep uptake, we directly tested EV uptake by delivering purified EVRep-positive or control EVs intratracheally, followed by isolation of alveolar macrophages and quantification of EVRep signal. Alveolar macrophages from mice receiving EVRep-positive EVs accumulated significantly greater EVRep signal than those receiving control EVs (Fig. 6F), demonstrating direct uptake of EV-derived material in vivo.

Together, these findings identify phagocytes as a local barrier to tissue-to-blood EV dissemination, intercepting tissue- and solid tumor EVs before they reach the circulation. Disruption of this barrier increases the circulating representation of tissue- and solid tumor EVs.

## DISCUSSION

Robust local EV production does not ensure substantial representation in the circulation. In patients with prostate or lung adenocarcinoma, epithelial EV-associated signal was scarce in plasma despite ready detection in local biological compartments. Genetic tracing recapitulated this disconnect across diverse parenchymal tissues, whereas hematopoietic sources contributed strongly to the circulating EV signal. Malignant transformation did not overcome this restriction: EVs from autochthonous solid tumors were readily detected locally but remained scarce in plasma. Phagocyte depletion markedly increased the circulating representation of tissue- and tumor-derived EVs, identifying a modifiable biological barrier between local production and systemic access. Together, these findings establish that the circulating EV pool is a biologically filtered readout of tissue and tumor EV production rather than a proportional sampling of locally produced EVs.

Local phagocyte interception provides a mechanism restricting the systemic dissemination of locally produced EVs. Depletion of bone marrow-derived CD11b-positive cells or dendritic cell populations produced substantially smaller increases in circulating tissue-derived EV signal than broad phagocyte depletion, implicating local phagocyte populations as the principal barrier. Consistent with this interpretation, phagocytes acquired EVRep-associated material from genetically defined epithelial and tumor sources, with tissue-resident alveolar macrophages showing the greatest uptake index in the lung. Intravital imaging revealed close proximity between epithelial cells and local phagocytes, while intratracheal administration of EVRep-positive EVs independently demonstrated EV-derived material acquisition by alveolar macrophages in vivo. These findings extend the phagocyte-dependent restriction of circulating adipocyte- and liver-derived EVs (Tiash et al., 2026) to diverse parenchymal tissues and autochthonous solid tumors. By intercepting EVs near their source, local phagocytes may constrain the spatial range of EV-mediated communication (Razzauti & Laurent, 2021; Ridder et al., 2015; Scott et al., 2021; Tiash et al., 2026) with implications for tissue surveillance and immune education (Dror et al., 2026; Kersten et al., 2023; Pucci et al., 2016). The strength of this barrier may vary with tissue architecture, inflammation, vascular integrity, and phagocyte state, potentially reshaping local and systemic EV dissemination under physiological and pathological conditions.

Studies using genetic EV reporter animal models have reported differing degrees of systemic distribution, ranging from circulating tissue- or tumor-derived signal and uptake by distant tissues to more limited dissemination (Adem et al., 2024; Fordjour et al., 2023; W. Li et al., 2022; Luo et al., 2020; Ridder et al., 2015; Yoshimura et al., 2018).

Interpreting these findings requires distinguishing EV-associated signal from non-vesicular reporter because fluorescent and luminescent reporters can also exist in free form (Hansen et al., 2026; Nørgård et al., 2022). Without a matched non-EV-targeted control, reporter detection alone may therefore overestimate EV-associated dissemination. The EVRep/FLG system addresses this challenge by pairing a highly sensitive EV-targeted reporter with a matched non-EV-targeted control under the same inducible regulatory system enabling controlled comparison of EV-targeted and non-EV-targeted reporter signals. Together, these features support restricted biological availability as an explanation for low circulating tissue- and tumor-derived EV signal, while reducing uncertainty from assay sensitivity and non-vesicular reporter.

The biological restriction of tissue-to-blood EV dissemination has direct implications for liquid biopsy. Robust tumor EV production does not necessarily yield an abundant circulating analyte, and improving analytical sensitivity alone cannot eliminate a biological barrier to systemic access. Local phagocyte interception may therefore constrain blood-based tumor EV detection, particularly in low-burden and early-stage disease. This does not preclude the diagnostic value of circulating tumor EVs, but indicates that their abundance may reflect both tumor biology and host phagocytic activity rather than tumor burden alone. Pharmacological phagocyte depletion increased the circulating representation of solid tumor-derived EVs in our models, suggesting that transient modulation of this barrier could improve their accessibility for blood-based analysis. Whether such an approach improves diagnostic performance will require direct testing, together with evaluation of the safety and biological consequences of altering phagocyte function and EV dissemination.

Several limitations inform the interpretation of these findings. First, the human studies demonstrate low epithelial EV-associated signal under the assay conditions used but do not directly enumerate circulating tumor EVs. More sensitive assays will be needed to determine their abundance in patients. Second, EVRep is quantified primarily through NanoLuc activity and therefore measures EV-associated signal rather than particle number, a limitation shared by other genetically encoded EV reporter systems (Hansen et al., 2026; W. Li et al., 2022; Luo et al., 2020; Men et al., 2019; Neckles et al., 2019; Nørgård et al., 2022; Yoshimura et al., 2016). Its integrated GFP, NanoLuc, and FLAG modalities may facilitate complementary particle-level analyses as sufficiently sensitive technologies become available. Third, although genetic tracing demonstrates transfer of the highly EV-associated EVRep reporter from epithelial and tumor cells to local phagocytes, it does not establish that this transfer occurs exclusively through EVs (Boada-Romero et al., 2020; Fan et al., 2026). Intratracheal administration of EVRep-positive EVs independently demonstrates that alveolar macrophages can acquire EV-derived material in vivo (Fig. 6F).

Together, our findings establish that the circulating EV pool is shaped by local phagocytic interception rather than simply reflecting tissue and solid tumor EV production. This pharmacologically modifiable barrier separates local EV production from systemic dissemination, offering a potential route to increase the accessibility of solid tumor EVs for blood-based liquid biopsy.

## Acknowledgments

We thank Drs. Gina DeNicola and Lukas E. Dow for generously providing cell lines and mouse strains. We thank Evangelia Loizou, Dennis Fei, Yasir Ibrahim, Mario Ruiz Perez and Jordan Kryza for generously sharing their expertise. We thank Tomas Baumgartner and the WCM Flow Cytometry Core Facility; Vinh Q. Nguyen and Tamara Roach and the UCSF Parnassus Flow Cytometry CoLab, supported by RRID:*SCR_018206*, NIH P30 DK135103 and by S10 1S10OD026940-01; and Lee Cohen-Gould and Juan Jimenez and the Electron Microscopy Core Facility at WCM for their expertise and technical support. We thank the Villeda and Jones laboratories for their support.

This work was supported by a Canadian Institutes of Health Research (CIHR) Fellowship (MFE-146753) to V.L. A.B. is supported by a post-doctoral fellowship from Blood Cancer United. M.D.G. is supported by Cancer Research UK (CGCATF-2021/100022), the National Cancer Institute (CA301505, CA258697, CA279561) and NIDDK (DK132427). A.N.M is supported by R01DK130391, R01DK132129, RC2DK136052 and P30 DK026743. M.L. is supported by NIH R35HL161241. L.C.C is supported by the National Institutes of Health (R35 CA197588). R.B. is supported by National Institutes of Health grants DP2-CA290244 and K08CA226348, American Cancer Society grant RSG-22-021-01-CDP, US Department of Defense grants PC220482 and PC141542, Prostate Cancer Foundation grant 16YOUN01, the Benioff Initiative for Prostate Cancer Research, and the Bakar Aging Research Institute. Some schematics were created with Biorender (https://Biorender.com).

## AUTHOR CONTRIBUTIONS

**Conceptualization:** V.L., L.C.C., R.B.; **Methodology:** V.L., B.H.W., K.S., J.S., S.R.,

T.L., E.K., J.M., F.A.K.; **Investigation:** V.L., B.H.W., K.S., J.S., S.R., T.L., S.H., L.Q.,

J.T., A.B., S.P., A.J.R., D.W., E.D., K.H., A.B., A.N.M.; **Formal Analysis:** V.L.,

S.H.; **Software:** S.H.; **Visualization:** V.L., S.H.; **Resources:** V.L., V.C., F.A.K., M.L.C., M.C.; **Writing – Original Draft:** V.L., R.B.; **Writing – Review & Editing:** V.L.,

R.B.; **Supervision:** M.D.G., V.C., A.P.W., M.L.C., M.C., M.L., L.C.C., R.B.,

V.L.; **Project Administration:** V.L., R.B.; **Funding Acquisition:** L.C.C., R.B., M.L., M.L.C., A.P.W., V.C., V.L. R.B. and V.L. jointly supervised this work and are co-corresponding authors.

## DECLARATION OF GENERATIVE AI AND AI-ASSISTED TECHNOLOGIES IN THE WRITING PROCESS

The authors used Claude (Anthropic) and ChatGPT (OpenAI) to assist with literature searches and the readability of author-written text. All AI-assisted edits were independently reviewed and verified by the authors, who take full responsibility for the content of the manuscript.

## STAR★METHODS

### KEY RESOURCES TABLE

#### Antibodies

| **Reagent** | **Clone** | **Source** | **Identifier** | **Application** |
|---|---|---|---|---|
| EpCAM-PE | 9C4 | BioLegend | 324206 | Human EV nanoscale flow |
| PE mouse IgG2b kappa isotype | - | BioLegend | 400312 | 9C4 control |
| EpCAM-PE | QA20A75 | BioLegend | 377508 | Human EV nanoscale flow |
| CD81 (TAPA-1)-PE | 5A6 | BioLegend | 349506 | Human EV nanoscale flow |
| CD45-PE | HI30 | BioLegend | 304058 | Human EV nanoscale flow |
| CD41-PE | HIP8 | BioLegend | 303706 | Human EV nanoscale flow |
| PE mouse IgG1 kappa isotype | MOPC-21 | BioLegend | 400114 | IgG1 control |
| CD45-BV785 | 30-F11 | BioLegend | 103149 | Lung myeloid flow |
| Siglec-F-BV421 | E50-2440 | BD Horizon | 562681 | Lung myeloid flow |
| CD11c-APC | N418 | BioLegend | 117310 | Lung myeloid flow |
| F4/80-PE | BM8 | BioLegend | 123110 | Lung myeloid flow |
| CD11b-PerCP | M1/70 | BioLegend | 101230 | Lung myeloid flow |
| Ly6G-BV605 | 1A8 | BioLegend | 127639 | Lung myeloid flow |
| MHC II-BV650 | M5/114.15.2 | BioLegend | 107641 | Lung myeloid flow |
| MHC II-BV421 | M5/114.15.2 | BioLegend | 107631 | Splenic DC flow |
| CD11c-BV711 | N418 | BioLegend | 117349 | Splenic DC flow |
| CD45-AF488 | 30-F11 | BioLegend | 103121 | Splenic DC flow |
| B220-PE | RA3-6B2 | BioLegend | 103207 | Splenic DC exclusion |
| CD3epsilon-PE | 145-2C11 | BioLegend | 100307 | Splenic DC exclusion |
| Gr-1-PE | RB6-8C5 | BioLegend | 108408 | Splenic DC exclusion |
| DAPI | - | BioLegend | 422801 | Viability |
| Anti-NanoLuc | - | R&D Systems | MAB100261 | Immunoblot; 1:750 |
| Anti-GFP | - | Invitrogen | A11122 | Immunoblot; 1:1000 |
| Anti-FLAG-HRP | - | Sigma-Aldrich | A8592 | Immunoblot; 1:10000 |
| Anti-actin | - | Abcam | ab6276-50ul | Immunoblot; 1:10000 |
| Anti-GRP94 | - | Cell Signaling Technology | 2104 | Immunoblot; 1:1000 |
| Anti-GM130 | - | BD Biosciences | 610823 | Immunoblot; 1:1000 |
| Anti-Lamin A/C | - | Cell Signaling Technology | 4777S | Immunoblot; 1:1000 |
| Anti-PTGFRN | - | GeneTex | GTX108209 | Immunoblot; 1:1000 |
| CD63 (E1W3T) rabbit mAb | E1W3T | Cell Signaling Technology | 52090 | Immunoblot; 1:1000 |
| Anti-FLAG antibody | - | Cell Signaling Technology | 14793S | Immunoprecipitation |
| Anti-EpCAM | E6V8Y | Cell Signaling Technology | 93790S | Immunoblot; 1:1000 |
| Anti-CD81 | B-11 | Santa Cruz Biotechnology | sc-166029 | Immunoblot; 1:1000 |
| Anti-GFP rabbit mAb | - | Abcam | ab183734 | IHC; 1:100 |
| Anti-F4/80 | - | Thermo Fisher/eBioscience | 14-4801-82 | IHC; 1:200 |
| TruStain FcX PLUS (anti-mouse CD16/32) | S17011E | BioLegend | 156604 | Fc block, cellular flow; 1:100 |
| Anti-rabbit IgG-HRP (from donkey) | - | Cytiva (Amersham ECL) | Cat#NA934V | Immunoblot secondary; 1:10,000 |
| Anti-mouse IgG-HRP (from sheep) | - | Cytiva (Amersham ECL) | Cat#NA931V | Immunoblot secondary; 1:10,000 |
| CD45.1-APC | A20 | BioLegend | Cat#110714 | Chimerism flow |
| CD45.2-PE | 104 | BioLegend | Cat#109807 | Chimerism flow |

#### Bacterial and virus strains

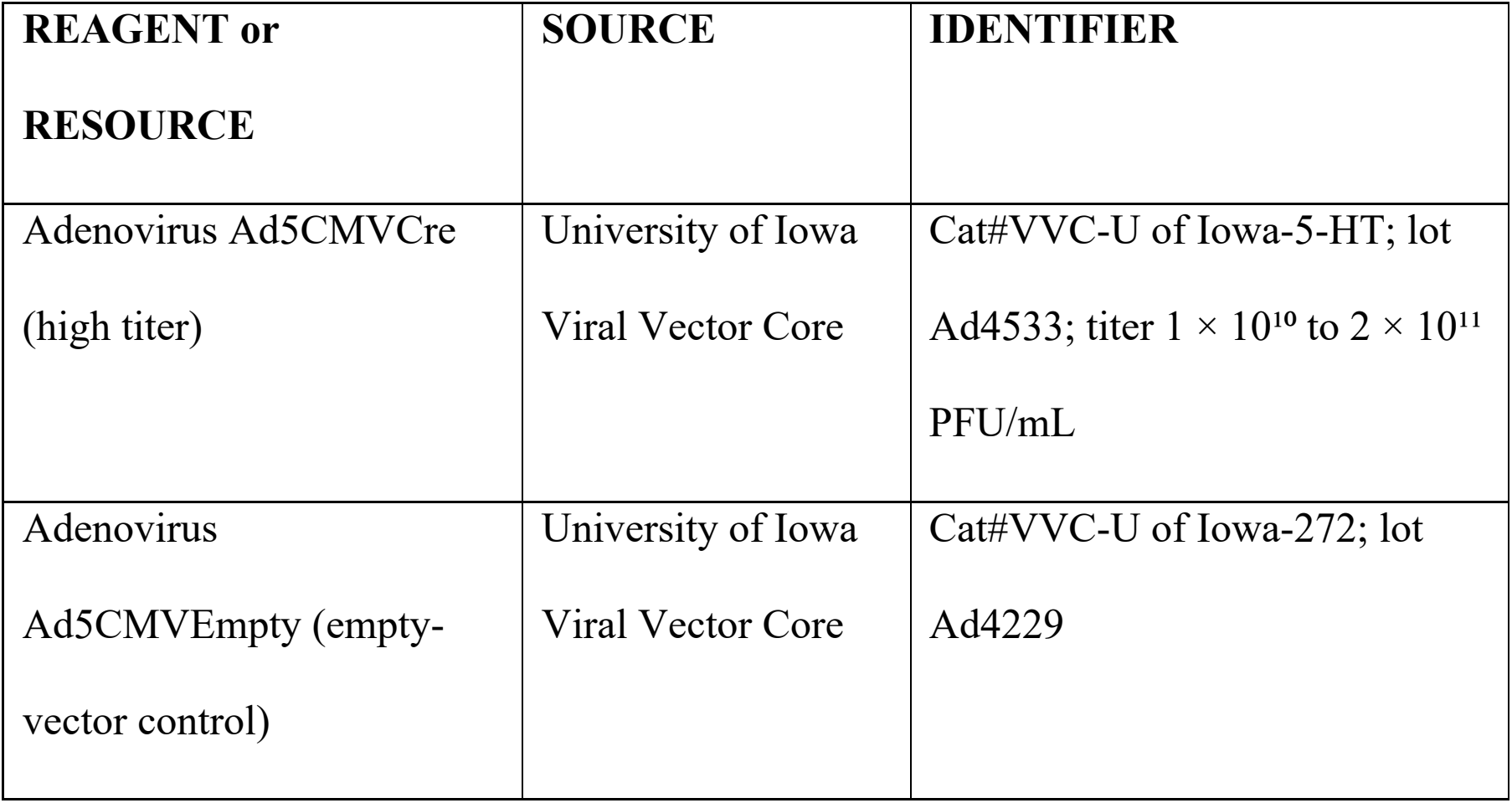

#### Chemicals, peptides, and recombinant proteins / Critical commercial assays

| **Reagent** | **Source** | **Identifier** |
|---|---|---|
| Nano-Glo Luciferase Assay | Promega | N1120 |
| Pierce BCA Protein Assay Kit | Thermo Fisher Scientific | 23225 |
| PBS, 1× | Corning | 21-040-CV |
| HBSS without Ca2+/Mg2+ | Gibco | 14175-095 |
| ACK Lysing Buffer | Quality Biological | 118-156-101 |
| Doxycycline, 100 mg/mL | Sigma-Aldrich | D3072-1ML |
| EGTA | BioWorld | 40520008-1 |
| Triton X-100 | Sigma-Aldrich | X100-500ML |
| Clodronate liposomes + matched empty liposomes | Encapsula NanoSciences | CLD-8901 |
| Diphtheria toxin | Sigma-Aldrich | D0564 |
| K2EDTA blood collection tubes | BD | 366643 |
| Serum collection tubes | BD | 367820 |
| FBS | Omega Scientific | FB-04; lot 808127 |
| DMEM | Cytiva/Hyclone | SH30022.01 |
| Advanced DMEM/F-12 | Gibco | 12634028 |
| RPMI 1640 | Gibco | 11875-093 |
| Glutamine | Gibco | 25030081 |
| Opti-MEM I | Gibco | 31985-062 |
| Puromycin | InvivoGen | ant-pr |
| Lenti-X Concentrator | Takara/Clontech | 631231 |
| Lipofectamine 3000 | Invitrogen/Thermo Fisher | L3000015 |
| KnockOut DMEM | Life Technologies | 10829018 |
| Dynabeads Protein G | Thermo Fisher Scientific | 10003D |
| 100nm Polystyrene Beads | Malvern | NTA4088 |
| ApogeeMix | Apogee | 1527 |
| SPHERO Rainbow Calibration Particles | Spherotech | RCP-30-5A |
| Ponceau S solution | Sigma-Aldrich | P7170 |
| Nitrocellulose membrane, 0.45 μm | Bio-Rad | 1620115 |
| SuperSignal West Dura substrate | Thermo Fisher Scientific | 34076 |
| DTT | Promega | V3155 |
| cOmplete Mini protease inhibitor cocktail | Roche | 4693124001 |
| Stainless-steel beads, 5 mm | Qiagen | 69989 |
| Collagenase D | Roche | 11088858001 |
| DNase I from bovine pancreas | Roche | 11284932001 |
| EDTA, 0.5 M pH 8.0 | Invitrogen | AM9261 |
| Cell strainer, 100 μm | Falcon | 352360 |
| Cell strainer, 70 μm | Falcon | 352350 |
| Syringe filter, 0.8 μm | Millex | SLAAR33SS |
| Doxycycline diet, 625 mg/kg | Envigo-Teklad | TD.01306 |
| Tamoxifen diet, 500 mg/kg | Envigo-Teklad | TD.130857 |
| MycoAlert Mycoplasma Detection Kit | Lonza | LT07-318 |
| Needles, 26G × 1/2 in | BD PrecisionGlide | 305111 |
| Formalin, 10% neutral buffered | VWR | 16004-128 |
| Ultracentrifuge tubes, polypropylene | Beckman Coulter | 328874 |
| Ultracentrifuge tubes, polypropylene (SW 32 Ti, 38 mL) | Beckman Coulter | 326823 |
| White 96-well assay plates | Corning | 3912 |
| Glutaraldehyde, EM grade | Electron Microscopy Sciences | 16120 |
| Methyl cellulose | Sigma-Aldrich | M6385 |
| Brilliant Stain Buffer | BD Biosciences | 563794 |
| UltraComp eBeads Plus compensation beads | Invitrogen | 01-3333-42 |
| iST96 sample preparation kit | PreOmics | P.O.00027 |
| PKH26 Red Fluorescent Cell Linker Kit for Phagocytic Cell Labelling | Sigma-Aldrich | PKH26PLC-1KT |

#### Experimental models: Cell lines

| REAGENT or RESOURCE | SOURCE | IDENTIFIER |
|---|---|---|
| Human: 293CT (Lenti-X 293T) | Clontech / Takara Bio | Cat#632180; RRID:CVCL_0063 |
| Human: MDA-MB-231 | Laboratory stock; Luga et al., 2012 | RRID:CVCL_0062 |
| Human: LNCaP clone FGC | ATCC | Cat#CRL-1740; RRID:CVCL_1379 |
| Human: NCI-H2009 | Gift from G. DeNicola | Cat#CRL-5911; RRID:CVCL_1514 |
| Human: A549 | Gift from G. DeNicola | Cat#CCL-185; RRID:CVCL_0023 |
| Mouse: Mel_F1 (Braf-V600E; Pten-null; Tyr-CreERT2; TRE-FLG) | This study | N/A |
| Mouse: Mel_F2 (Braf-V600E; Pten-null; Tyr-CreERT2; TRE-FLG) | This study | N/A |
| Mouse: Mel_F3 (Braf-V600E; Pten-null; Tyr-CreERT2; TRE-FLG) | This study | N/A |
| Mouse: Mel_E1 (Braf-V600E; Pten-null; Tyr-CreERT2; TRE-EVRep) | This study | N/A |
| Mouse: Mel_E2 (Braf-V600E; Pten-null; Tyr-CreERT2; TRE-EVRep) | This study | N/A |
| Mouse: Mel_E3 (Braf-V600E; Pten-null; Tyr-CreERT2; TRE-EVRep) | This study | N/A |

#### Experimental models: Organisms/strains

| **Resource** | **Source** | **Identifier / reference** | **RRID** |
|---|---|---|---|
| TRE-EVRep; Rosa26-M2rtTA | This study | Generated by Col1a1 targeting in KH2 ES cells | — |
| TRE-FLG; Rosa26-M2rtTA | This study | Generated by Col1a1 targeting in KH2 ES cells | — |
| KH2 ES cells (Rosa26-M2rtTA; Col1a1-FRT) | (Beard et al., 2006) | KH2 | — |
| CAGs-LSL-rtTA3 | Gift from Lukas E. Dow / (Dow et al., 2014) | JAX reference 029617 | RRID:IMSR_JAX:029617 |
| Sftpc-CreERT2 | The Jackson Laboratory | 028054 | RRID:IMSR_JAX:028054 |
| Alb-Cre | The Jackson Laboratory | 003574 | RRID:IMSR_JAX:003574 |
| Pdx1-Cre | The Jackson Laboratory | 014647 | RRID:IMSR_JAX:014647 |
| Acta1-Cre79 | The Jackson Laboratory | 006149 | RRID:IMSR_JAX:006149 |
| LysM/Lyz2-Cre | The Jackson Laboratory | 004781 | RRID:IMSR_JAX:004781 |
| Pf4-iCre | The Jackson Laboratory | 008535 | RRID:IMSR_JAX:008535 |
| Tyr-CreERT2 | F. Karreth (this study) | (Dankort et al., 2009; Karreth et al., 2011) | — |
| Braf<sup>LSL-V600E</sup> | F. Karreth (this study) | (Karreth et al., 2011) | — |
| Pten<sup>flox</sup> | F. Karreth (this study) | (Dankort et al., 2009; Karreth et al., 2011) | — |
| Rb1<sup>flox</sup> | The Jackson Laboratory | 026563 | RRID:IMSR_JAX:026563 |
| Trp53<sup>flox</sup> | Gift from G. DeNicola | JAX reference 008462 | RRID:IMSR_JAX:008462 |
| Kras<sup>LSL-G12D</sup> | Gift from G. DeNicola | JAX reference 008179 | RRID:IMSR_JAX:008179 |
| Stk11<sup>flox</sup> | The Jackson Laboratory | 014143 | RRID:IMSR_JAX:014143 |
| CD11b-DTR | The Jackson Laboratory | 006000 | RRID:IMSR_JAX:006000 |
| CD11c-DTR | The Jackson Laboratory | 004509 | RRID:IMSR_JAX:004509 |
| zDC-DTR | The Jackson Laboratory | 019506 | RRID:IMSR_JAX:019506 |
| B6.SJL-Ptprc<sup>a</sup> Pepc<sup>b</sup>/BoyJ (CD45.1) | The Jackson Laboratory | 002014 | RRID:IMSR_JAX:002014 |
| C57BL/6J | The Jackson Laboratory | 000664 | RRID:IMSR_JAX:000664 |

#### Oligonucleotides

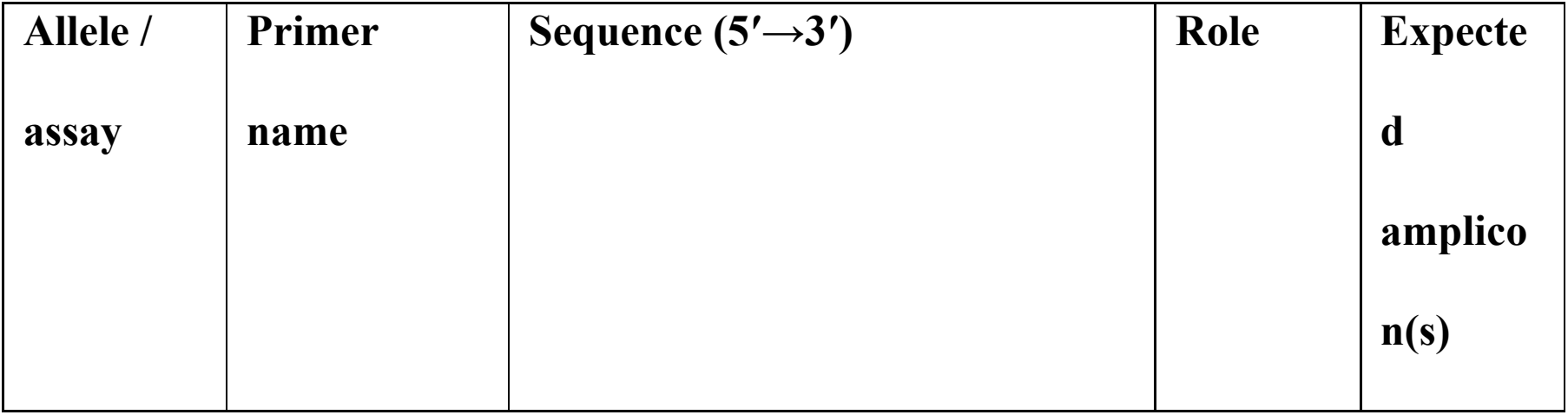
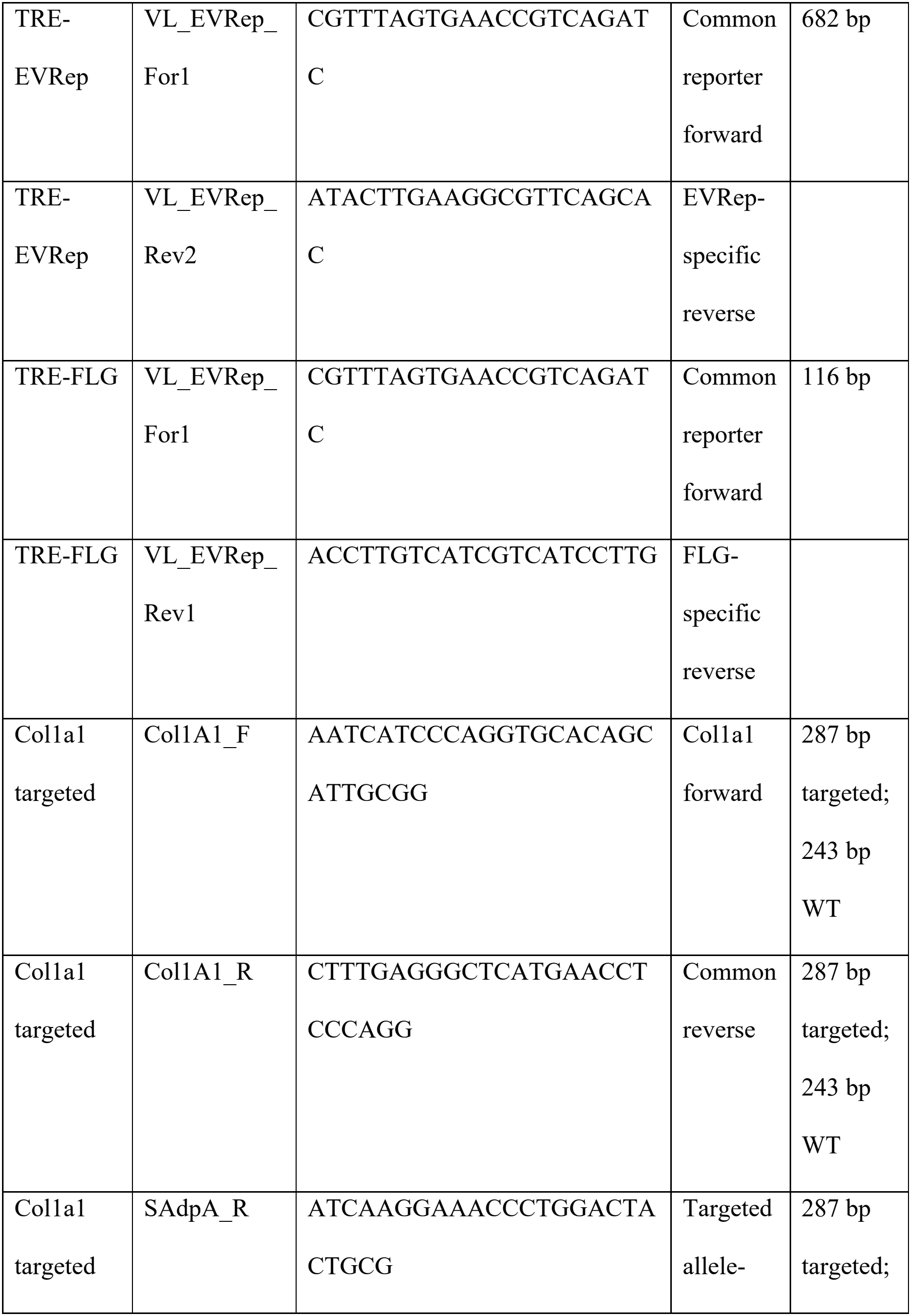
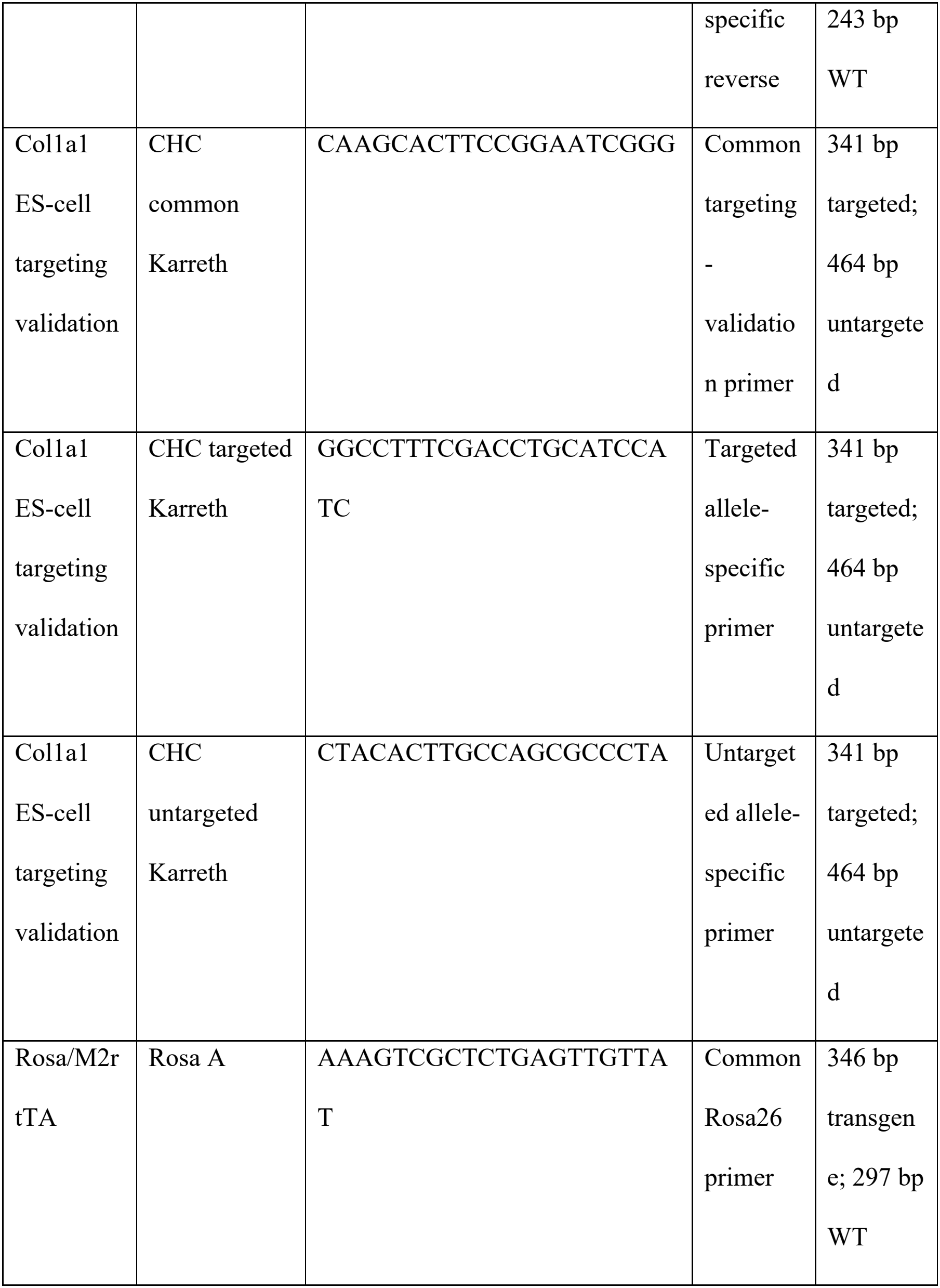
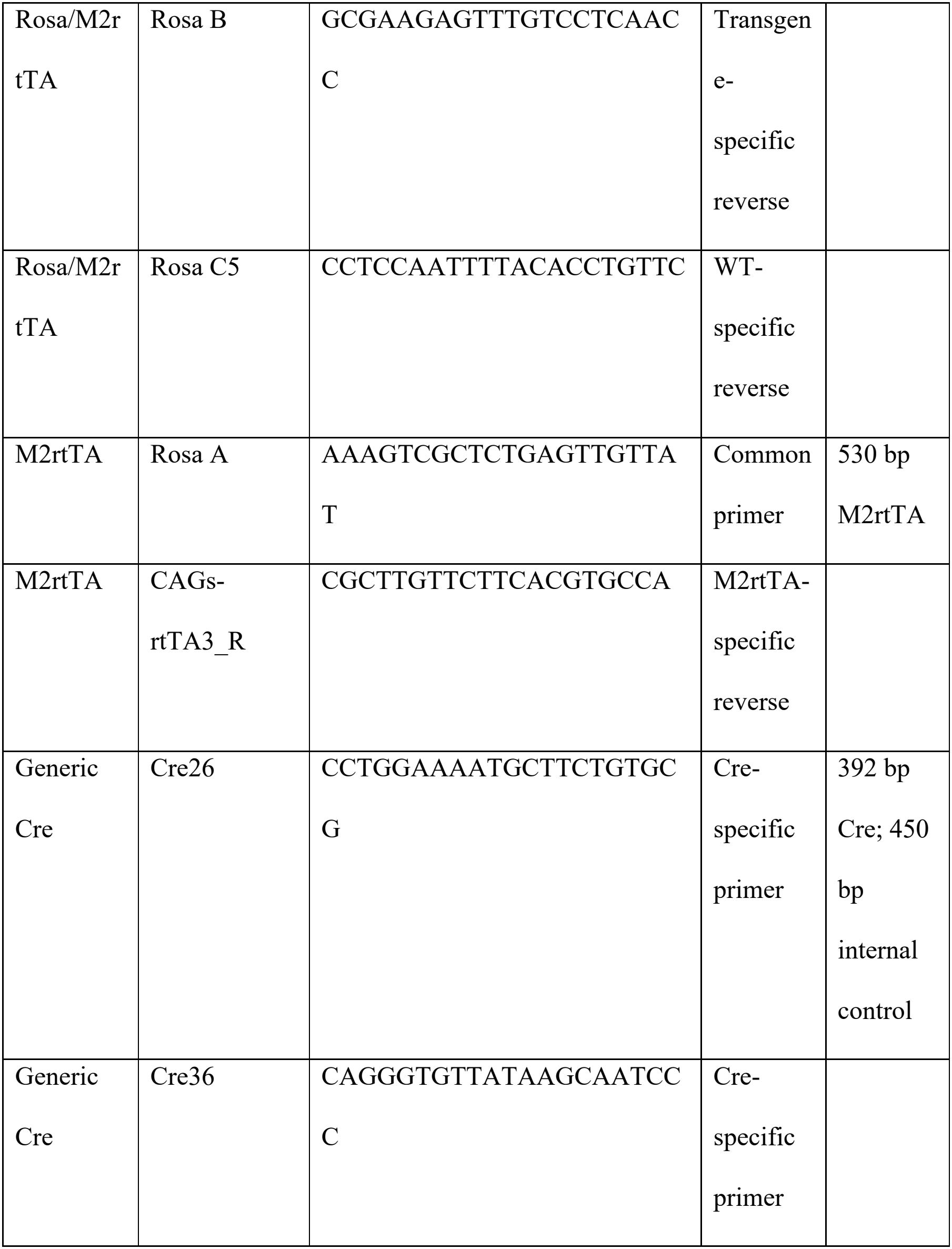
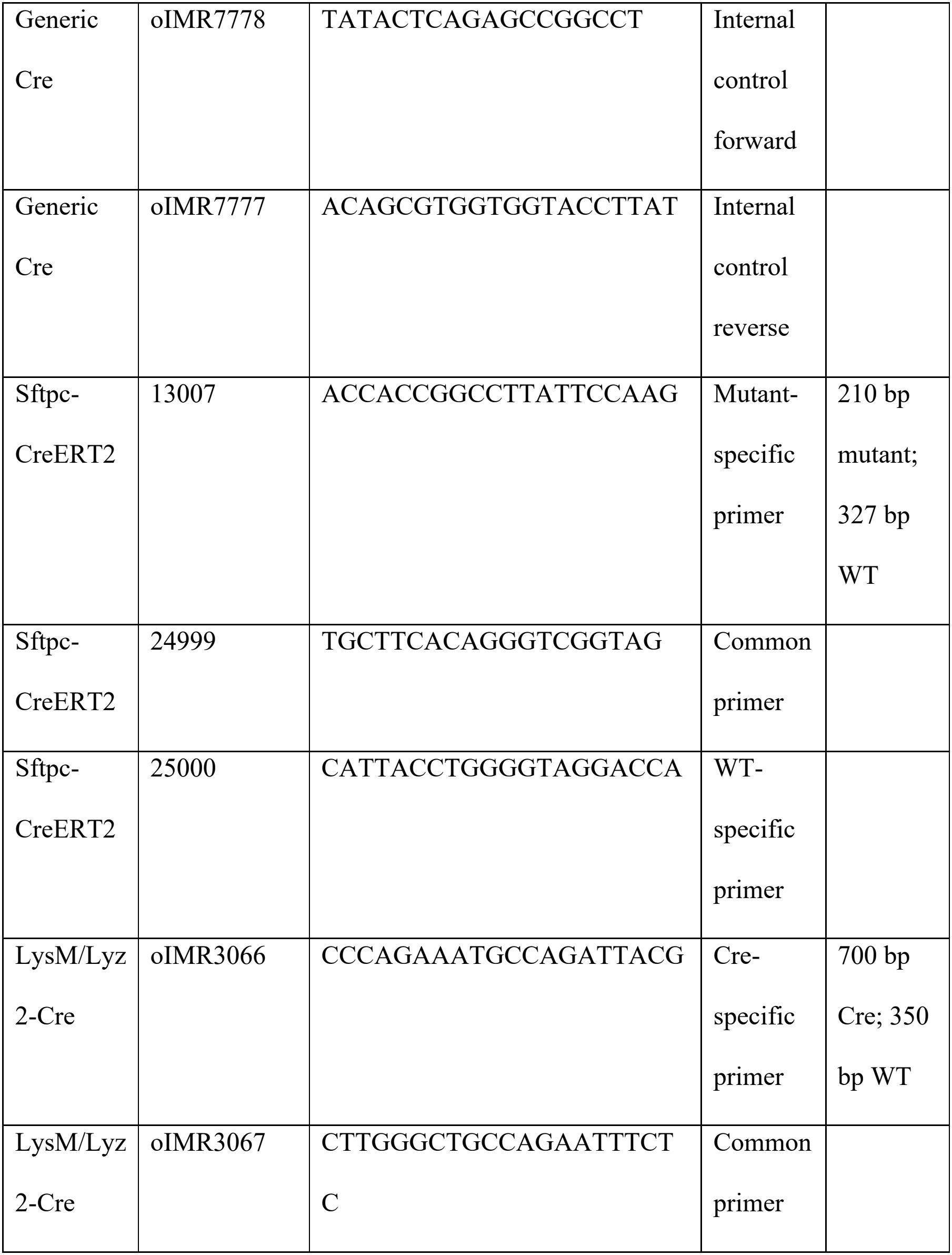
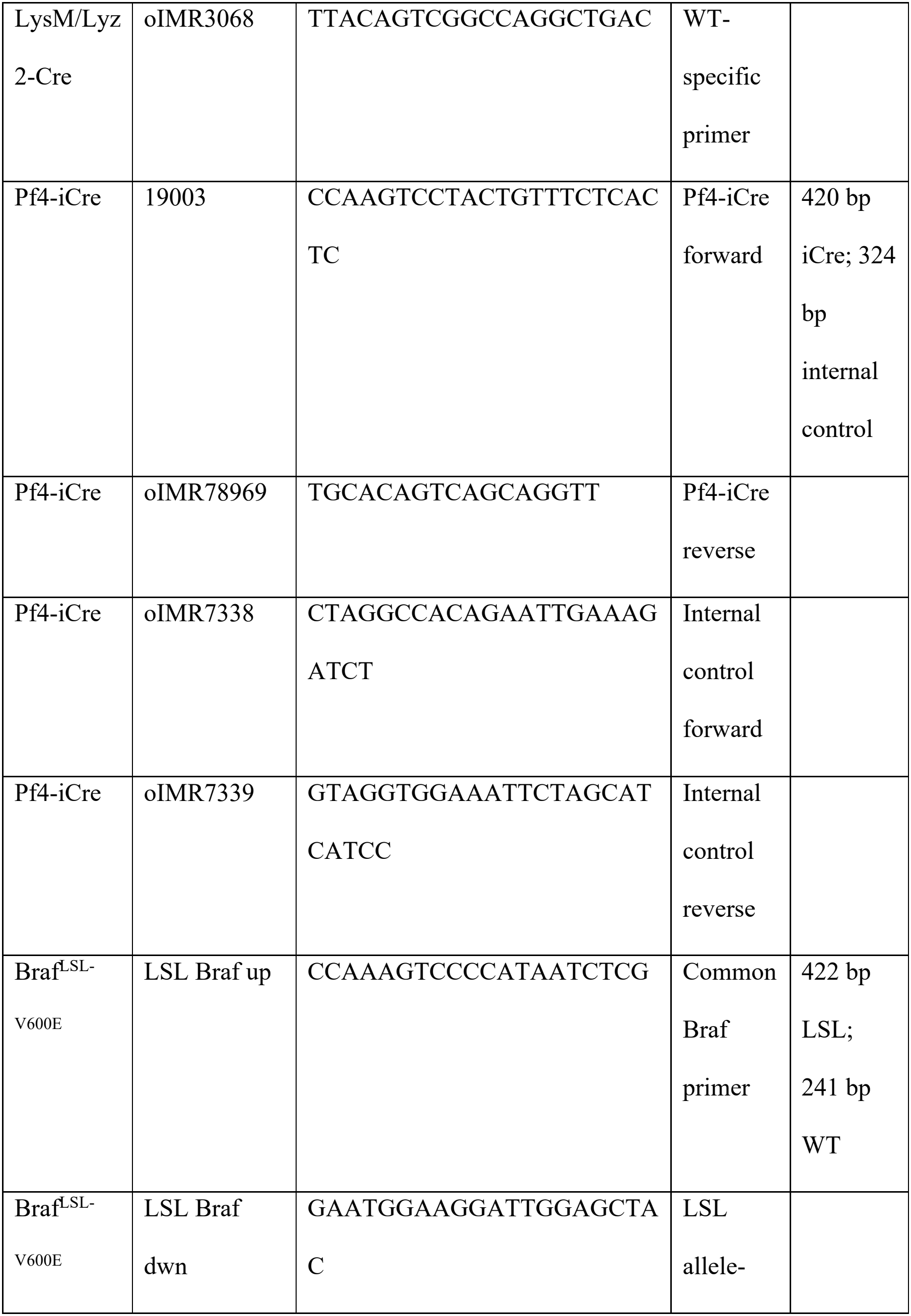
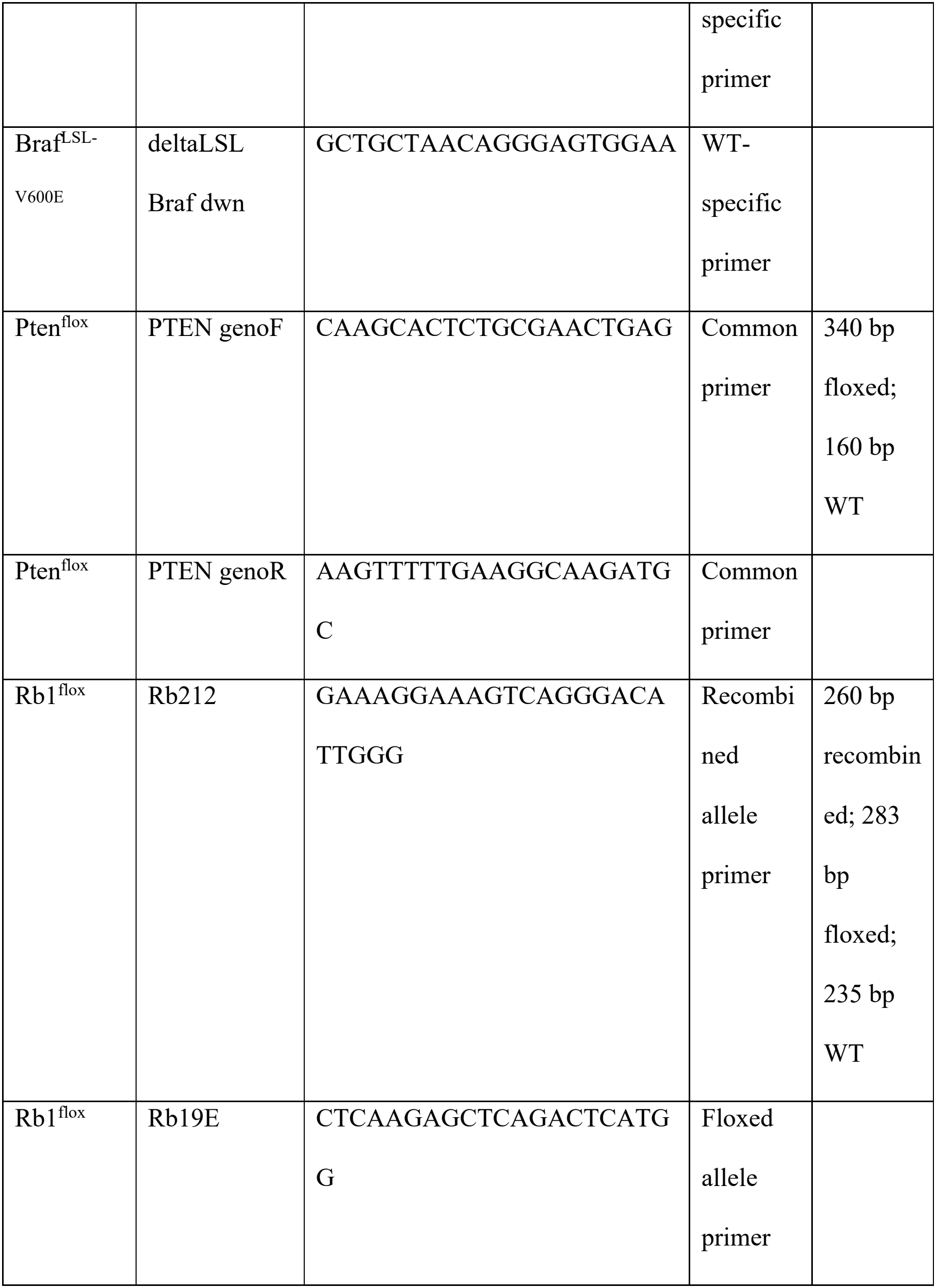
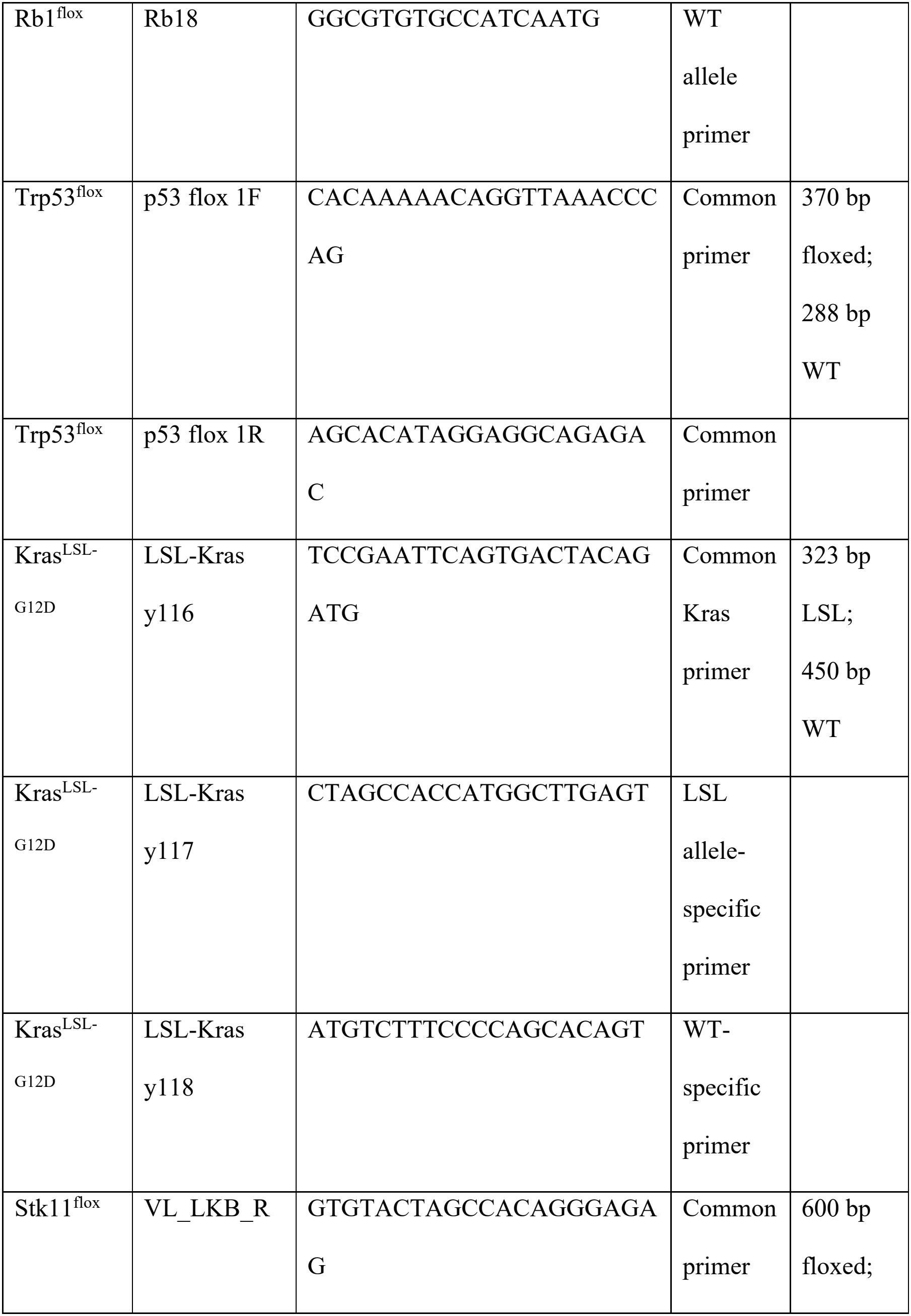
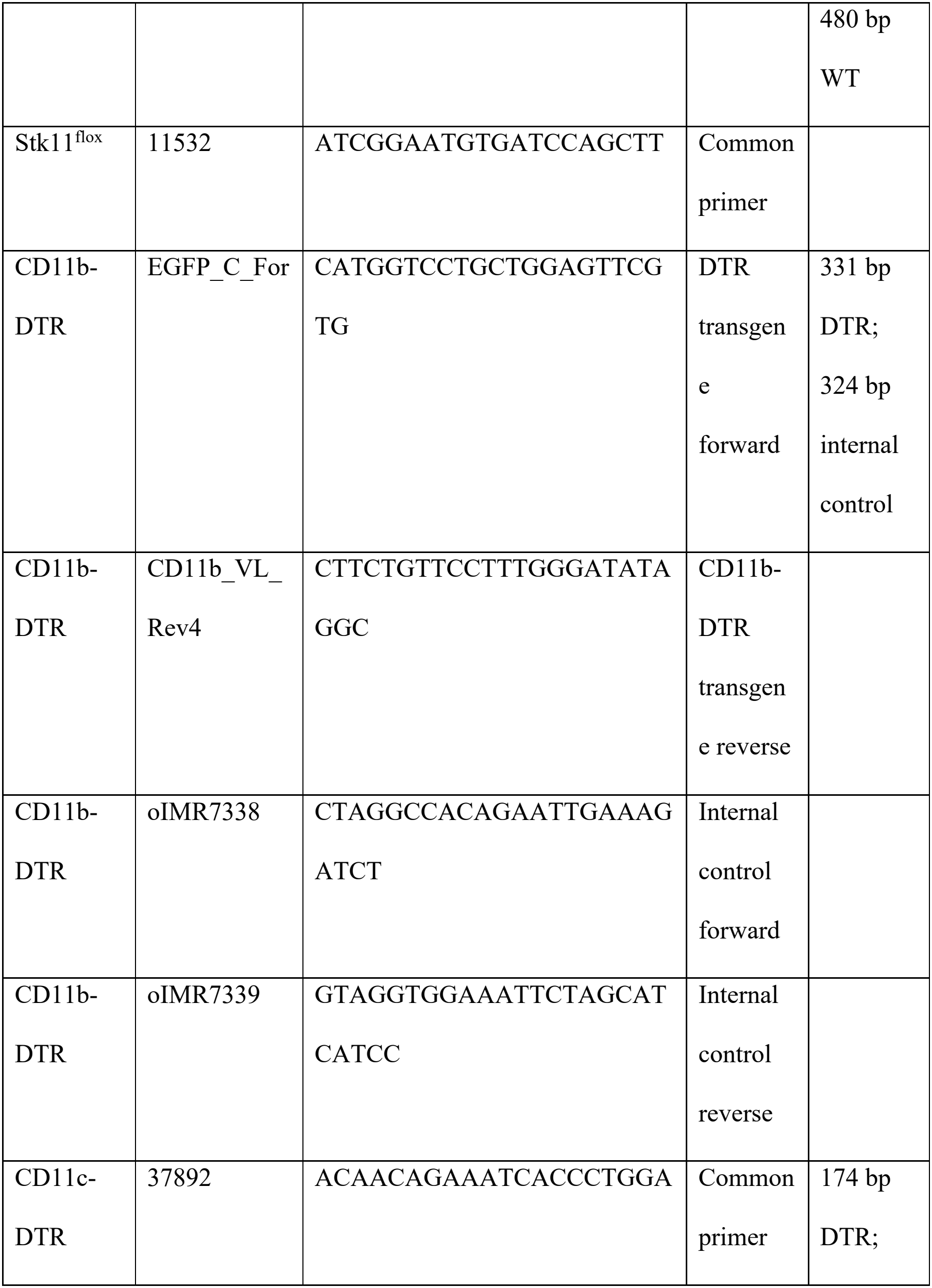
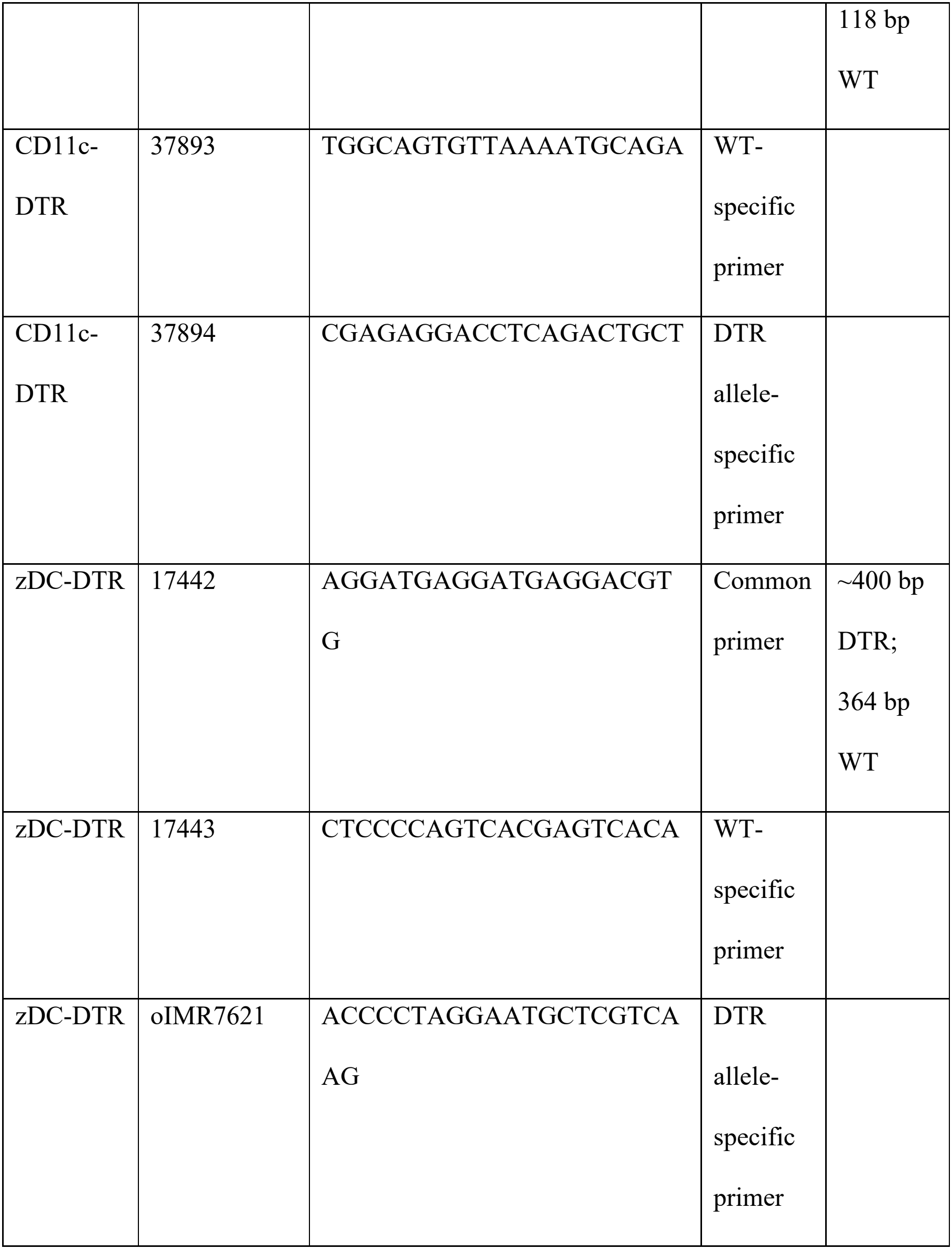

#### Recombinant DNA

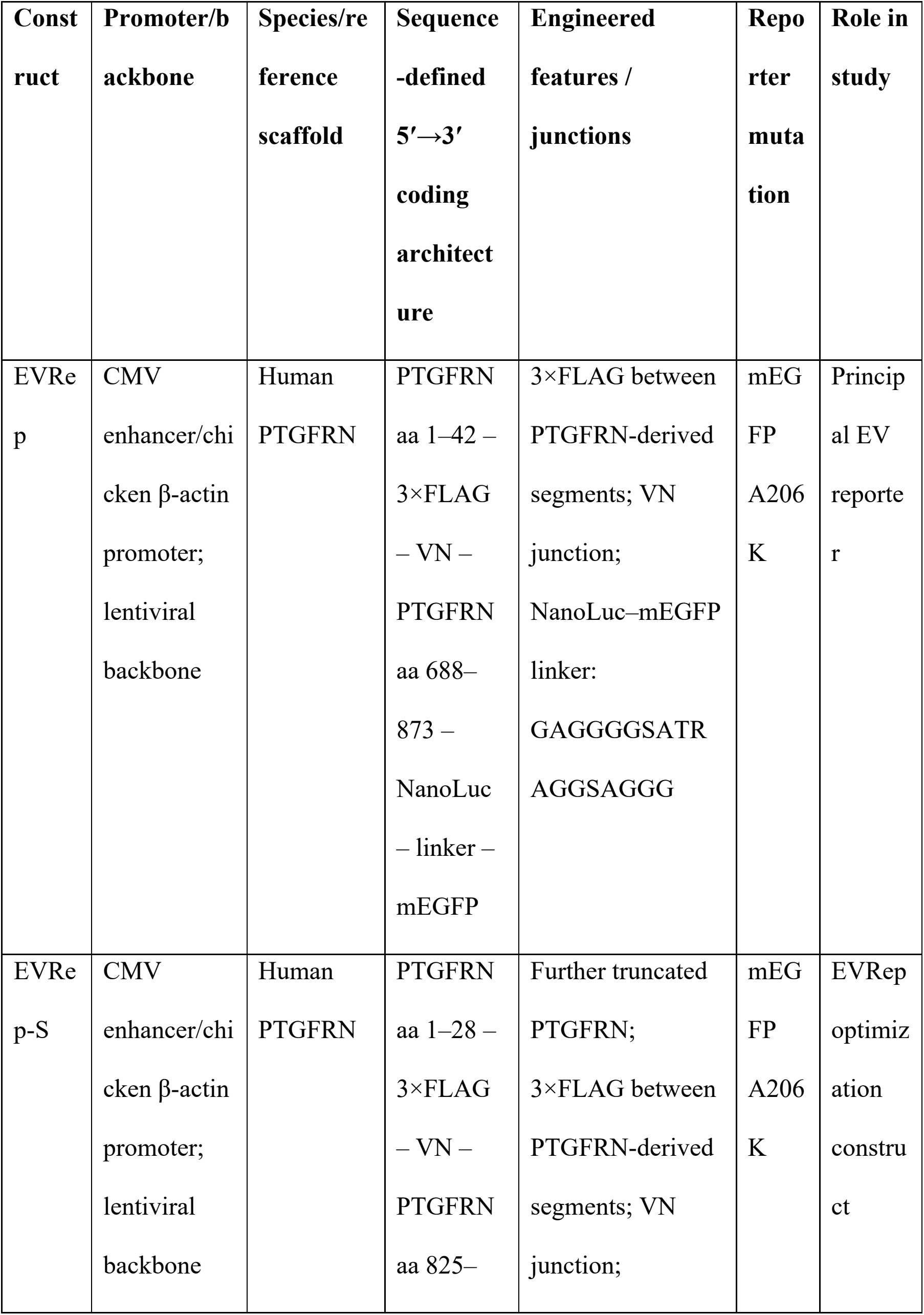
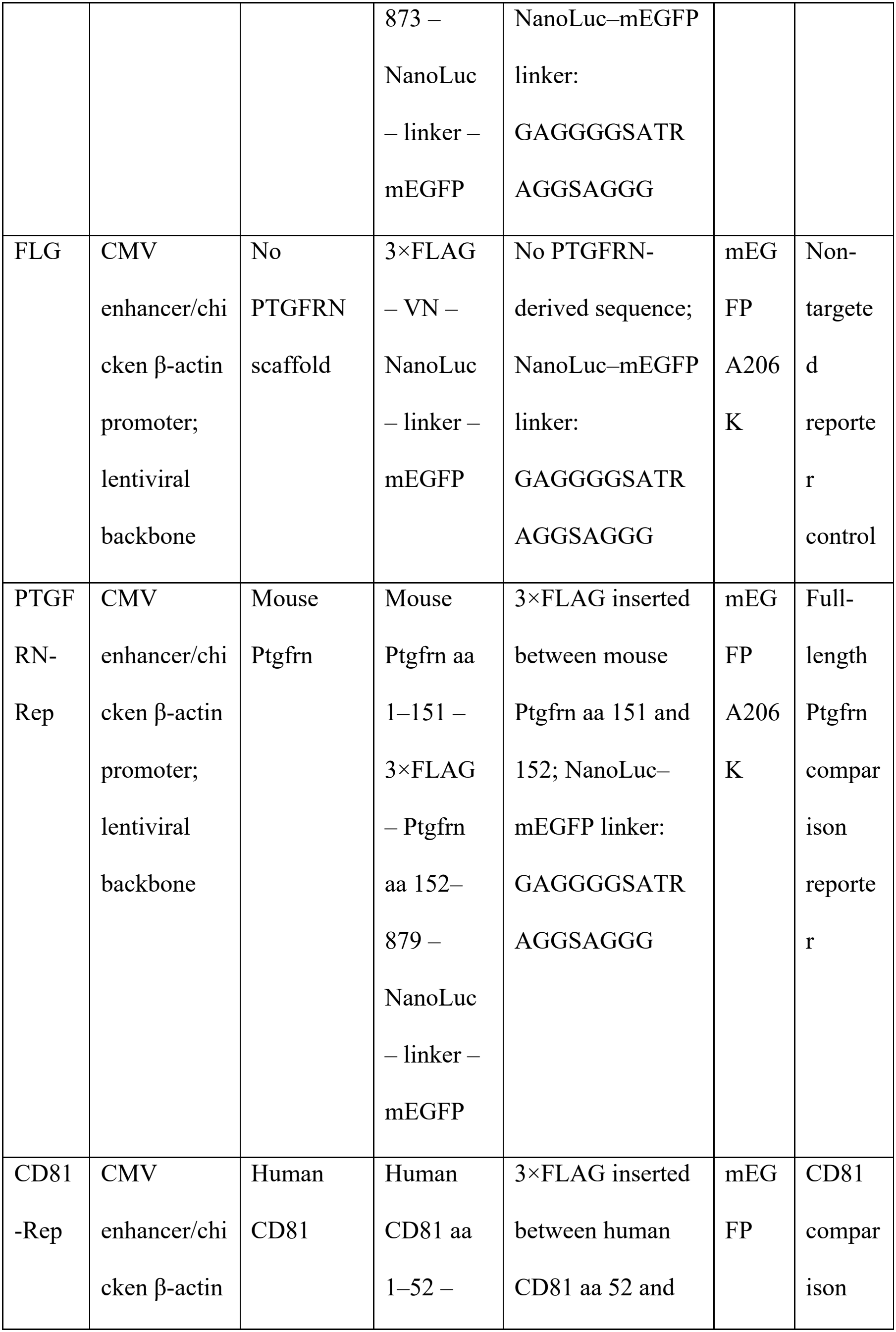
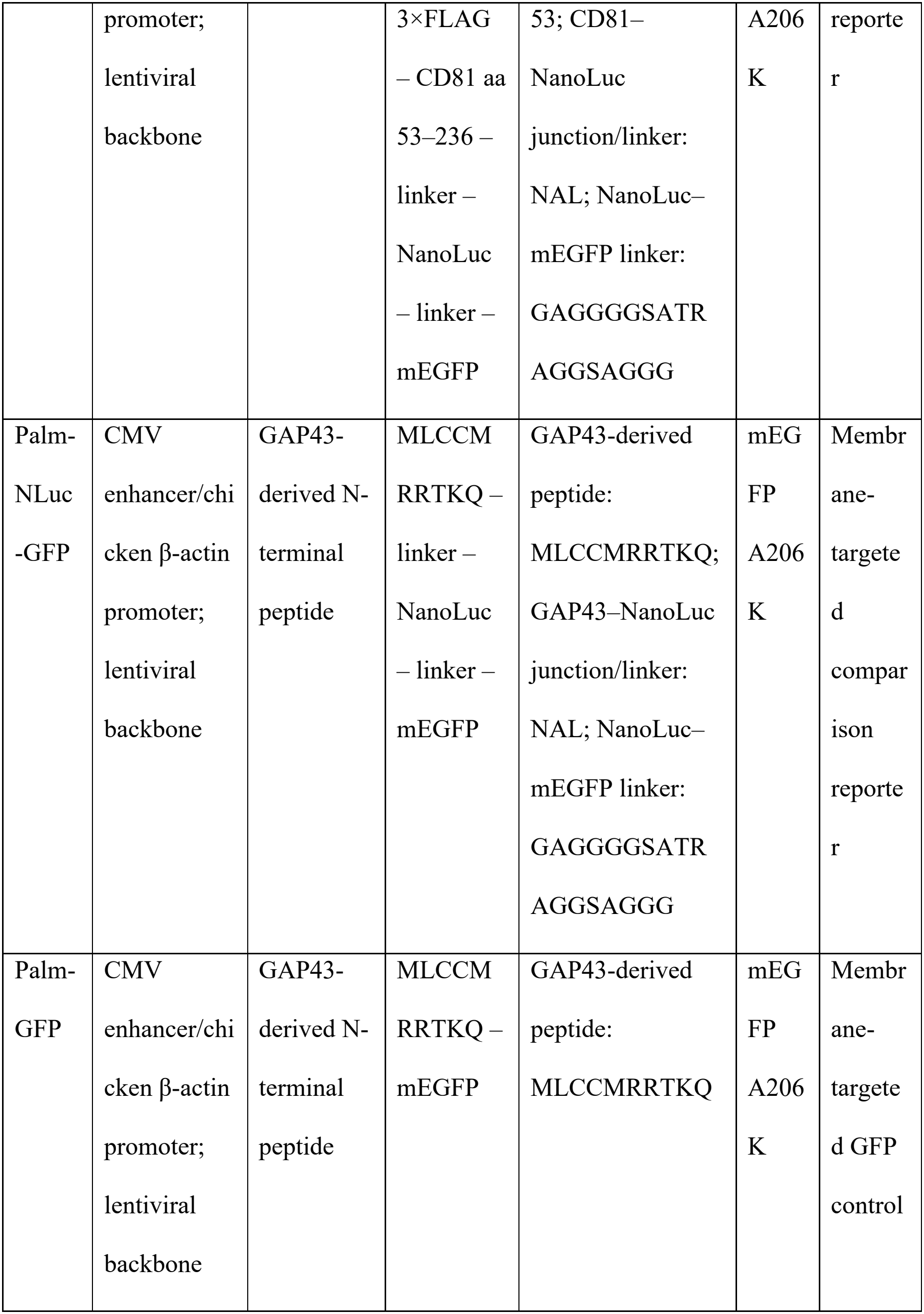
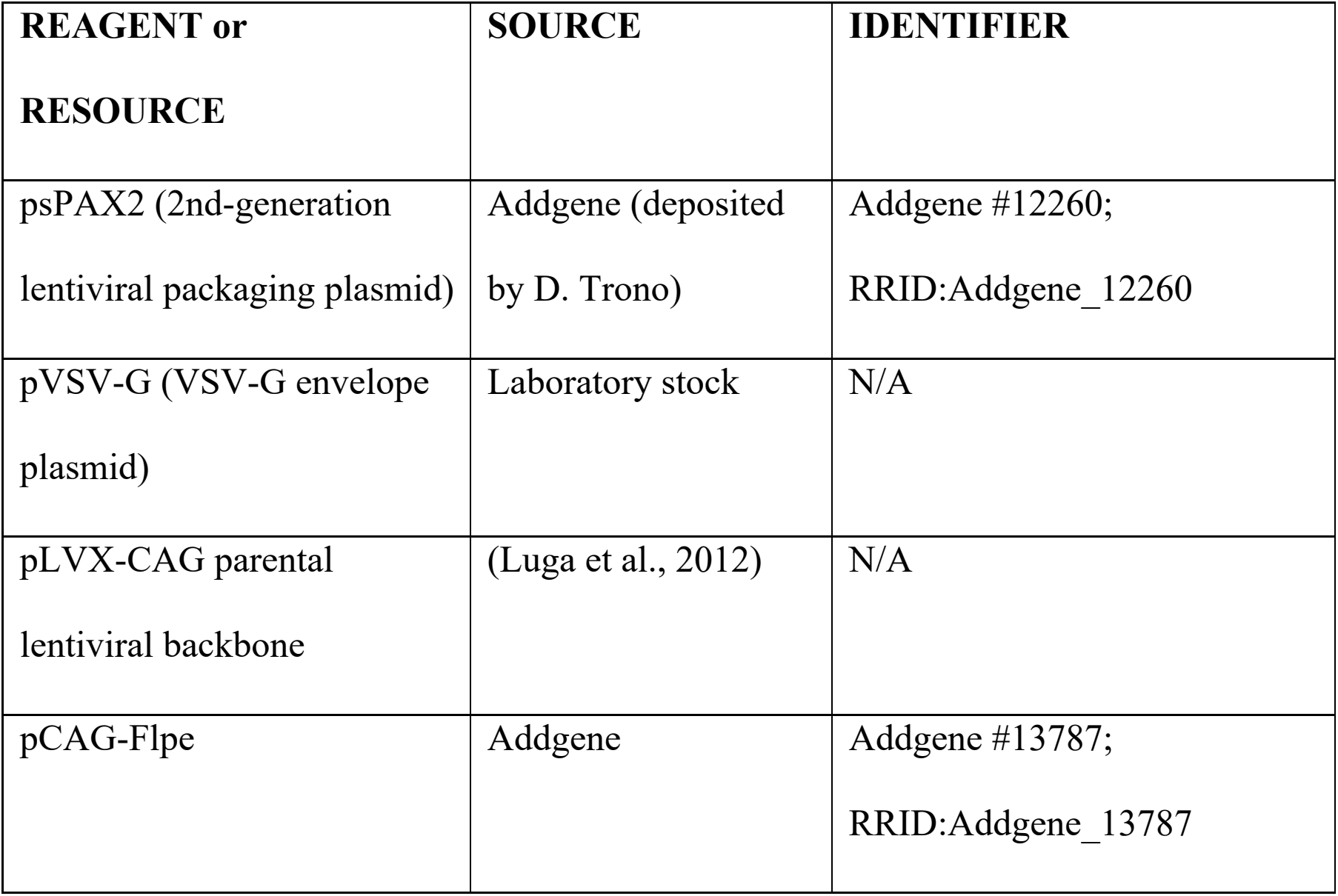

#### Software and algorithms / Other

| **Resource** | **Source** | **Use / version** |
|---|---|---|
| Cytek Aurora with Enhanced Small Particle Detector | Cytek Biosciences | Nanoscale flow cytometry |
| BD FACSAria II | BD Biosciences | Cell sorting |
| NanoSight NS300 | Malvern Panalytical | NTA; software v3.4 |
| JEOL JEM-1400 | JEOL | Transmission electron microscopy |
| Leica Bond RX | Leica Biosystems | Automated IHC |
| Leica Aperio AT2 | Leica Biosystems | Slide scanning, 40× |
| ZEISS LSM 980 with Airyscan 2 | ZEISS | Live-cell confocal imaging; Figure 2B and Movies S1–S2 |
| Fiji (ImageJ) | Fiji contributors | v1.54p; image processing and movie generation; RRID:SCR_002285 |
| Nikon A1R multiphoton microscope | Nikon | Intravital two-photon lung microscopy |
| ECHO Revolve R4 | Discover Echo (ECHO) | Epifluorescence microscopy of live cells; Supplementary Fig. 2-1B |
| IVIS Spectrum/CT | PerkinElmer | In vivo bioluminescence imaging |
| Living Image | Revvity (formerly PerkinElmer) | v4.7.4.20726; https://www.revvity.com/category/in-vivo-imaging-software |
| FlowJo | BD Biosciences | v10.10; RRID:SCR_008520 |
| BMG FLUOstar Omega / CLARIOstar | BMG LABTECH | Luminescence plate reader |
| Rad Source RS2000 | Rad Source Technologies | Irradiation |
| GraphPad Prism | GraphPad Software | v11.1.0; RRID:SCR_002798 |
| NanoSight NTA software | Malvern Panalytical | v3.4; https://www.malvernpanalytical.com/en/support/product-support/nanosight-range/nanosight-ns300 |
| BD FACSDiva | BD Biosciences | v9.0.1; https://www.bdbiosciences.com/en-us/products/software/instrument-software/bd-facsdiva-software |
| NIS-Elements | Nikon | NIS-Elements AR 4.60.00 (Build 1171), RRID:SCR_014329; https://www.microscope.healthcare.nikon.com/products/software/nis-elements |
| NIS-Elements Denoise.ai | Nikon | Time-lapse image denoising |
| Image Lab | Bio-Rad | v5.1-v6.1.0; RRID:SCR_014210 |
| ChemiDoc imaging system | Bio-Rad | ChemiDoc MP |
| TissueLyser | Qiagen | Tissue homogenization |
| Imaris | Oxford Instruments | V10.2.0; image visualization and movie generation |
| VSDC Video Editor | Flash-Integro, LLC | Movie playback acceleration |
| Vanquish Neo liquid chromatography system | Thermo Fisher Scientific | Liquid chromatography for LC-MS/MS |
| Orbitrap Eclipse mass spectrometer | Thermo Fisher Scientific | Data-independent acquisition mass spectrometry |
| DIA-NN | (Demichev et al., 2020) | v1.8.1; library-free DIA data analysis and protein quantification |
| R | R Core Team | v4.5.0; proteomic statistical analysis |
| proDA | (Demichev et al., 2020) | v1.22.1; differential protein-enrichment analysis |

## RESOURCE AVAILABILITY

### Lead contact

Further information and requests for resources and reagents should be directed to and will be fulfilled by the lead contact, Rohit Bose.

## Materials availability

TRE-EVRep and TRE-FLG reporter mice and plasmid constructs generated in this study are available from the lead contact subject to applicable institutional requirements.

## Data and code availability

Proteomic data have been deposited in the ProteomeXchange Consortium via the PRIDE partner repository under accession PXD086219.

Public EPCAM expression data analyzed in this study were obtained from the UCSC Xena GDC hub using the TCGA-PRAD.star_tpm.tsv, TCGA-LUAD.star_tpm.tsv, and TCGA-LUSC.star_tpm.tsv datasets.

This paper does not report original code.

Any additional information required to reanalyze the data reported in this paper is available from the lead contact upon request.

## EXPERIMENTAL MODEL AND STUDY PARTICIPANT DETAILS

### Human participants and specimens

Peripheral blood was obtained from healthy donors and patients with prostate adenocarcinoma or metastatic lung adenocarcinoma. Fresh prostate tumor tissue and matched urine were obtained from patients undergoing radical prostatectomy.

Tumor regions used for EV isolation were pathologist-confirmed. Prostate adenocarcinoma patient specimens were collected under UCSF IRB 11-05226, and metastatic lung adenocarcinoma patient specimens were collected under UCSF IRB protocol CC136512 at UCSF. Patient characteristics are provided in Tables S1-S3. All participants provided written informed consent prior to specimen collection.

### Mouse strains and husbandry

All mouse experiments were performed in accordance with protocols approved by the Institutional Animal Care and Use Committees of Weill Cornell Medical College (protocol 2013-0116) and the University of California, San Francisco (protocol AN205866). Mice were maintained under specific pathogen-free conditions with ad libitum access to food and water. Mouse strains, alleles, sources, and identifiers are provided in the Key Resources Table.

Mice of both sexes were used and were allocated to experimental groups by genotype; sex was not a selection criterion. Mice were 8–25 weeks old at experimental endpoints unless otherwise indicated: approximately 8–12 weeks for Cre-driver experiments, 20–25 weeks for tumor models, and 16–22 weeks for bone marrow chimeras. Littermates were used as controls when available. Studies were not blinded.

### Generation of TRE-EVRep and TRE-FLG reporter mice

TRE-EVRep and TRE-FLG reporter mice were generated by targeted integration of the corresponding reporter constructs into the Col1a1 3′ UTR locus of KH2 embryonic stem (ES) cells of a (C57BL/6 × 129S4/SvJae)F1 background, which carry M2rtTA targeted to the endogenous Rosa26 locus. Sequence-verified Col1a1-TRE-EVRep and Col1a1-TRE-FLG targeting constructs were co-electroporated with pCAG-Flpe into KH2 ES cells to mediate Flp-dependent targeting. Following electroporation, ES cells were selected with hygromycin for 7 days, and resistant clones were isolated and screened by PCR for targeted integration at Col1a1. Reporter expression in selected clones was evaluated following doxycycline induction by measurement of NanoLuc activity in cell lysates and conditioned medium and by immunoblotting. Two independently targeted ES-cell clones for each reporter were used for blastocyst injection at the Transgenic Mouse Laboratory, NYU Langone Medical Center. One chimera for each reporter was bred to C57BL/6J mice to establish germline transmission. Germline-positive offspring were identified by genotyping, and the reporter lines were maintained on a C57BL/6J background. KH2 ES cells were as described previously (Beard et al., 2006).

### Cell lines and culture conditions

Human 293CT (Lenti-X 293T) cells were obtained from Clontech (Takara Bio). MDA-MB-231 human breast adenocarcinoma cells (female donor) were from laboratory stock previously described in Luga et al. (2012). LNCaP clone FGC human prostate carcinoma cells (male donor) were obtained from ATCC, NCI-H2009 (female donor) and A549 (male donor) human lung adenocarcinoma cells were provided by Dr. Gina DeNicola.

Mouse melanoma cultures Mel_F1-F3 and Mel_E1-E3 were derived in this study from primary tumors of female (Mel_F1-F2 and Mel E1-E2) and male (Mel_F3 and Mel_E3) donor mice. Cell-line sources and identifiers are provided in the Key Resources Table.

293CT cells were cultured in DMEM containing 10% FBS; MDA-MB-231, LNCaP, and NCI-H2009, and A549 cells were cultured in RPMI containing 10% FBS. Mouse melanoma cultures Mel_F1-F3 and Mel_E1-E3 were cultured in Advanced DMEM/F-12 containing 10% FBS and 2mM L-Glutamine. Cells were maintained at 37°C in a humidified atmosphere containing 5% CO₂. Cells were used at passages 13 and 18 for 293CT, 14 for MDA-MB-231, 18 for LNCaP clone FGC, 13 and 20 for NCI-H2009, 15 for A549, 7 for Mel_F1, 6 for Mel_F2, 4 for Mel_F3, 9 for Mel_E1, 5 for Mel_E2 and 4 for Mel_E3. All cell lines tested negative for mycoplasma using the MycoAlert Mycoplasma Detection Kit (Lonza).

### Generation of melanoma cells from mouse tumors

Melanoma cell cultures were established from primary tumors arising in Braf^V600E^; Pten^fl/fl^; Tyr-CreERT2 mice carrying CAGs-LSL-rtTA3 and TRE-FLG or TRE-EVRep reporter alleles. Six independent tumor-derived cultures were used: Mel_F1-F3 derived from FLG-expressing tumors, and Mel_E1-E3, derived from EVRep-expressing tumors.

Fresh tumors were dissociated as described below for lung tissue. Tumor-derived cells were cultured as described above and enriched for reporter expression by fluorescence-activated cell sorting for GFP before conditioned-medium collection and EV analysis.

## METHOD DETAILS

### Reporter design and cloning

Reporter constructs were generated in a lentiviral expression backbone under control of a CMV enhancer/chicken β-actin promoter. EVRep contains two segments derived from human PTGFRN, comprising amino acids 1–42 and 688–873, separated by a 3×FLAG epitope tag and VN junction. NanoLuc luciferase and monomeric eGFP (mEGFP) were fused downstream of the PTGFRN-derived sequence. EVRep-S contains a further truncated human PTGFRN sequence comprising amino acids 1–28 and 825–873, with the same 3×FLAG-VN insertion and NanoLuc–mEGFP reporter module.

FLG contains the 3×FLAG–NanoLuc–mEGFP reporter module without PTGFRN-derived sequences and served as the non-targeted reporter control. PTGFRN-Rep contains full-length mouse Ptgfrn with a 3×FLAG insertion between amino acids 151 and 152, followed by NanoLuc and mEGFP. CD81-Rep contains full-length human CD81 with a 3×FLAG insertion between amino acids 52 and 53, followed by NanoLuc and mEGFP. Palmitoylation-based reporters contained the N-terminal GAP43-derived sequence MLCCMRRTKQ fused either directly to mEGFP (Palm-GFP) or to NanoLuc followed by mEGFP (Palm-NLuc-GFP) (Lai et al., 2015). The parental vector lacking a reporter coding sequence served as an empty-vector control.

NanoLuc and GFP coding sequences were derived from existing plasmids, whereas the remaining engineered sequences were synthesized as gBlocks. Constructs were generated by standard restriction digestion and ligation and verified by restriction digest and Sanger sequencing, followed by whole-plasmid sequencing.

Reporter constructs containing mEGFP encoded the A206K monomerizing mutation. Exact reporter architectures, junction/linker sequences, mutations, and sequence-defined features are provided in Key resources table.

### Generation of reporter-expressing cell lines

Lentivirus encoding the indicated reporter constructs was produced in 293CT cells by co-transfection of the corresponding pLVX-CAG reporter vector with psPAX2 and pVSV-G packaging plasmids using Lipofectamine 3000. Viral supernatants were collected approximately 70 h after transfection, clarified by centrifugation, filtered through a 0.45-μm PVDF membrane, and concentrated using Lenti-X.

Stable reporter-expressing 293CT, MDA-MB-231, H2009 , and A549 cell populations were generated by lentiviral transduction in the presence of 8 μg/mL polybrene followed by selection with 1 μg/mL puromycin. Stable populations were used without GFP-based sorting or reporter induction.

Mouse melanoma cultures carrying TRE-FLG or TRE-EVRep alleles were generated directly from reporter-bearing tumors as described above and were not lentivirally transduced. Reporter expression was induced with doxycycline before conditioned-medium experiments.

### Preparation of EV-depleted culture medium

EV-depleted culture medium was prepared by ultracentrifugation of FBS-containing medium at 120,000 × g for 3–12 h, followed by filtration through a 0.1-μm filter.

Medium was prepared using the basal medium and FBS concentration specified for each cell line.

### Conditioned-medium collection and preprocessing

For conditioned-medium (CM) experiments, cells were cultured in the corresponding basal medium containing EV-depleted FBS. The conditions described below summarize multiple independent CM preparations for each cell line; where a range is given, it spans those preparations.

LNCaP cells were seeded in 15cm dishes at approximately 20% confluence in 25 mL RPMI containing 10% EV-depleted FBS and conditioned for 7 days, with 5 mL fresh medium added on day 3. CM was collected at approximately 80% confluence; cell viability at collection was approximately 80%.

H2009 cells were seeded in 15cm dishes at approximately 20% confluence in 25 mL RPMI containing 10% EV-depleted FBS and cultured to approximately 80% confluence. For preparations used for nanoscale flow cytometry EV analysis, cells were conditioned for 3 days in 10% EV-depleted FBS-containing RPMI; CM was collected at approximately 80% confluence, with approximately 98% viability. For preparations used for intratracheal EV administration, cells were rinsed once with PBS and conditioned for 3 days in 25 mL serum-free RPMI. At collection, cultures contained 2.81–3.14 × 10⁷ cells per 15cm dish with 95.2%–98.7% viability.

For MDA-MB-231 reporter-partitioning experiments, 3.3 × 10⁶ cells were seeded per 15-cm dish in 25 mL complete medium and cultured for 48 h. Medium was then replaced with 25 mL RPMI containing 10% EV-depleted FBS and conditioned for 48 h. Cell viability at collection was 95-98%.

For reporter-expressing 293CT preparations used for nanoscale flow cytometry, cells were seeded in 15cm dishes at approximately 10% confluence and cultured for 72 h, followed by conditioning for 24 h in 25 mL phenol red-free DMEM containing 10% EV-depleted FBS. Cell viability at collection was 90–97%. For 293CT preparations used for anti-FLAG immunoprecipitation, immunoblotting, and reporter-partitioning analyses, cells were conditioned for 24 h in 25ml DMEM containing 1% EV-depleted FBS; viability at collection was 85–97%.

For tumor-derived melanoma cultures, 4–5 × 10⁵ cells were seeded per 15cm dish in 25ml Advanced DMEM/F-12 containing 10% FBS, 2mM L-Glutamine and 0.9 μg/mL doxycycline. CM was collected 3 days after seeding. Cell viability at collection was 96–98%.

CM was sequentially clarified at 300 × g for 10 min and 800 × g for 10 min. Clarified CM was processed immediately or stored at 4°C for up to 1 week before downstream analysis. Aliquots of clarified CM were retained as input controls where indicated.

### Isolation of extracellular vesicles from conditioned medium

For LNCaP and H2009 EV-enriched preparations used for nanoscale flow cytometry, approximately 150 mL clarified CM was further centrifuged at 4,000 × g for 30 min at 4°C. The resulting supernatant was ultracentrifuged at 120,000 × g (r_max) for 1 h at 4°C using an SW 28 rotor. Pellets were washed in 0.1-μm-filtered PBS by a second ultracentrifugation at 120,000 × g (r_max) for 1 h at 4°C using the same rotor and resuspended in 600 μL PBS. Preparations were stored at −80°C until analysis.

For the H2009 EV preparations used for intratracheal administration, 420 mL clarified serum-free CM was further centrifuged at 4,000 x g for 30 min at 4C. The resulting supernatant was ultracentrifuged at 100,000 × g for 2 h at 4°C. The resulting pellets were resuspended in approximately 1 mL residual supernatant, pooled, and transferred to a 12-mL SW41 tube for a second ultracentrifugation at 100,000 × g for 2 h at 4°C. The final pellet was washed with 12 mL PBS and resuspended in 800 μL PBS. Preparations were stored at −80°C until intratracheal administration.

For 293CT EV-enriched preparations used for nanoscale flow cytometry, 12 mL clarified CM was further centrifuged at 4,000 × g for 30 min at 4°C. The resulting supernatant was ultracentrifuged at 120,000 × g for 1 h at 4°C using an SW 41 Ti rotor. Pellets were washed in 0.1-μm-filtered PBS by a second ultracentrifugation at 120,000 × g for 1 h at 4°C using the same rotor and resuspended in 300 μL PBS. Preparations were analyzed immediately.

For CM fractionation and NanoLuc analysis, 38 mL clarified CM was centrifuged at 2,000 × g for 20 min at 4°C. The resulting supernatant was ultracentrifuged at 10,000 × g for 40 min at 4°C using an SW 28 rotor, and the resulting supernatant was ultracentrifuged at 100,000 × g for 2 h at 4°C using the same rotor. Pellets were resuspended in 300 μL residual CM and assayed for luciferase activity.

For CM fractionation and immunoblot analysis, 240 mL LNCaP CM or 12 mL 293CT CM, clarified as described above, was centrifuged at 2,000 × g for 20 min at 4°C. The resulting supernatant was ultracentrifuged at 10,000 × g for 40 min at 4°C, and the resulting supernatant was ultracentrifuged at 100,000 × g for 2 h at 4°C. An SW 28 rotor was used for the LNCaP preparations, and an SW 41 Ti rotor was used for the 293CT preparations. Pellets were washed with PBS where indicated. Final pellets were resuspended in 300 μL buffer or medium and processed for immunoblotting.

For large-volume preparations, pellets from parallel tubes were pooled, diluted with PBS, and subjected to additional ultracentrifugation at 100,000 × g as required for concentration or washing.

Preparations obtained using these procedures are referred to as EV-enriched preparations or fractions rather than purified EVs.

### Reporter analytical-sensitivity analysis

For limit-of-detection analysis, H2009 cells were conditioned for 3 days in 25 mL of RPMI containing 1% EV-depleted FBS to approximately 100% confluence; at collection, cultures contained 3.0 × 10⁷ cells per 15-cm dish with 98% viability. Conditioned medium from H2009 cells stably expressing EVRep or empty vector was clarified sequentially at 300 × g for 10 min, 800 × g for 10 min, and 4,000 × g for 30 min at 4°C. For serial dilution analysis, 1.5 mL CM was diluted into 13.5 mL PBS containing 2% freshly collected human serum that had been passed through a 0.2-μm filter, with subsequent dilutions prepared sequentially from the preceding dilution.

Diluted samples were stained with PE-conjugated anti-EpCAM or the corresponding PE-conjugated IgG isotype control for 2 h at 4°C with gentle agitation. Following centrifugation at 4,000 × g for 5 min at 4°C, 12.5 mL of each sample was ultracentrifuged at 120,000 × g for 1 h using an SW 41 Ti rotor. Pellets were resuspended in approximately 350 μL residual medium, and aliquots were analyzed for NanoLuc activity and by nanoscale flow cytometry.

The limit of blank (LoB) was calculated as LoB = mean_blank + 1.645 × SD_blank, and the limit of detection (LoD) as LoD = LoB + 1.645 × SD_low-level, where SD_blank and SD_low-level are the standard deviations of the blank and low-level sample measurements, respectively.

The dilution corresponding to the calculated detection threshold was determined for each assay.

### Human blood collection and processing

Peripheral blood was collected from healthy donors and patients with prostate adenocarcinoma or metastatic lung adenocarcinoma into K2EDTA tubes for preparation of plasma used for EV nanoscale flow cytometry and nanoparticle tracking analysis, or into serum collection tubes for preparation of serum used in EVRep limit-of-detection experiments. Blood from healthy donors and patients with metastatic lung adenocarcinoma was collected by standard peripheral venipuncture. Blood from patients with prostate adenocarcinoma was collected preoperatively through an indwelling catheter.

Blood samples were maintained at room temperature and processed within 1–8 h of collection (average, 3–5 h). Plasma was prepared by sequential centrifugation at 300 × g for 20 min, 300 × g for 10 min, and 800 × g for 10 min at room temperature, with the resulting supernatant transferred to a new tube after each centrifugation step without disturbing the pellet. Following the 800 × g centrifugation, the resulting supernatant was centrifuged at 4,000 × g for 1 h at room temperature, and the resulting plasma supernatant was transferred to a new tube. All centrifugation steps were performed using an Eppendorf 5910 R centrifuge with the maximum brake setting.

Processed plasma was aliquoted in 1-mL volumes into polypropylene microcentrifuge tubes and stored at −80°C until analysis. Samples underwent no more than one freeze-thaw cycle; a single freeze-thaw cycle and storage for up to one year have been reported not to significantly affect the measured concentration or diameter of EVs in plasma, urine and saliva (Yuana et al., 2015). Before EV analysis, frozen plasma was thawed at room temperature, mixed, and centrifuged at 10,000 × g for 5 min at 4°C using an Eppendorf 5430 R centrifuge. The resulting supernatant was used for subsequent analyses.

Fresh serum used for EVRep limit-of-detection experiments was prepared from blood collected in serum collection tubes. Blood was allowed to clot for 1 h at room temperature and centrifuged at 4,000 × g for 10 min at 4°C. The resulting supernatant was transferred to a new tube and ultracentrifuged at 10,000 × g for 10 min at 4°C using an SW 40 Ti rotor. The resulting serum supernatant was used for the EVRep limit-of-detection experiments.

### Human urine collection and processing

Urine (40–100 mL) was collected from plasma- and tumor-matched patients with prostate adenocarcinoma (n = 4) via a urinary catheter prior to surgery. Samples were collected into plastic collection cups without preservatives at the same time as blood collection and before tumor resection.

Fresh urine was maintained at 4°C and processed within 4–12 h of collection. Urine was sequentially centrifuged at 300 × g for 20 min, 300 × g for 10 min, and 800 × g for 10 min at 4°C to remove cells and residual cellular material. Following the 800 × g centrifugation step, EGTA was added to the resulting supernatant to a final concentration of 0.5 mM. The supernatant was subsequently centrifuged at 4,000 × g for 30 min at 4°C to remove cellular debris, followed by ultracentrifugation at 120,000 × g for 1 h at 4°C using a Beckman Coulter SW 40 Ti swinging-bucket rotor to pellet EV-enriched material.

The 120,000 × g pellet was resuspended in 10 mL PBS and ultracentrifuged again at 120,000 × g for 1 h at 4°C using the same rotor. The resulting washed EV-enriched pellet was resuspended in 100 μL PBS and stored at −80°C until analysis. Samples underwent no more than one freeze-thaw cycle. No additional treatment to deplete or disrupt uromodulin was performed.

### Human tumor tissue collection and preparation of tumor EV-enriched fractions

Fresh tumor tissue was obtained by radical prostatectomy from patients with prostate adenocarcinoma.

For preparation of tumor EV-enriched fractions, 100–300 mg of tumor tissue was minced with a scalpel in 10 mL PBS and incubated at 37°C for 15 min. The tissue suspension was sequentially centrifuged at 300 × g for 20 min, 300 × g for 10 min, and 800 × g for 10 min at 4°C to remove cells and residual cellular material.

Following the 800 × g centrifugation step, EGTA was added to the resulting supernatant to a final concentration of 0.5 mM. The supernatant was subsequently centrifuged at 4,000 × g for 30 min at 4°C to remove cellular debris, followed by ultracentrifugation at 120,000 × g for 1 h at 4°C using a Beckman Coulter SW 40 Ti swinging-bucket rotor.

The 120,000 × g pellet was not subjected to an additional wash and was resuspended directly in 100 μL PBS. EV-enriched preparations were stored at −80°C until analysis and underwent no more than one freeze-thaw cycle.

### Mouse liver tissue preparation and EV fractionation

Mice were perfused through the left ventricle with 20 mL PBS followed by 5 mL digestion buffer. The liver was collected and incubated in 8 mL digestion buffer for 30 min at 37°C with inversion every 2–3 min. Digestion buffer consisted of Ca²⁺/Mg²⁺-free HBSS containing 4 mg/mL Collagenase D and 0.4 mg/mL DNase I. Digestion was terminated by addition of EDTA to a final concentration of 5 mM. Tissue was then diluted with cold HBSS to approximately 50 mL, gently triturated, and passed through a 100-μm cell strainer. Samples were centrifuged at 50 × g for 2 min at 4°C, and the supernatant was centrifuged at 300 × g for 10 min at 4°C. The supernatant was further sequentially centrifuged at 300 × g for 10 min, 800 × g for 10 min, and 2,000 × g for 20 min at 4°C, with the supernatant carried forward after each step. Following passage through a 0.8-μm filter, the supernatant was ultracentrifuged at 10,000 × g for 40 min at 4°C using an SW 28 rotor. The 10K pellet was resuspended in PBS, and the supernatant was ultracentrifuged at 100,000 × g for 2.5 h at 4°C using the same rotor. The 100K pellet was resuspended in 0.8 mL PBS. Preparations were flash-frozen and stored at −80°C until analysis.

### Mouse serum and plasma collection and preprocessing

Mouse blood (0.2–1 mL) was collected by cardiac puncture using 26G × 1/2-in needles. For serum preparation, blood was collected into serum tubes and allowed to clot for 30 min at room temperature. For plasma preparation, blood was collected into syringes containing 20 μL of 0.25 M EDTA, transferred to tubes containing an additional 10 μL of 0.25 M EDTA, gently mixed, and processed within 15 min–1 h of collection.

Serum and plasma were sequentially clarified at 300 × g for 20 min, 300 × g for 10 min, and 800 × g for 10 min, with the resulting supernatant transferred to a new tube after each centrifugation step. Serum was processed at 4°C, and the resulting supernatant was further centrifuged at 10,000 × g for 10 min at 4°C using an Eppendorf 5430 R centrifuge. Plasma was processed at room temperature. Clarified serum and plasma were maintained on ice for immediate analysis or stored at −80°C until use.

For differential fractionation, 100 μL serum or plasma was diluted in 4.5 mL Ca²⁺/Mg²⁺-free PBS and centrifuged at 800 × g for 10 min at 4°C. The resulting supernatant was subjected to differential centrifugation and fractionation as described below.

### Mouse BAL fluid, bile, and urine collection and preprocessing

Bronchoalveolar lavage (BAL) fluid was collected by tracheal cannulation using cold Ca²⁺/Mg²⁺-free PBS containing 100 μM EDTA. The lungs were initially inflated with approximately 0.8 mL buffer and lavaged five times with approximately 1 mL buffer per lavage. Recovered BAL fluid was diluted to 14 mL with lavage buffer and immediately clarified at 4°C by two sequential centrifugations at 200 × g for 10 min, followed by centrifugation at 300 × g for 10 min and 800 × g for 10 min. The supernatant from each centrifugation was transferred to the subsequent centrifugation step. The clarified BAL supernatant was passed through a 0.8-μm filter before downstream fractionation.

Bile and urine were collected into syringes containing 20 μL of 0.25 M EDTA and immediately diluted in 1 mL Ca²⁺/Mg²⁺-free PBS. Pooled samples were centrifuged at 200 × g for 10 min at 4°C, and the supernatants were maintained on ice until further processing. Before downstream fractionation, bile and urine samples were diluted to final volumes of 14 mL and 4.5 mL, respectively.

BAL fluid, bile, and urine were subsequently processed using the differential centrifugation and fractionation workflow described below.

### Mouse lung tissue dissociation

Before collection, lungs were inflated through the trachea with 1 mL digestion buffer and perfused through the right ventricle with 3 mL digestion buffer. Lung lobes were excised, cleared of tracheal and connective tissue, and minced on ice. Digestion buffer consisted of Ca²⁺/Mg²⁺-free HBSS containing 4 mg/mL Collagenase D and 0.4 mg/mL DNase I. Approximately 15 mL digestion buffer was used for normal lungs and 20–30 mL for tumor-bearing lungs. Minced tissue was digested for 30 min at 37°C with intermittent mixing, and digestion was terminated by addition of EDTA to a final concentration of 5 mM.

Digested tissue was passed through a 100-μm cell strainer with cold HBSS and centrifuged at 300 × g for 10 min at 4°C. The supernatant was retained where indicated for tissue EV analysis. The cell pellet was incubated with 2 mL cold ACK lysis buffer for 30 s–1 min on ice to lyse erythrocytes, and lysis was terminated by dilution in PBS containing 10% FBS. Cells were passed through a 70-μm cell strainer and centrifuged at 300 × g for 10 min at 4°C. The resulting cell pellet was resuspended in PBS containing 10% FBS and maintained cold for subsequent cellular flow cytometry and cell isolation.

### Tumor EV preparation from lung digestion fluid

The supernatant recovered following lung tissue dissociation and centrifugation at 300 × g for 10 min was retained for tumor EV analysis. Digestion fluid was further clarified at 4°C by two sequential centrifugations at 300 × g for 10 min, followed by centrifugation at 800 × g for 10 min, with the supernatant transferred to each subsequent centrifugation step. EDTA was added to a final concentration of 0.5 mM. The clarified supernatant was passed through a 0.8-μm filter and subsequently processed using the differential centrifugation and fractionation workflow described below.

### Bone marrow and thymus preparation for EV fractionation

Bone marrow was isolated from femurs and tibias and resuspended in 5 mL Ca²⁺/Mg²⁺-free PBS containing 1% FBS. Thymus was collected in 5 mL Ca²⁺/Mg²⁺-free PBS containing 1% FBS and mechanically dissociated using a syringe plunger. Samples were maintained on ice during collection.

Bone marrow and thymus preparations were centrifuged at 300 × g for 10 min, and the resulting supernatants were retained for EV analysis. Supernatants were then sequentially clarified at 300 × g for 10 min, and 800 × g for 10 min, with the resulting supernatant transferred to a new tube after each centrifugation step. Clarified supernatants were subsequently subjected to differential centrifugation and fractionation as described below.

### Differential centrifugation and fractionation

Mouse biofluids and tissue-derived preparations were sequentially fractionated at 4°C. Samples were centrifuged at 2,000 × g for 20 min to generate the 2K pellet. The resulting supernatant was ultracentrifuged at 10,000 × g for 40 min to generate the 10K pellet, and the resulting supernatant was ultracentrifuged at 100,000 × g for 2 h to generate the 100K pellet and 100K supernatant (soluble fraction). For NanoLuc analysis, pellets were resuspended without washing. Pellets from serum, plasma, urine, thymus, and bone marrow preparations were resuspended in 120 μL residual PBS, whereas pellets from bile, BAL fluid and tissue-derived preparations were resuspended in 300 μL residual PBS.

Differential centrifugation of CM is described above.

Ultracentrifugation was performed using Beckman Coulter Optima XPN-80 or XPN-100 ultracentrifuges with SW 28, SW 40 Ti, SW 41 Ti, or SW 60 Ti swinging-bucket rotors and compatible polypropylene tubes, with rotor and tube size selected according to sample volume.

### Nanoscale flow cytometry: instrument setup and acquisition

Samples were analyzed using a five-laser Cytek Aurora spectral flow cytometer equipped with an Enhanced Small Particle (ESP) detector configured with 16UV-16V-14B-10YG-8R detection channels. Instrument settings were compared with Cytek-recommended ESP settings and empirically adjusted for our experimental conditions. Detector settings were FSC = 1, SSC = 4, and SSC-B = 1, with all fluorescence channels set to 2,500. Events were triggered on FSC at a threshold of 1,000 and acquired at the low-flow setting (approximately 10–19 μL/min), with a programmed acquisition volume of 50-100 μL per sample. During sample acquisition, the abort rate remained at or below 10% of the event rate.

Apogee reference beads with manufacturer-specified diameters of 80/110 nm and 500 nm were identified using SSC-A and B1-A signals and used as operational size references to define the 80–500-nm analysis region. Rainbow fluorescent calibration beads were used to assess fluorescence detection in the YG1-A channel, which was used for PE-conjugated antibodies; B1-A was used for GFP and autofluorescence. PBS was analyzed to assess buffer and instrument background.

Data were analyzed using FlowJo v10.10. For each marker, the mean fluorescence intensity (MFI) of events within the operational 80–500-nm analysis region was divided by the MFI of events stained with the corresponding IgG isotype control within the same region and reported as the marker-to-isotype MFI ratio.

### Nanoscale flow cytometry: sample preparation and antibody staining

Human plasma, urine EV-enriched preparations, cell-line EV-enriched preparations, and tumor-EV-supplemented plasma were analyzed as indicated.

Frozen plasma was thawed at room temperature and centrifuged at 10,000 × g for 10 min at 4°C. Clarified plasma (4 mL) was diluted with 18 mL 0.1-μm-filtered PBS. For matched prostate tumor-EV supplementation experiments, diluted plasma was divided into two 11-mL aliquots; one was supplemented with the complete 100-μL patient-matched tumor EV-enriched preparation, and the other served as the unsupplemented control. Healthy donor and lung adenocarcinoma plasma were analyzed without supplementation.

Urinary EV-enriched preparations (100 μL) were diluted in 9 mL PBS and 2 mL 1% BSA in PBS. LNCaP- and H2009 EV-enriched preparations were generated from conditioned medium as described above and prepared for staining in the same manner as urinary EV-enriched preparations.

Samples were stained with PE-conjugated antibodies against EpCAM (clones 9C4 or QA20A75), CD81, CD45, or CD41, with the corresponding PE-conjugated IgG isotype controls. Antibody clones, vendors, catalog numbers, and matched isotype controls are provided in the Key Resources Table.

Antibody working solutions were prepared fresh in PBS at 2 μg/mL and centrifuged at 18,000 × g for 30 min at 4°C before use; the resulting supernatants were transferred to fresh tubes. For each staining condition, 1 mL sample was transferred to a 1.5-mL amber polypropylene microcentrifuge tube and combined with 10 μL antibody or matched isotype-control working solution, corresponding to 20 ng antibody per reaction and a final concentration of approximately 0.02 μg/mL. Unstained samples were included as controls. Samples were incubated for 2 h at 4°C with continuous rotation at 11 rpm.

Following staining, samples were centrifuged at 10,000 × g for 5 min at 4°C. A 0.9-mL aliquot was diluted in 3 mL filtered PBS and ultracentrifuged at 120,000 × g for 1 h at 4°C using an SW 60 Ti swinging-bucket rotor. The resulting EV-enriched pellet was resuspended in approximately 300 μL residual buffer.

### Background and assay controls

Unstained samples and matched PE-conjugated IgG1 κ and IgG2b κ isotype controls were included to assess fluorescence and antibody-associated background. PBS was analyzed to monitor buffer-derived particles and instrument background, and reference beads were acquired to monitor instrument performance. Antibody-plus-buffer controls were analyzed in parallel and showed no detectable antibody aggregation or background signal under the acquisition conditions used.

### Detergent sensitivity controls

For detergent controls, Triton X-100 was added to a final concentration of 0.25%, and samples were incubated for 30 min–3 h at room temperature in the dark before analysis.

### Cellular flow cytometry and sorting

Single-cell suspensions prepared from lung tissue were resuspended in PBS containing 1% FBS. Cells were incubated with Brilliant Stain Buffer and Fc receptor blocking antibody (anti-mouse CD16/32; 1:100) for 20 min on ice, followed by staining with fluorophore-conjugated antibodies for 30 min on ice. Cells were washed with PBS containing 1% FBS and centrifuged at 300 × g for 10 min at 4°C. DAPI (1:10,000) was added immediately before acquisition or sorting to exclude nonviable cells.

The lung myeloid panel comprised CD45-BV785, Siglec-F-BV421, CD11c-APC, F4/80-PE, CD11b-PerCP, Ly6G-BV605, and MHC class II-BV650. Antibody clones, vendors, and catalog numbers are provided in the Key Resources Table. Single-color controls were used for fluorescence compensation, and fluorescence-minus-one (FMO) controls were used to verify gating boundaries. Unstained and GFP-only controls were included where appropriate.

Cells were acquired and sorted using a BD FACSAria II controlled with FACSDiva software v9.0.1. Sorted populations were collected into DMEM containing 10% FBS and processed for downstream analyses as indicated. Reporter-positive cells were sorted from EVRep-expressing lungs by sequential gating on cells, singlets, live (DAPI-negative) cells, and GFP fluorescence. Flow cytometry data were analyzed using FlowJo v10.10.

### Identification of lung myeloid populations

Lung myeloid populations were identified using a gating strategy based on established surface-marker profiles (Misharin et al., 2013). Lung cells were sequentially gated by forward and side scatter, singlets, DAPI exclusion, and CD45 expression. Within live CD45+ cells, myeloid populations were initially separated according to CD11c and Siglec-F expression. Alveolar macrophages (AM) were identified within the CD11c+Siglec-F+ population and further resolved by CD11b and F4/80 expression. Eosinophils (EOS) were identified within the CD11c−Siglec-F+ population and further resolved by CD11b and F4/80 expression. CD11c−Siglec-F− cells were further analyzed to identify neutrophils (NEU) by Ly6G and CD11b expression; within the Ly6G− population, monocytes (MONO) and interstitial macrophages (IM) were distinguished by MHCII and F4/80 expression. Within the CD11c+Siglec-F− population, dendritic cell populations (DC1 and DC2) were resolved by CD11b and F4/80 expression.

In tumor-bearing lungs, the same gating framework was applied, with additional myeloid populations observed in tumor-bearing samples operationally designated as tumor-associated macrophages (TAM) and tumor-associated dendritic cells (TDC) based on their relative CD11c, Siglec-F, CD11b, F4/80, and MHCII immunophenotypes.

### Splenocyte preparation and dendritic-cell analysis

Spleens were mechanically dissociated with a syringe plunger in FACS buffer and passed through a 70-μm cell strainer. Cells were centrifuged at 200 × g for 8 min at 4°C, subjected to ACK-mediated erythrocyte lysis for 1–2 min, washed, counted, and processed for flow cytometry.

Splenic dendritic cells were identified using CD45, CD11c, and MHC class II, with B220, CD3, and Gr-1 used to exclude lymphoid and granulocytic populations. DAPI was used to exclude nonviable cells.

### Sorted-cell NanoLuc analysis and EVRep uptake index

Sorted lung myeloid populations were counted and lysed in TNTE buffer (composition below). NanoLuc activity was measured as described below and normalized to cell number.

The EVRep uptake index was calculated as: NanoLuc activity per cell × relative population abundance. Where indicated, values were normalized to alveolar macrophages (AM), with AM set to 1.

### NanoLuc luciferase assay

NanoLuc activity was measured in technical duplicate by mixing 50 μL sample with 50 μL Nano-Glo Luciferase Assay reagent (Promega) in white microplates using a BMG LABTECH FLUOstar Omega or CLARIOstar plate reader.

For low-signal samples, including biofluids, the FLUOstar Omega was operated at a gain of 3,600, whereas the CLARIOstar was operated using its enhanced dynamic range setting. For higher-signal samples, including tissue lysates, instrument gain was reduced as needed to maintain measurements below detector saturation.

For biofluid and EV-fractionation experiments, NanoLuc activity was measured in the indicated input, pellet, and supernatant fractions. Fraction-associated reporter activity was normalized to the corresponding input, which was set to 1. EV-associated reporter signal was calculated as the percentage of input activity depleted from the 100,000 × g supernatant following sequential centrifugation: % EV-associated signal = [1 − (100,000 × g supernatant signal/input signal)] × 100.

For tissue analysis, tissues were homogenized in TNTE buffer, and NanoLuc activity was normalized to BCA-determined protein concentration.

### Nanoparticle tracking analysis

Samples were diluted empirically so that measurements fell within a range of 2.5 × 10⁸–2.5 × 10⁹ particles/mL. Samples were analyzed using a NanoSight NS300 equipped with a 532-nm laser and sCMOS camera. Temperature was maintained constant between sample readings, and samples were introduced under continuous flow using a syringe-pump setting of 20.

For each sample, three 60-s videos were acquired at camera level 16. Videos were analyzed using NanoSight NTA software v3.4 with a detection threshold of 10, minimum track length of 8, and water viscosity. Particle concentrations were corrected for sample dilution, and particle size distributions were determined from tracked Brownian motion using the NTA software. Measurements from the three videos were summarized as mean ± SEM for each biological replicate.

Instrument performance was assessed using 100-nm reference beads, and 0.1-μm-filtered PBS served as the background control.

### Immunoblotting

Cells, EV-enriched preparations and tissues were lysed in TNTE buffer (50 mM Tris-HCl pH 7.4, 150 mM NaCl, 1 mM EDTA, 0.5% Triton X-100) supplemented with 10 mM sodium pyrophosphate, 25 mM NaF, 1 mM Na₃VO₄, 1 mM PMSF and cOmplete Mini protease inhibitor cocktail. Frozen tissues were lysed in 0.5–2 mL buffer with a single 5-mm stainless-steel bead in a TissueLyser (30 Hz, 3 min); PMSF was added immediately before and after lysis, and lysates were cleared at maximum speed for 30 min at 4°C. Protein concentration was determined with the Pierce BCA Protein Assay Kit.

Samples were combined with 4× NuPAGE LDS sample buffer containing 100 mM DTT and heated at 92°C for 5 min. Proteins were resolved on NuPAGE Bis-Tris gels in 1× MOPS buffer at 100–120 V and transferred to 0.45-μm nitrocellulose membranes at 250 mA for 1.5 h at 4°C in 25 mM Tris, 192 mM glycine, 20% (v/v) methanol. Transfer was confirmed by Ponceau S staining; membranes were scanned at 300 dpi before destaining and these scans served as the total-protein loading control. Membranes were blocked for 1 h at room temperature in 5% (w/v) BSA or non-fat milk in TBST (20 mM Tris pH 7.5, 137 mM NaCl, 0.1% Tween-20), incubated with primary antibodies overnight at 4°C at the dilutions given in the key resources table, washed in TBST, incubated with HRP-conjugated anti-rabbit (from donkey) or anti-mouse (from sheep) secondary antibody (Cytiva Amersham ECL; 1:10,000) for 1 h at room temperature, and washed again.

Signal was developed with SuperSignal West Dura and imaged on a Bio-Rad ChemiDoc MP using Image Lab software (versions 5.1–6.1.0) in signal-accumulation mode, with images captured before band saturation.

Blots were probed, as appropriate, for FLAG, GFP, NanoLuc, PTGFRN, CD81, CD63, actin, GRP94, GM130, and LAMIN A/C. Ponceau staining was used as a total-protein loading assessment where indicated. Antibody identifiers and dilutions are provided in the Key Resources Table.

### Anti-FLAG immunoprecipitation

Conditioned medium (50 mL) was precleared with 15 μL Dynabeads Protein G for 3 h at 4°C with rotation. The precleared supernatant was incubated with 1.41 μg rabbit anti-FLAG antibody for 18 h at 4°C, followed by addition of 10 μL Dynabeads Protein G and incubation for an additional 3 h at 4°C. Beads were collected magnetically, washed five times with PBS, resuspended in 100 μL PBS, and stored at −80°C for subsequent mass spectrometry.

### Mass spectrometry and proteomic analysis

Anti-FLAG immunoprecipitates prepared as described above were processed for on-bead protein digestion using the iST96 sample preparation kit (PreOmics, P.O.00027). Beads were washed twice with ice-cold PBS, and proteins were reduced, alkylated, and digested with Lys-C and trypsin mix for 90 min at 37°C with shaking at 500 rpm. Peptides were subsequently desalted, eluted, and dried completely in a vacuum concentrator (Labconco, 7810010). Dried peptides were resuspended in 2% acetonitrile containing 0.1% formic acid, and peptide concentrations were measured using the Protein A205 method on a NanoDrop spectrophotometer (Thermo Fisher Scientific). Peptide concentrations were adjusted to 0.1 μg/μL before LC-MS/MS analysis.

Samples were analyzed using a Thermo Scientific Vanquish Neo liquid chromatography system coupled to an Orbitrap Eclipse mass spectrometer. The chromatographic separation was performed over a 66-minute gradient with a flow rate of 300 nL/min on a 60 cm column with a 75 µm inner diameter. The gradient included a gradual increase in solvent B from 0% to 30% over 45 minutes, followed by an increase to 45% at 60 minutes, and finally 99% at 66 minutes. The mass spectrometer was operated in data-independent acquisition (DIA) mode. The full MS scans were acquired with a resolution of 60,000 with the normal mass range, scans 400 to 900 m/z, and the automatic gain control (AGC) target of 300% with an automatic maximum injection time. For the DIA master scan, HCD fragmentation was employed with a normalized collision energy (NCE) of 27%. DIA isolation windows of 12 m/z were used, covering the scan range of 145-1450 m/z as the full MS scan. MS/MS spectra were acquired at a resolution of 15,000 (Bruderer et al., 2017). The raw LFQ spectra were analyzed using DIA-NN, a neural network-based software (Demichev et al., 2020). The data were searched against the human-reviewed UniProt database. Trypsin was specified as the protease, allowing for up to one missed cleavage. Methionine oxidation and N-terminal acetylation were set as variable modifications, while cysteine carbamidomethylation was fixed. The analysis was conducted in library-free mode, with DIA-NN generating in silico spectral libraries directly from the protein sequence database. Default settings for precursor charge states and ion types were used for protein quantification, and a false discovery rate (FDR) threshold of 1% was applied (Barpanda et al., 2023).

### Proteomic data analysis

Differential protein enrichment was analyzed using proDA v1.22.1 in R v4.5.0. EVRep immunoprecipitates were compared separately with FLG and empty-vector controls, with three biological replicates derived from independent cultures and immunoprecipitation preparations per condition. For each comparison, protein abundances were log₂-transformed after addition of a pseudocount equal to half the smallest positive abundance across the six samples (4,069.165 abundance units for both comparisons). No additional between-sample normalization was applied. Missing abundance values were retained as missing and modeled using the abundance-dependent probabilistic dropout model implemented in proDA, without imputation.

Separate two-group models were fitted using default location and variance moderation. Log₂ fold changes were estimated from EVRep-minus-control contrasts, and differential enrichment was assessed using two-sided Wald tests implemented in test_diff. P values were adjusted using the Benjamini–Hochberg procedure across all 845 protein entries within each comparison. Proteins with an adjusted P value < 0.05 and an absolute estimated log₂ fold change ≥ 1 were considered differentially enriched. Volcano plots display estimated log₂ fold change versus −log₁₀(Benjamini–Hochberg-adjusted P value), with positive values indicating enrichment in EVRep immunoprecipitates. ExoCarta Top-100 proteins were highlighted, and selected EV-associated proteins were annotated.

### Transmission electron microscopy and vesicle quantification

EV-enriched pellets recovered at 100,000 × g were fixed in 4% paraformaldehyde and adsorbed onto Formvar/carbon-coated grids by floating grids coated-side down on 10-μL sample drops for 20 min at room temperature. Grids were washed in PBS, fixed in 1% (v/v) glutaraldehyde in 0.1 M sodium phosphate pH 7.4 for 5 min, and washed eight times in distilled water. Samples were contrasted in uranyl oxalate pH 7 for 5 min, then contrasted and embedded in a 1:3 (v/v) mixture of 1.5% uranyl acetate and 2% methyl cellulose for 10 min on ice. Excess fluid was blotted to leave a thin film, grids were air-dried for 5–10 min, and samples were imaged at 100 kV on a JEOL JEM-1400.

Vesicles were counted in 15 micrographs from each of two grids per condition, acquired at the same magnification. Counts were summed across the 30 micrographs for each condition. For each independent experiment, normalized vesicle number was calculated as the total count in the clodronate-liposome condition divided by the total count in the matched empty-liposome condition.

### Doxycycline and tamoxifen induction

Reporter expression was induced by feeding mice doxycycline-containing diet (625 mg/kg) for 7 days, unless otherwise indicated. For the longitudinal body-weight experiment, doxycycline-containing diet was administered for 3 weeks.

For tamoxifen-inducible Cre models, Cre recombination was induced by feeding mice tamoxifen-containing diet (500 mg/kg) for 3–5 days. Reporter expression was subsequently induced with doxycycline-containing diet as described above.

### Systemic reporter mouse model

Systemic reporter expression was achieved in TRE-FLG; Rosa26-M2rtTA and TRE-EVRep; Rosa26-M2rtTA mice. Reporter expression was induced with doxycycline as described above. For in vivo bioluminescence imaging experiments, M2rtTA; TRE-EVRep mice were maintained on the B6(Cg)-Tyr^c-2J/^J albino background.

### Tissue-specific reporter mouse models

Tissue-specific reporter expression was achieved by crossing CAGs-LSL-rtTA3; TRE-FLG or TRE-EVRep mice with Sftpc-CreERT2, Alb-Cre, Pdx1-Cre, Acta1-Cre, LysM-Cre, or Pf4-iCre. Reporter expression was induced by feeding mice doxycycline-containing diet (625 mg/kg) for 7 days before experimental analysis. Cre-negative and/or reporter-negative littermates were used as controls as indicated.

For Sftpc-CreERT2 mice, Cre recombination was induced with tamoxifen-containing diet (500 mg/kg) for 3–5 days before doxycycline-mediated reporter induction.

### Braf/Pten melanoma model

Melanomas were generated in mice carrying Braf ^LSL-V600E^, Pten^fl/fl^, Tyr-CreERT2, CAGs-LSL-rtTA3, and TRE-FLG or TRE-EVRep alleles. Tumor initiation was induced by topical administration of 1 μL of 5 mM 4-hydroxytamoxifen in DMSO to dorsally shaved skin. Reporter expression was induced by feeding mice doxycycline-containing diet (625 mg/kg) for 7 days before the experimental endpoint.

Tumors were collected for tissue analysis and for establishment of the Mel_F1-F3 and Mel_E1-E3 melanoma cultures described above. Braf ^LSL-V600E^, Pten^flox^, Tyr-CreERT2 alleles were described previously (Dankort et al., 2009; Karreth et al., 2011). Allele names are given using the human residue numbering of the BRAF V600E hotspot, as in the original descriptions of this allele (Dankort et al., 2009; Karreth et al., 2011); the corresponding residue in mouse Braf is V619.

### Genetically engineered lung tumor models

Lung tumors were generated in mice carrying either Rb1^fl/fl^; Pten^fl/fl^; Trp53^fl/fl^ (RbPP) or Kras^LSL-G12D^; Stk11^fl/fl^ (KS) alleles, together with CAGs-LSL-rtTA3 and TRE-FLG or TRE-EVRep reporter alleles. At ≥7 weeks of age, tumors were initiated by intratracheal administration of Ad5CMVCre (University of Iowa Viral Vector Core; 1 × 10⁸ PFU/mouse) under isoflurane anesthesia. Virus was prepared in MEM containing 10 mM CaCl₂, incubated for 20 min at room temperature, and administered in a final volume of 60 μL through a tracheal catheter. Control mice received Ad5CMVEmpty at the same dose and were prepared and administered identically.

At necropsy, lungs were weighed wet and assessed by gross inspection. Mice were classified as having nonvisible tumors when no macroscopically visible tumor was present and lung wet weight did not exceed that of Ad5CMVEmpty control mice. Mice with a macroscopically visible tumor and lung wet weight exceeding that of Ad5CMVEmpty controls were classified as having visible tumors.

Following tumor development, reporter expression was induced by feeding mice doxycycline-containing diet (625 mg/kg) for 7 days before experimental analysis. Tumors and plasma were collected for downstream reporter and EV analyses.

### Bone marrow transplantation

M2rtTA; TRE-reporter recipient mice were backcrossed to C57BL/6J mice for at least six generations before bone marrow transplantation. Bone marrow transplantation was performed using a protocol adapted from (Loizou et al., 2019). Recipient mice (>6 weeks old) were conditioned with two 5.5-Gy doses of X-ray irradiation administered 6 h apart (11 Gy total) using an RS 2000 irradiator. Donor bone marrow was isolated from femurs and tibias of 6–14-week-old mice, subjected to red blood cell lysis, passed through a 70-μm cell strainer, washed, and maintained on ice until transplantation. Each recipient received 2–3 × 10⁶ bone marrow cells by tail-vein injection on the day following irradiation.

Recipients were allowed to recover for at least 1 month before experimental manipulation. Hematopoietic reconstitution was assessed by flow cytometry of peripheral blood or splenocytes at the time points indicated in the corresponding figure legends, with sequential gating on cells, singlets, live (DAPI-negative) cells, and CD45.1 versus CD45.2 expression. Donor- and host-derived cells were distinguished using APC-conjugated anti-CD45.1 (clone A20) and PE-conjugated anti-CD45.2 (clone 104); reagent details are provided in the Key Resources Table. No minimum chimerism threshold was applied as an inclusion criterion; the degree of donor reconstitution in individual recipients is reported in the corresponding figures.

For reciprocal reporter chimeras, CD45.1 or CD45.2 donor and recipient mice were selected as appropriate to distinguish donor- from recipient-derived hematopoietic cells and to restrict EVRep expression either to radioresistant recipient tissues or to donor-derived hematopoietic cells. For DTR chimeras, CD45.2 bone marrow from CD11b-DTR, CD11c-DTR, or zDC-DTR donors was transplanted into CD45.1/CD45.2 recipient mice, permitting CD45.2 donor-derived hematopoietic cells to be distinguished from residual CD45.1/CD45.2 recipient-derived cells, as previously described (Jafri et al., 2017). EVRep expression was restricted to radioresistant recipient tissues, whereas the corresponding donor-derived hematopoietic populations expressed DTR. Diphtheria toxin was administered intraperitoneally 36 h before euthanasia at 20 ng/g body weight for CD11b-DTR, 5 ng/g for CD11c-DTR, or 12 ng/g for zDC-DTR chimeras. Depletion and/or donor chimerism were assessed by flow cytometry. Reporter expression was induced with doxycycline-containing diet (625 mg/kg) for 7 days before experimental analysis.

### Clodronate-mediated macrophage depletion

Macrophages were depleted by intravenous administration of clodronate liposomes (Clodrosome; Encapsula NanoSciences) at 10 µL/g body weight; control mice received an equivalent volume of control liposomes (Encapsome). Liposomes were administered 36–48 h before euthanasia.

Phagocyte depletion was assessed by F4/80 immunohistochemistry of liver and spleen.

### In vivo bioluminescence imaging

Nano-Glo substrate was diluted to 7% (v/v) in Ca²⁺/Mg²⁺-free PBS and administered intraperitoneally. Three minutes after substrate administration, mice were anesthetized with isoflurane and imaged using an IVIS Spectrum CT system with binning factor 8, f/1, a 21.8-cm field of view, open emission filter, and blocked excitation filter. Exposure time was adjusted according to signal intensity; representative exposure times were approximately 15–20 s. Images were analyzed using Living Image software v4.7.4.20726.

### Histology and immunohistochemistry

Tissues were fixed in 10% neutral-buffered formalin for 16–24 h, transferred to 70% ethanol, and processed for paraffin embedding by HistoWiz Inc. Paraffin-embedded tissues were sectioned at 4 μm. Immunohistochemistry and hematoxylin and eosin staining were performed by HistoWiz Inc.

Immunohistochemistry was performed using a Leica Bond RX automated stainer (Leica Microsystems). Following deparaffinization, heat-induced epitope retrieval was performed in citrate-based buffer (Leica Microsystems, AR9961) (pH 6) for 20 min at 100°C. Endogenous peroxidase was blocked using peroxide block buffer (Leica Microsystems, DS9800). Tissue was incubated with the GFP antibody (Abcam, ab183734) at 1:100 dilution for 30 minutes at room temperature, followed by DAB rabbit secondary reagents: polymer, DAB refine chromogen and hematoxylin counterstain (Leica Microsystems, DS9800) according to the manufacturer’s protocol.

For F4/80, epitope retrieval was performed by heat-induced epitope retrieval of the formalin-fixed, paraffin-embedded tissue using EDTA-based pH 9 solution (Leica Microsystems, AR9640) for 10 minutes at 100°C. Endogenous peroxidase was blocked using peroxide block buffer (Leica Microsystems, DS9800). Tissue was incubated with the F4-80 antibody (ThermoFisher, 14-4801-82) at 1:200 dilution for 30 minutes at room temperature, followed by DAB rat secondary reagents: Rabbit anti-Rat secondary (Vector, AI-4001), DAB refine chromogen and hematoxylin counterstain (Leica Microsystems, DS9800) according to the manufacturer’s protocol.

The slides were dried, coverslipped (Sakura Tissue-Tek Film) and visualized using an AT2 slide scanner (Leica Microsystems) at 40× magnification.

### Fluorescence and live-cell imaging

Reporter-expressing A549 cells (Fig. 2B) and live-cell time-lapse acquisitions (Movies S1-S2) were imaged using a ZEISS LSM 980 confocal microscope equipped with Airyscan 2 and a Plan-Apochromat 63x/1.40 NA oil-immersion objective. GFP fluorescence was acquired in Airyscan 2 Multiplex SR8Y mode using frame scanning. Time-lapse images were acquired at one frame/s for 60s. Cells were maintained at 37°C and 5% CO₂ throughout acquisition. GFP time-lapse sequences were processed using Fiji (ImageJ; version 1.54p) and were exported at 15 frame/s using H.264 encoding.

Live-cell epifluorescence images shown in Supplementary Fig. 2-1B were acquired using an ECHO Revolve R4 hybrid upright/inverted fluorescence microscope (Discover Echo).

### Intravital two-photon lung imaging

Intravital two-photon microscopy of the right lung was performed as previously described (Cleary et al., 2025). Five days before imaging, mice received PKH26-phagocytic cell linker (PKH26-PCL; 0.1 μM, 75 μL per mouse) by intratracheal instillation to label alveolar macrophages. On the day of imaging, mice were anesthetized with ketamine/xylazine (60/20 mg/kg, intraperitoneally), followed by endotracheal intubation and mechanical ventilation at a respiratory rate of 120 breaths/min and a tidal volume of 10 μL/g body weight. Anesthesia was maintained with 0.6%–1% isoflurane throughout the imaging procedure. The right thoracic cavity was surgically exposed, and the lung was stabilized beneath a thoracic imaging window using negative pressure (−40 mmHg). Time-lapse images were acquired using a Nikon A1R multiphoton microscope (UCSF Biological Imaging Development CoLab) equipped with a 25× water-immersion objective in Galvano scanning mode. Mice remained alive under general anesthesia and mechanical ventilation throughout image acquisition and were euthanized immediately after imaging.

### Image processing and movie generation for intravital lung imaging

Time-lapse images were acquired using Nikon NIS-Elements software and denoised using the NIS-Elements Denoise.ai module. The denoised ND2 files were subsequently converted to IMS format and imported into Imaris 10.2.0 (Oxford Instruments) for visualization and movie generation. Representative still images were exported from Imaris at a resolution of 300 dpi. The average acquisition interval was approximately 1.97 s per frame (0.51 frames/s). Movies were initially exported from Imaris at a playback frame rate of 5 frames/s and subsequently accelerated fivefold using VSDC Video Editor.

### Intratracheal EV administration and alveolar macrophage isolation

Control EVs and EVRep-positive EVs were prepared from H2009 cells stably expressing the empty-vector control construct and EVRep, respectively, as described above. EV preparations were thawed in a 37°C water bath and maintained on ice until instillation.

Mice were anesthetized with isoflurane, and 60 μL of EV preparation was administered intratracheally. Bronchoalveolar lavage was performed 2–3 h after instillation. Each mouse underwent three lavage cycles, with each cycle consisting of three sequential instillations and recoveries of 1 mL BAL buffer.

Recovered BAL cells were collected into 10 mL 10% FBS-HBSS and maintained on ice. Cells were passed through a 70-μm cell strainer and centrifuged at 400 × g for 5 min at 4°C. Erythrocytes were lysed with ACK buffer for 30 s–1 min on ice, followed by resuspension in 10% FBS-HBSS, centrifugation, and refiltering. Cells were subsequently processed for immunostaining and fluorescence-activated cell sorting as described above. Alveolar macrophages were operationally defined as CD45⁺CD11c⁺F4/80⁺ cells and sorted into polypropylene tubes containing 10% FBS-HBSS. Sorted cells were counted and lysed, and NanoLuc activity was measured as described above. Reporter activity was normalized to the number of sorted cells and expressed as NanoLuc signal per cell.

### Public TCGA gene-expression analysis

Bulk RNA-sequencing expression data were retrieved from the UCSC Xena GDC hub using xenaPython v1.0.14 in Python v3.11.4 and processed using pandas v2.1.4. The TCGA-PRAD, TCGA-LUAD, and TCGA-LUSC datasets (TCGA-PRAD.star_tpm.tsv, TCGA-LUAD.star_tpm.tsv, and TCGA-LUSC.star_tpm.tsv) were analyzed. Expression values were used on the supplied log₂(TPM + 1) scale without additional normalization or transformation. Genes were matched by Ensembl identifier after removal of version suffixes. The analyzed genes were EPCAM (ENSG00000119888), CD81 (ENSG00000110651), RHO (ENSG00000163914), ALB (ENSG00000163631), GAPDH (ENSG00000111640), and ACTB (ENSG00000075624).

Samples with TCGA sample-type codes 01, 02, 03, or 06 were included, yielding 502 PRAD, 530 LUAD, and 501 LUSC samples, representing 497, 516, and 501 unique participants, respectively. Samples were analyzed individually and were not collapsed by participant.

RHO and ALB were designated low-expression reference genes, and GAPDH and ACTB were included as expression references. An empirical low-expression threshold was defined as the 99th percentile of the pooled RHO and ALB expression values across all three cancer types, calculated using NumPy v1.26.4 with linear percentile interpolation. The resulting threshold was 6.19335 log₂(TPM + 1). Genes were ordered by pooled median expression and displayed using Matplotlib v3.8.2 as violin plots with overlaid box plots indicating the interquartile range and median; whiskers extended to the most extreme observations within 1.5 times the interquartile range, and individual outlier points were omitted. The analysis was descriptive, with no hypothesis testing or multiple-testing correction.

### Human Protein Atlas immunohistochemistry analysis

Antibody-specific EPCAM immunohistochemistry data were obtained from the Human Protein Atlas (HPA), version 25. Cancer-assay entries for prostate cancer and lung cancer were analyzed. For each antibody and cancer type, patient counts assigned to the HPA tumor-cell staining categories high, medium, low, or not detected were extracted. These categories incorporate both staining intensity and the fraction of stained tumor cells. The number of patients evaluated was calculated as the sum of the four category counts, and category percentages were calculated relative to this total. Detectable staining was defined as high, medium, or low staining.

CAB030012 (clone 9C4) was evaluated together with an independently selected comparator EPCAM antibody. To select the comparator, detection percentages were calculated for the alternative EPCAM antibodies CAB003809, CAB055098, and HPA026761 and averaged with equal weighting across prostate and lung cancer.

CAB055098 had the highest mean detection percentage and was selected as the comparator. Data were extracted using Python v3.11.4 with the standard-library xml.etree.ElementTree module and processed using pandas v2.1.4. Figures were generated using Matplotlib v3.10.8.

## QUANTIFICATION AND STATISTICAL ANALYSIS

Statistical analyses were performed using GraphPad Prism v11.1.0 (GraphPad Software), except for proteomic analyses, which were performed in R as described above. The statistical test used for each experiment is specified in the corresponding figure legend.

Data are presented as indicated in the figures and figure legends, including mean ± SEM, mean ± SD, median, or median with interquartile range.

For comparisons between two independent groups, Welch’s t tests, or Mann–Whitney tests were used as indicated. Paired t tests were used for matched measurements.

Comparisons among three or more independent groups were performed using ordinary one-way ANOVA with Tukey’s or Dunnett’s multiple-comparisons test, Welch’s ANOVA with Dunnett’s T3 multiple-comparisons test, or Kruskal–Wallis tests with Dunn’s multiple-comparisons test, as indicated. Repeated measurements were analyzed using repeated-measures one-way ANOVA with Geisser–Greenhouse correction and Dunnett’s multiple-comparisons test or two-way repeated-measures ANOVA with Šídák’s multiple-comparisons test, as indicated. Log10 transformation or analyses assuming a lognormal distribution were performed where specified in the figure legends.

For proteomic analyses, differential protein enrichment and multiple-testing correction were performed as described in the Proteomic data analysis section. Exact n values and P values are reported in the figure legends.

## ADDITIONAL RESOURCES

This study did not generate additional resources

---

**Supplementary Figure 1-1.**
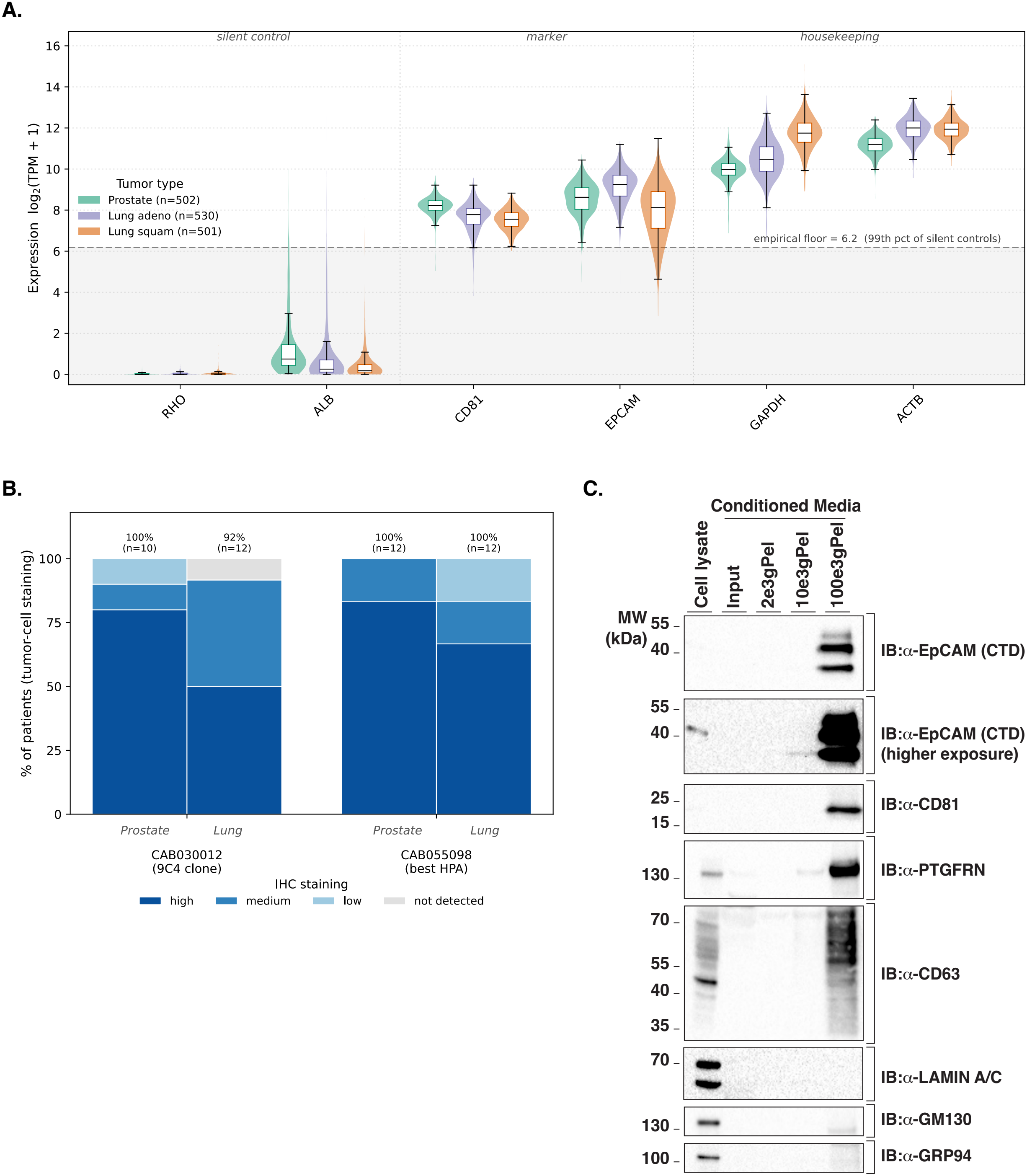
EpCAM is expressed in human adenocarcinomas and enriched in extracellular vesicles. **(A)** EPCAM and CD81 transcript expression relative to control genes in TCGA prostate and lung adenocarcinomas. Violin plots show bulk RNA-sequencing expression from TCGA prostate adenocarcinoma (PRAD; n = 502 samples), lung adenocarcinoma (LUAD; n = 530), and lung squamous cell carcinoma (LUSC; n = 501), obtained from the UCSC Xena GDC STAR-TPM datasets and displayed as log₂(TPM + 1). RHO and ALB serve as putative low-expression controls (“silent control”), and GAPDH and ACTB serve as housekeeping-gene references. Genes are ordered by median expression across all included samples. Overlaid boxes indicate the interquartile range, lines indicate medians, and whiskers extend to the most extreme observations within 1.5 times the interquartile range; individual outlier points are omitted. The dashed line indicates the 99th percentile of pooled RHO and ALB expression across all three cohorts (6.193 log₂[TPM + 1], approximately 72.2 TPM), with values below this reference shaded gray. **(B)** EpCAM protein staining in prostate and lung adenocarcinomas by antibody. Stacked bars show the percentages of patients with high, medium, low, or undetected tumor-cell EpCAM staining in Human Protein Atlas (HPA, version 25) immunohistochemistry data. Results are shown for CAB030012 (clone 9C4, also used for EV analysis in Fig. 1) and CAB055098. CAB055098, labeled “best HPA,” was selected as the alternative EPCAM antibody with the highest unweighted mean detection percentage across prostate and lung cancers. Numbers above bars indicate the percentage of patients with detectable staining (high, medium, or low) and the number evaluated. CAB030012 detected EpCAM in 10/10 prostate cancers (100%) and 11/12 lung cancers (92%, rounded); CAB055098 detected EpCAM in 12/12 cases in each cancer group. Staining categories are HPA composite scores incorporating staining intensity and the fraction of stained tumor cells. The lung group uses the HPA aggregate lung-cancer classification. **(C)** Immunoblot analysis of LNCaP total cell lysate and conditioned-medium fractions following sequential centrifugation at 2,000 × g, 10,000 × g, and 100,000 × g. Blots were probed for EpCAM and EV-associated proteins CD81, PTGFRN, and CD63; LAMIN A/C, GM130, and GRP94 mark nuclear, Golgi, and ER compartments, respectively. EpCAM is shown at two exposures. Pel, pellet; MW, molecular weight.

**Supplementary Figure 1-2.**
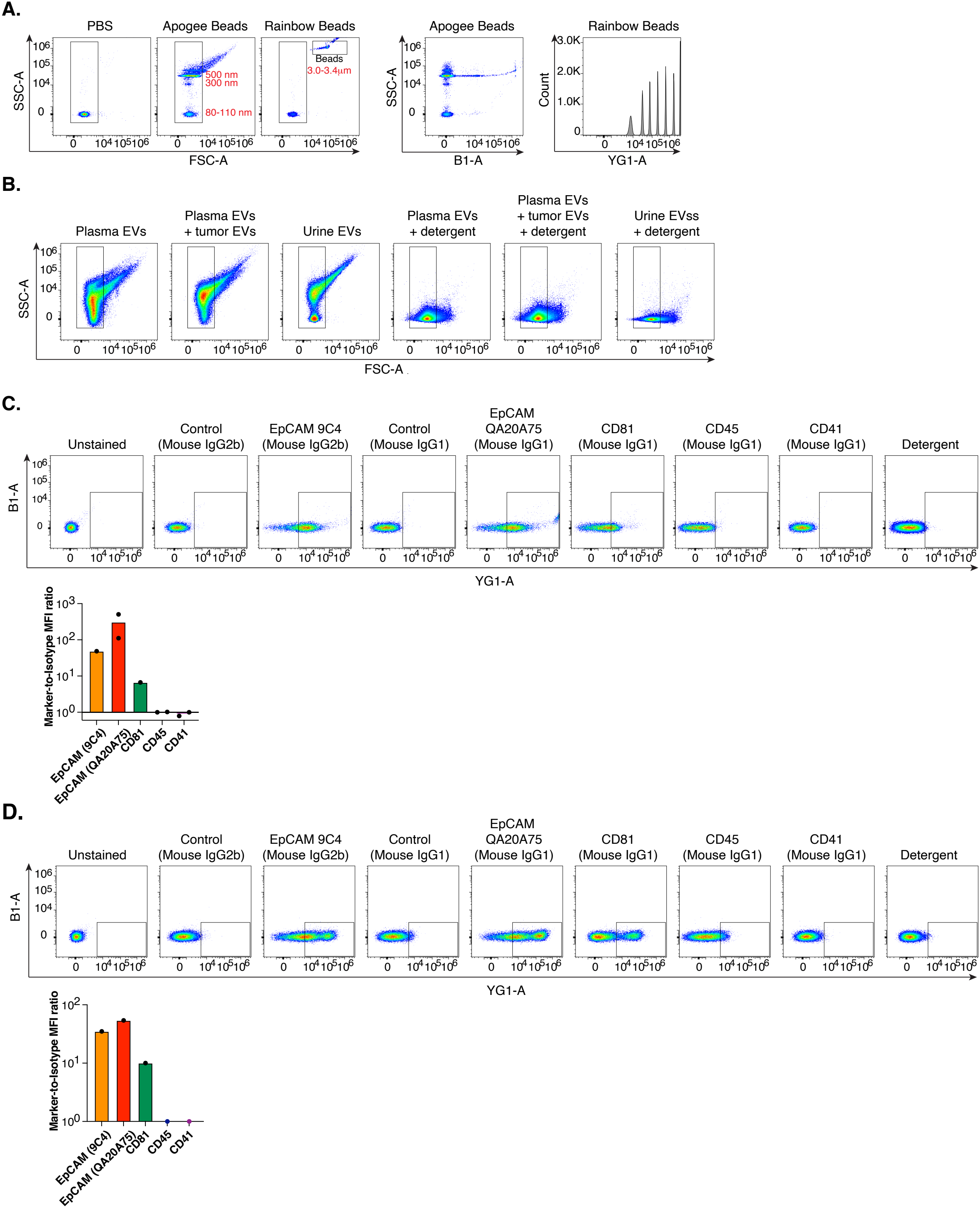
Characterization of nanoscale flow cytometry methodology. **(A)** Nanoscale flow cytometry instrument setup and reference-bead analysis. Apogee reference beads with manufacturer-specified diameters of 80/110 nm and 500 nm were used as operational size references to define the 80–500-nm analysis region in forward scatter (FSC-A) and side scatter (SSC-A) and to assess detection in the B1-A channel. Rainbow fluorescent beads were used to assess fluorescence detection in the YG1-A channel. PBS was analyzed to assess buffer and instrument background. FSC-A, forward-scatter area; SSC-A, side-scatter area; B1-A, blue-laser fluorescence channel; YG1-A, yellow-green-laser fluorescence channel. **(B)** Representative scatter distributions of plasma EV-enriched preparations, plasma supplemented with tumor EV-enriched preparations, and urine EV-enriched preparations, with or without detergent treatment as indicated. Boxes indicate the operational 80–500-nm analysis region defined in (**A**) using Apogee reference beads. **(C–D)** Nanoscale flow cytometry of EV-enriched preparations from LNCaP (**C**; n = 2 independent experiments) and H2009 (**D**; n = 1 experiment) cells stained with the indicated antibodies or matched isotype controls. Representative fluorescence distributions are shown above, and quantitative data are expressed as marker-to-isotype MFI ratios below. For LNCaP, bars indicate means and individual experiments are shown as points; H2009 data represent a single experiment. Gates are shown for visualization; quantitative analysis is defined in **A**. Detergent treatment was used to assess detergent-sensitive signal. MFI, mean fluorescence intensity.

**Supplementary Figure 1-3.**
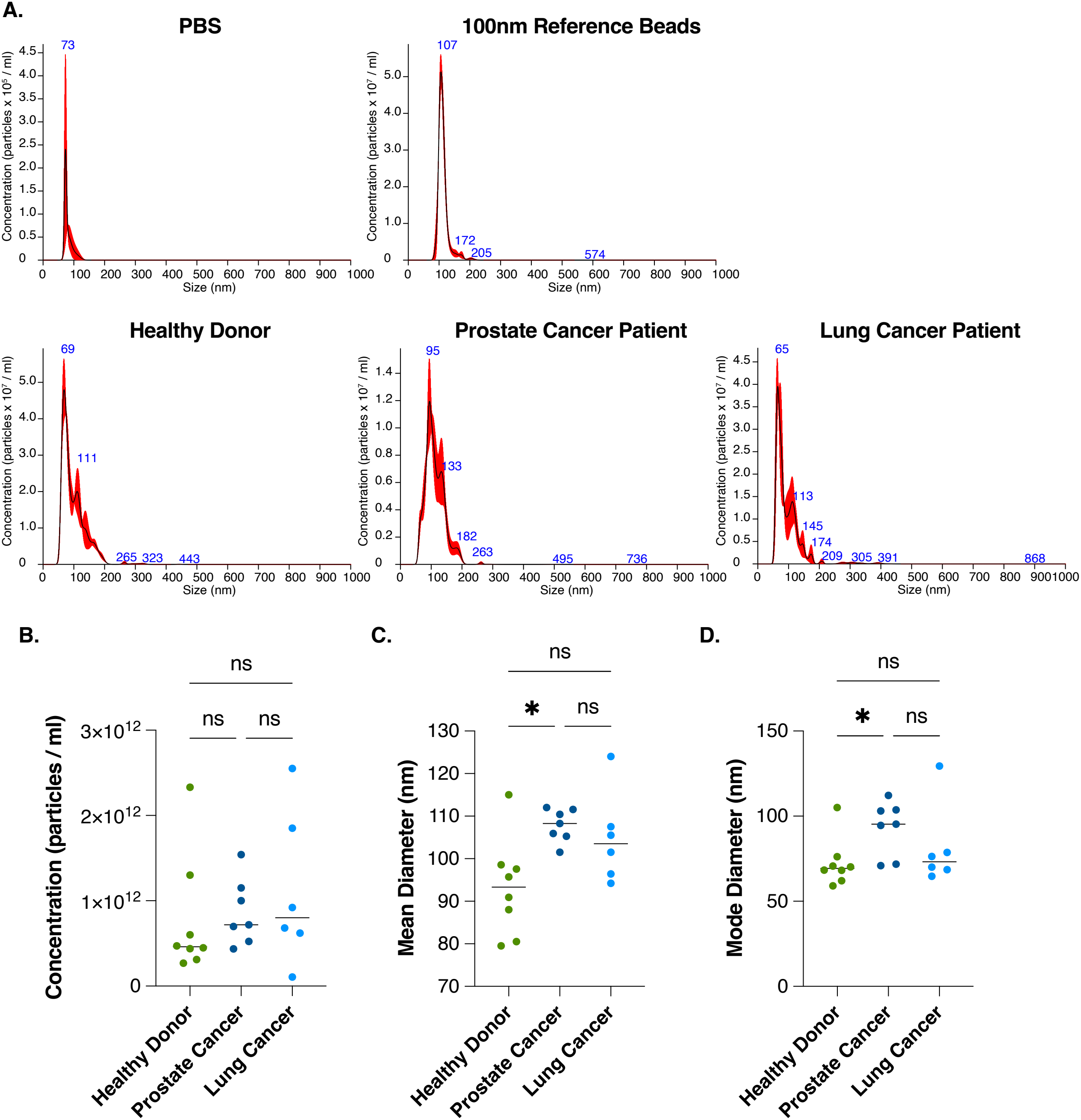
Nanoparticle tracking analysis of healthy donor and cancer patient plasma. **(A)** Representative nanoparticle tracking analysis of PBS, 100-nm reference beads, and plasma from a healthy donor, a patient with prostate cancer, and a patient with lung cancer. **(B–D)** Particle concentration (**B**), mean diameter (**C**), and mode diameter (**D**) in plasma from healthy donors (n = 8), patients with prostate cancer (n = 7), and patients with metastatic lung cancer (n = 6). Each point represents a biological sample; horizontal lines indicate medians. Statistics: Kruskal–Wallis test with Dunn’s multiple-comparisons test; ns, not significant; *P = 0.0224 (**C**) and *P = 0.0460 (**D**).

**Supplementary Figure 2-1.**
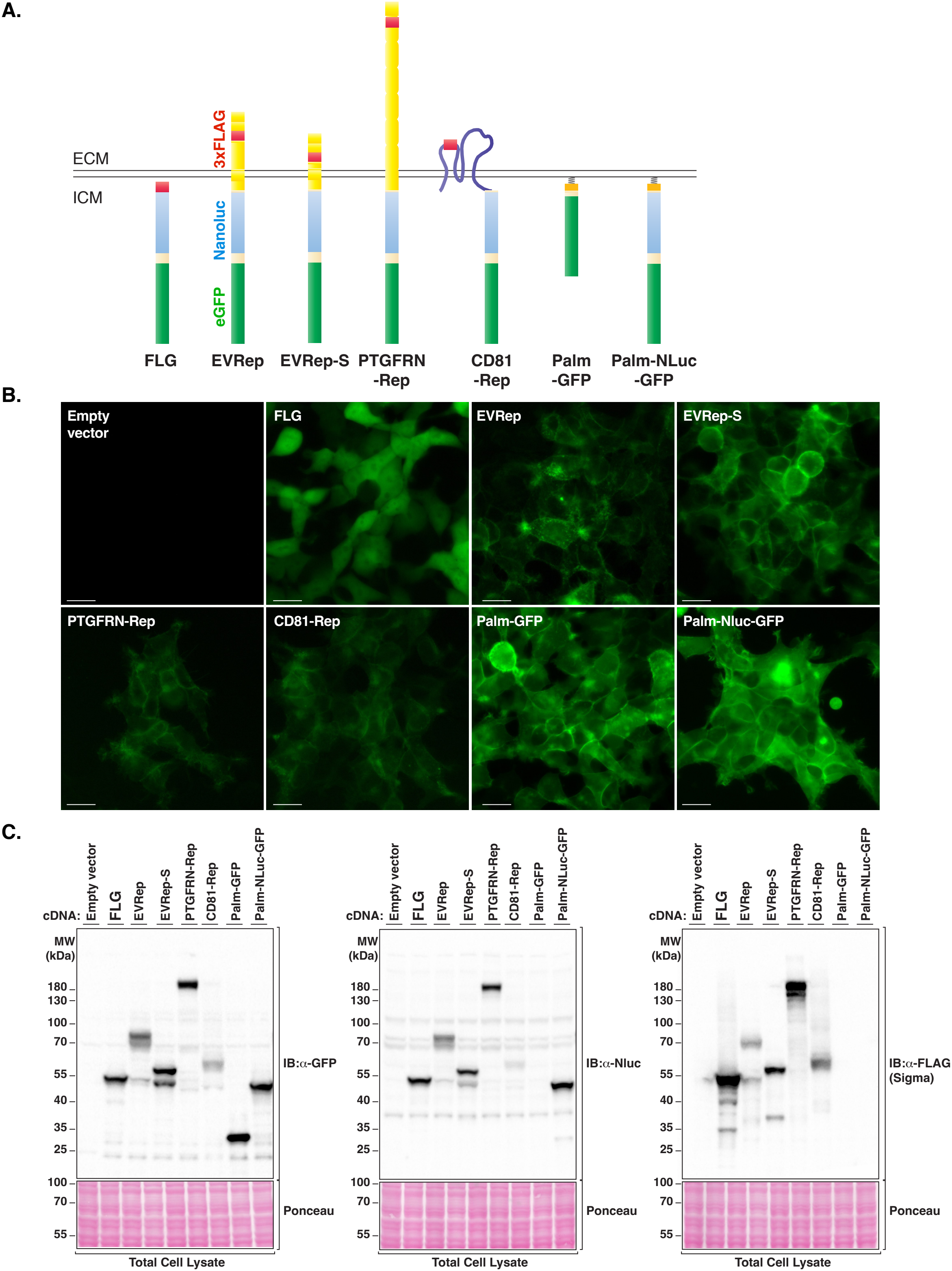
Comparison of EV reporter expression and subcellular localization. **(A)** Schematics of reporter constructs compared during EVRep optimization: FLG, EVRep, EVRep-S, PTGFRN-Rep, CD81-Rep, Palm-GFP, and Palm-NLuc-GFP. Full coding architectures, junctions, and linkers are provided in the Key Resources Table. **(B)** Representative epifluorescence microscopy images of live 293CT cells expressing the indicated reporters or empty vector. Images were acquired on an ECHO Revolve R4 microscope (Discover Echo). Scale bars, 100 μm. **(C)** Immunoblot analysis of total cell lysates from 293CT cells expressing the indicated reporters or empty vector. Blots were probed for GFP, NanoLuc, and FLAG. Ponceau staining shows total protein. MW, molecular weight.

**Supplementary Figure 2-2.**
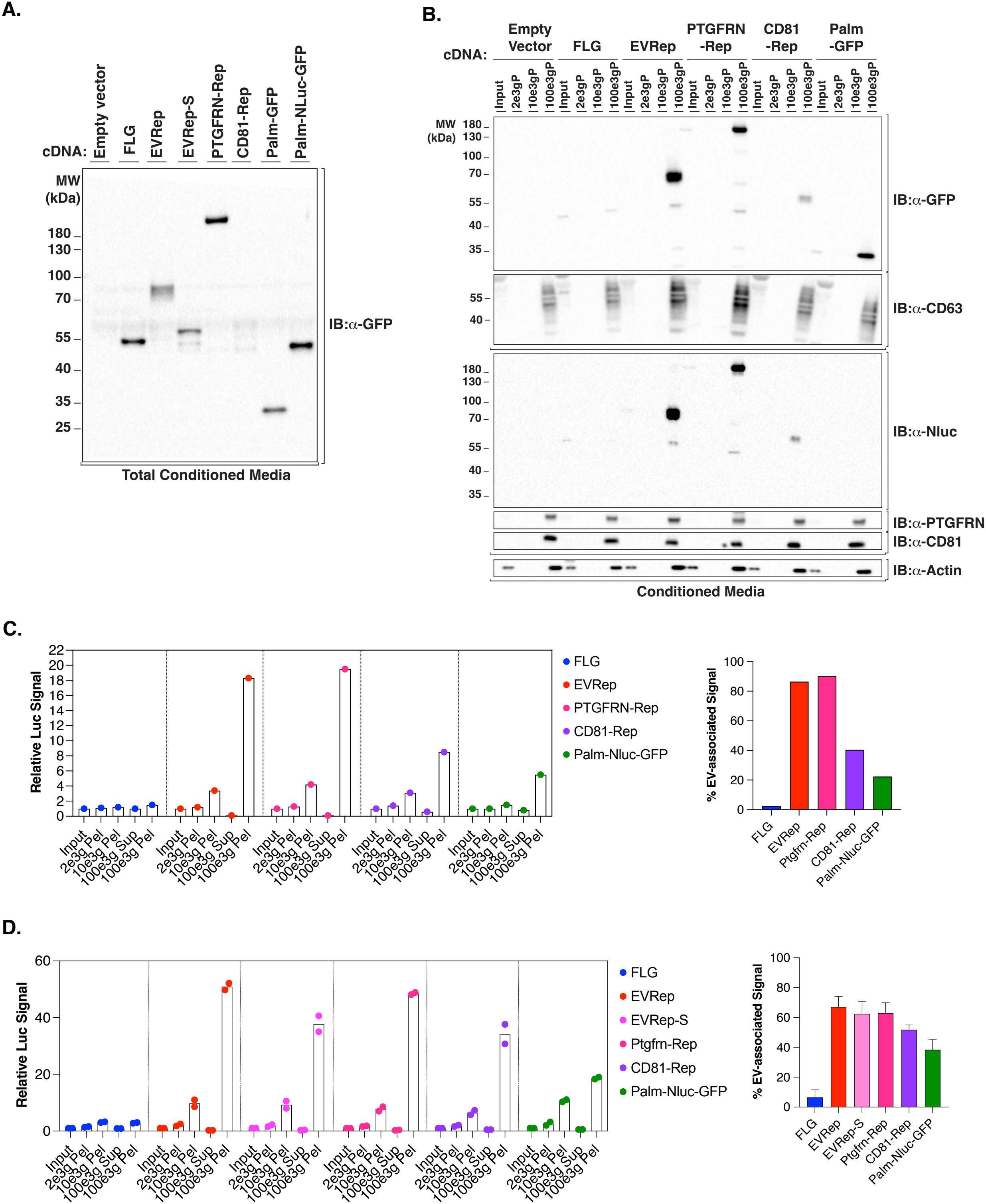
EVRep shows robust association with extracellular vesicle-enriched fractions. **(A)** Immunoblot analysis of total conditioned medium from 293CT cells expressing empty vector, FLG, EVRep, EVRep-S, PTGFRN-Rep, CD81-Rep, Palm-GFP, or Palm-NLuc-GFP. The blot was probed for GFP. MW, molecular weight. **(B)** Immunoblot analysis of conditioned-medium input and fractions from 293CT cells expressing empty vector, FLG, EVRep, PTGFRN-Rep, CD81-Rep, or Palm-GFP following sequential centrifugation at 2,000 × *g*, 10,000 × *g*, and 100,000 × *g*. Blots were probed for GFP, NanoLuc, and endogenous CD63, PTGFRN, CD81, and actin. P, pellet. **(C)** NanoLuc activity across conditioned-medium fractions from 293CT cells expressing FLG, EVRep, PTGFRN-Rep, CD81-Rep, or Palm-NLuc-GFP (n = 1 experiment). Left, reporter activity in each fraction normalized to input. Right, percentage of total reporter activity associated with EV-enriched fractions. Pel, pellet; Sup, supernatant. **(D)** NanoLuc activity across conditioned-medium fractions from MDA-MB-231 cells expressing FLG, EVRep, EVRep-S, PTGFRN-Rep, CD81-Rep, or Palm-NLuc-GFP. Left, reporter activity in each fraction normalized to input (n = 2 independent experiments). Right, percentage of total reporter activity associated with EV-enriched fractions (n = 3 independent experiments); data are mean ± SD.

**Supplementary Figure 2-3.**
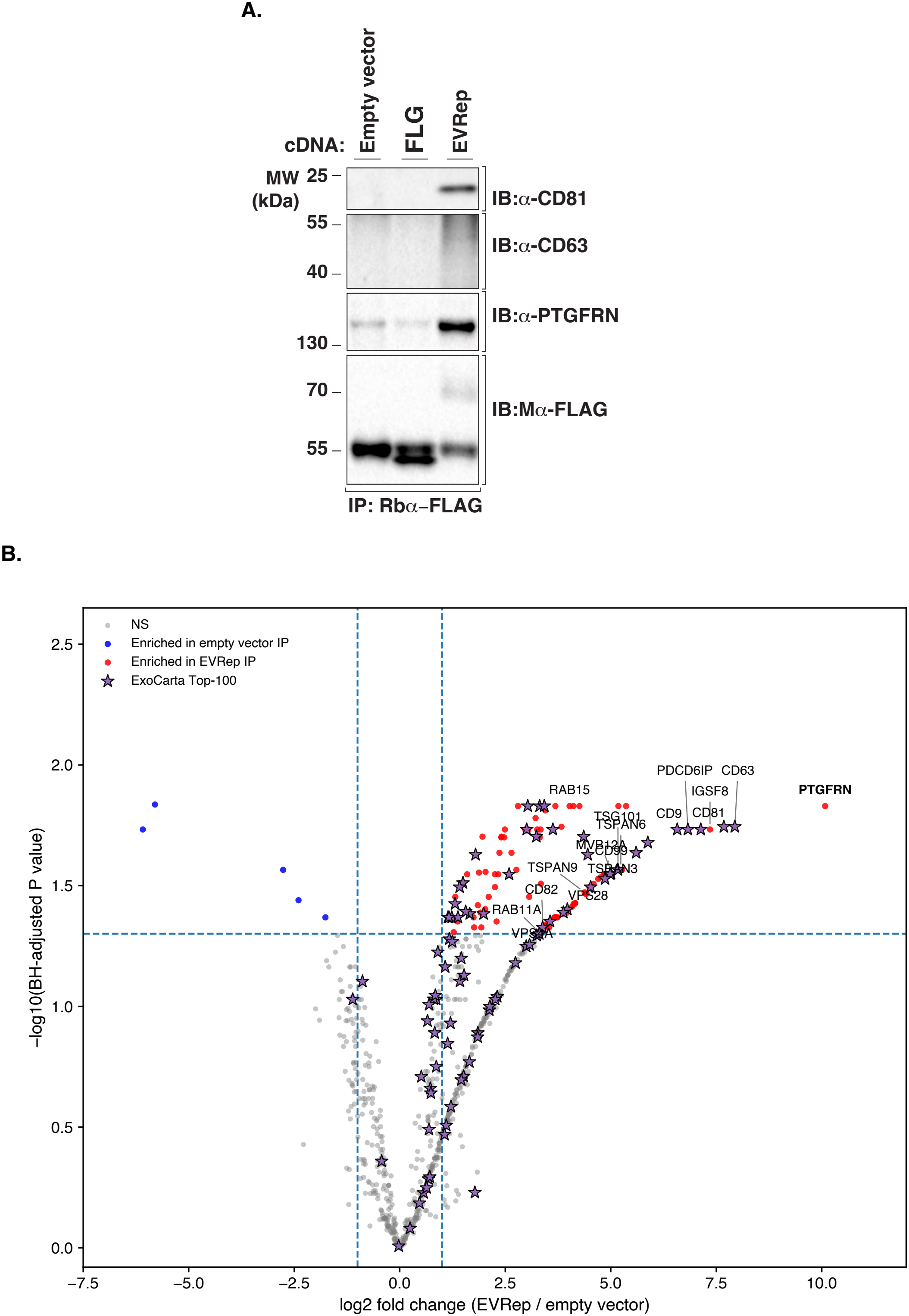
EVRep co-immunoprecipitates with EV-associated proteins. **(A)** Immunoblot analysis of anti-FLAG immunoprecipitates from conditioned medium of empty-vector-, FLG-, and EVRep-expressing 293CT cells. Blots were probed for FLAG and endogenous PTGFRN, CD63, and CD81. MW, molecular weight. **(B)** Proteomic analysis of anti-FLAG immunoprecipitates from conditioned medium of empty-vector- and EVRep-expressing 293CT cells (n = 3 independent cultures and immunoprecipitation preparations per group). Volcano plot shows proDA-estimated log₂ fold change in protein abundance (EVRep/empty vector) versus −log₁₀(Benjamini–Hochberg-adjusted P value). Positive and negative fold changes indicate enrichment in EVRep and empty-vector immunoprecipitates, respectively. Differential enrichment was assessed using two-sided Wald tests in proDA, which models abundance-dependent missingness without imputation. Dashed lines indicate thresholds of adjusted P = 0.05 and log₂ fold change = ±1. Proteins meeting adjusted P < 0.05 and |log₂ fold change| ≥ 1 are shown in red (EVRep-enriched) or blue (empty-vector-enriched); remaining proteins are shown in gray. Selected EV-associated proteins are labeled, and ExoCarta Top-100 proteins are marked with stars.

**Supplementary Figure 2-4.**
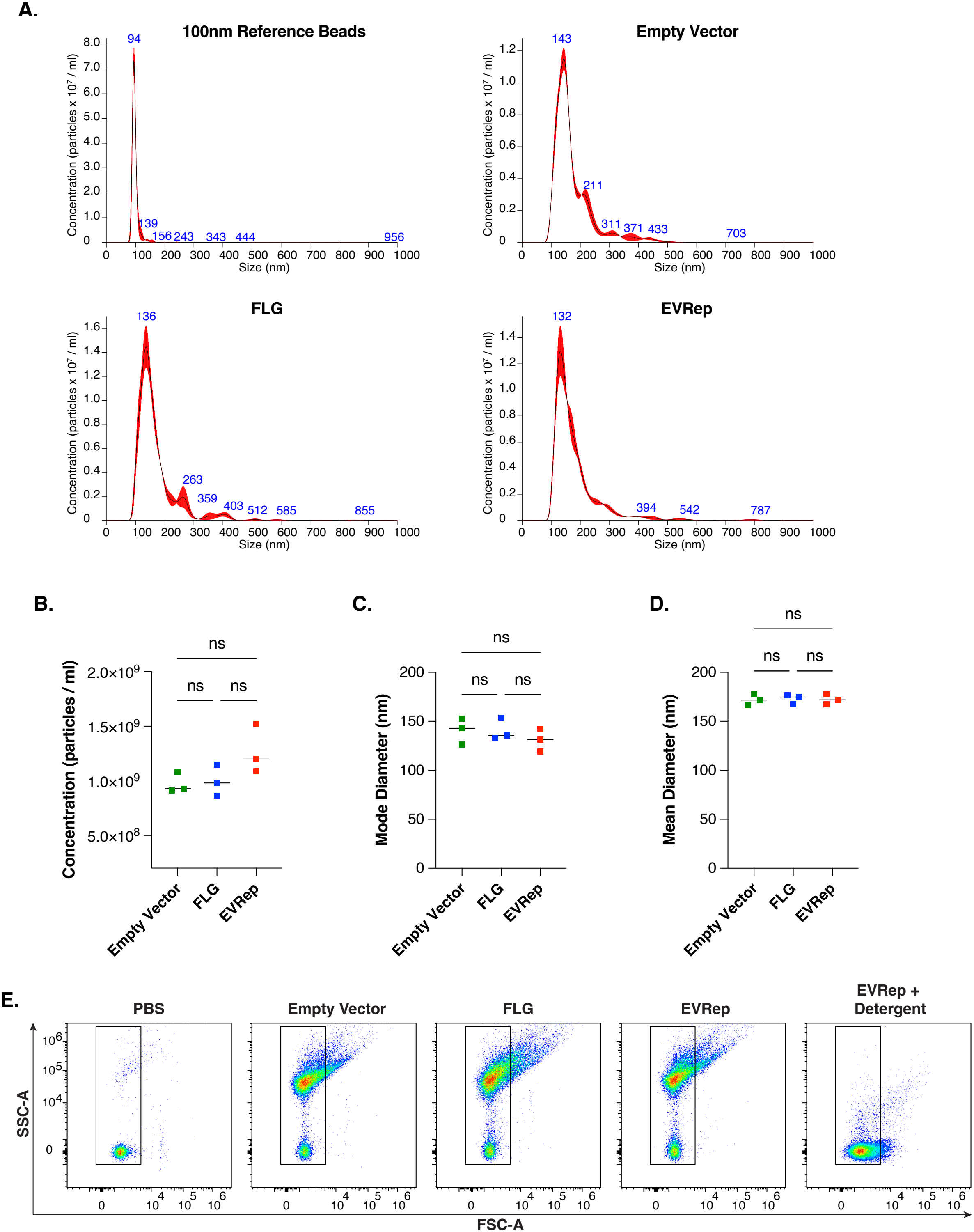
Reporter expression does not alter extracellular particle concentration or size. **(A)** Representative nanoparticle tracking analysis of 100-nm reference beads and conditioned medium from empty-vector-, FLG-, and EVRep-expressing 293CT cells. **(B–D)** Nanoparticle concentration (**B**), mode diameter (**C**), and mean diameter (**D**) in conditioned medium from empty-vector-, FLG-, and EVRep-expressing 293CT cells (n = 3 independently prepared conditioned-medium samples per group). Each point represents an independent conditioned-medium sample; horizontal lines indicate means. Statistics: ordinary one-way ANOVA with Tukey’s multiple-comparisons test; ns, not significant. **(E)** Representative nanoscale flow cytometry of EV-enriched preparations from empty-vector-, FLG-, and EVRep-expressing 293CT cells. EVRep samples treated with detergent are shown as a control. Boxes indicate the operational 80–500-nm analysis region.

**Supplementary Figure 2-5.**
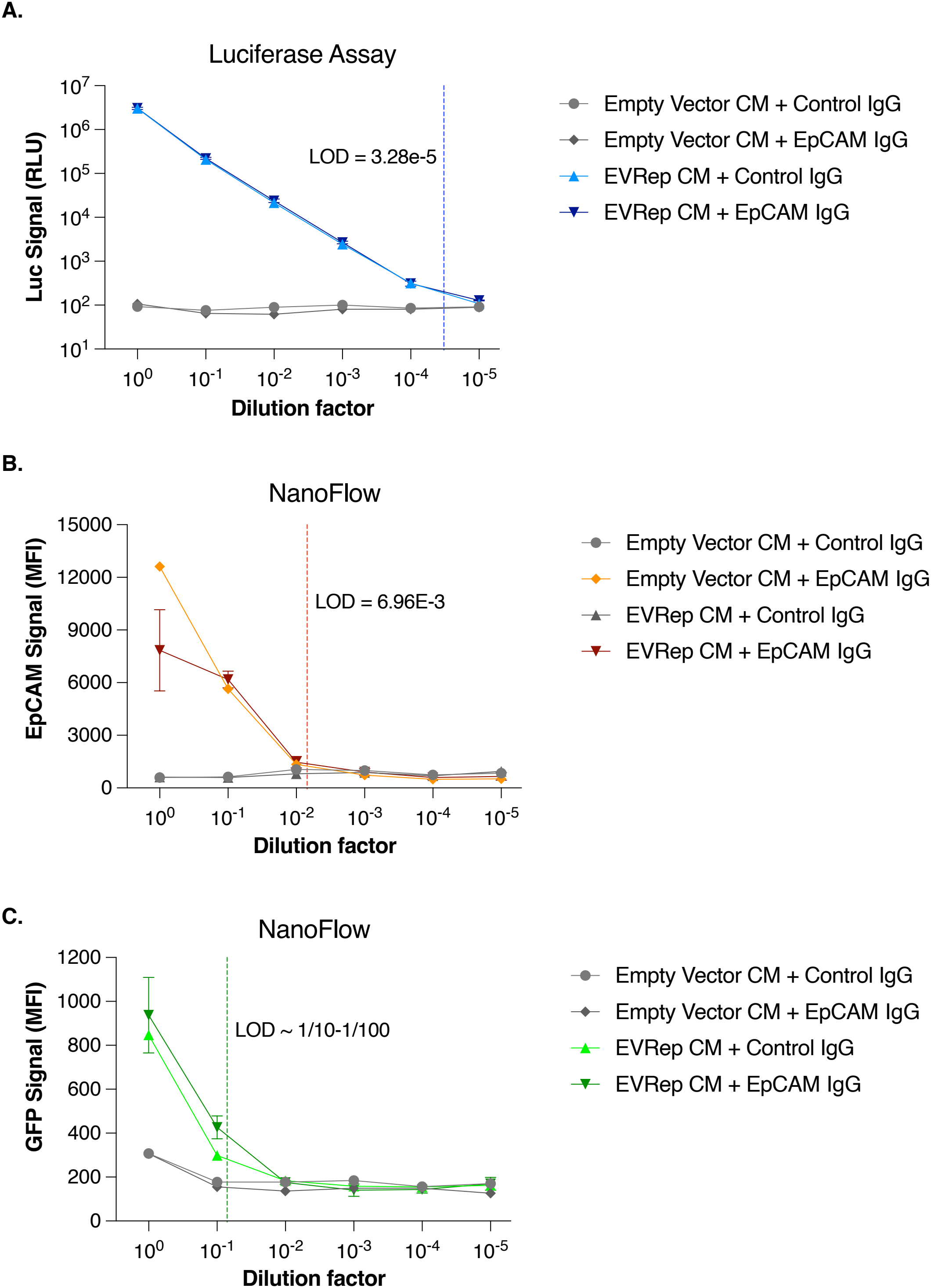
EVRep enables highly sensitive detection of extracellular vesicle-associated reporter signal. **(A–C)** Conditioned medium (CM) from empty-vector- or EVRep-expressing H2009 cells was serially diluted in human serum solution, stained with EpCAM or matched control IgG, and subjected to ultracentrifugation. EVRep CM stained with EpCAM was analyzed in n = 3 independent dilution series; empty-vector CM stained with EpCAM and EVRep CM stained with control IgG were each analyzed in n = 1 dilution series. EV-enriched pellets were analyzed for NanoLuc activity and by nanoscale flow cytometry. NanoLuc activity (**A**), EpCAM-associated fluorescence (**B**), and EVRep-associated GFP fluorescence (**C**) are shown across the dilution series. For EVRep CM stained with EpCAM, data are mean ± SEM. Dashed lines indicate assay limits of detection. MFI, mean fluorescence intensity; RLU, relative light units.

**Supplementary Figure 3-1.**
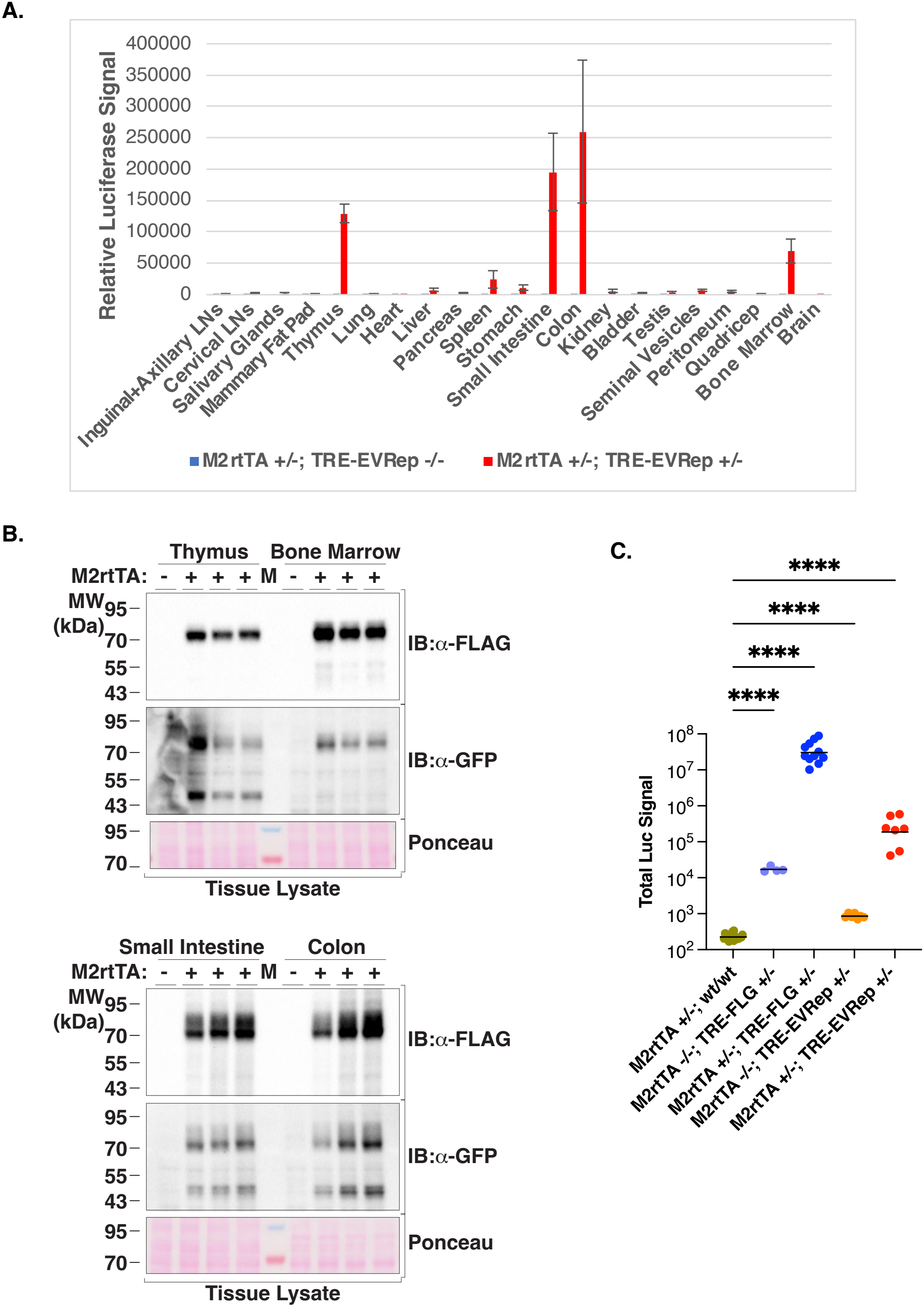
M2rtTA drives systemic reporter expression following doxycycline treatment. **(A)** NanoLuc activity across the indicated tissue lysates from M2rtTA-positive; TRE-EVRep-negative (n = 1) and M2rtTA-positive; TRE-EVRep-positive (n = 3) mice following 7 days of doxycycline treatment. Signal was normalized to protein concentration. TRE-EVRep-positive data are shown as mean ± SD. **(B)** Immunoblot analysis of thymus, bone marrow, small-intestine, and colon lysates from M2rtTA-negative (n = 1) and -positive (n = 3) TRE-EVRep mice. Blots were probed for FLAG and GFP. Ponceau staining shows total protein. MW, molecular weight. **(C)** Total NanoLuc signal in serum from M2rtTA +/−; wt/wt (n = 18), M2rtTA −/−; TRE-FLG +/− (n = 4), M2rtTA +/−; TRE-FLG +/− (n = 11), M2rtTA −/−; TRE-EVRep +/− (n = 7), and M2rtTA +/−; TRE-EVRep +/− (n = 7) mice following doxycycline treatment. Individual mice are shown as points; horizontal lines indicate geometric means. Statistics: Welch’s ANOVA with Dunnett’s T3 multiple-comparisons test, assuming a lognormal distribution, with comparisons to M2rtTA +/−; wt/wt; ****P < 0.0001.

**Supplementary Figure 3-2.**
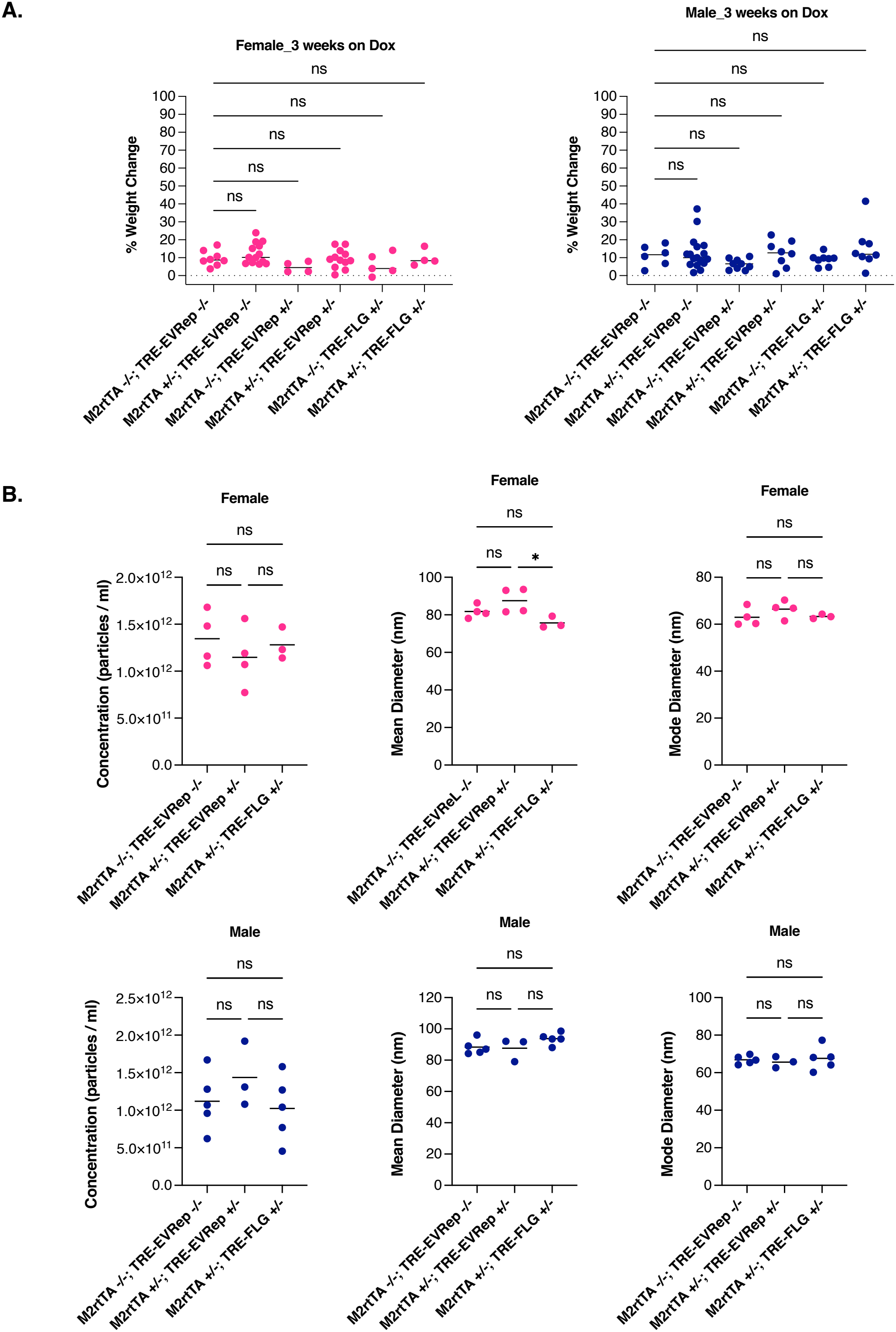
Reporter expression does not associate with deleterious effects. **(A)** Percent body-weight change in female and male mice of the indicated M2rtTA and TRE-EVRep or TRE-FLG genotypes following 3 weeks of doxycycline treatment. Female group sizes, from left to right, were n = 8, 13, 4, 12, 5, and 4; male group sizes were n = 6, 17, 9, 8, 8, and 8. Each point represents one mouse; horizontal lines indicate means. Females and males were analyzed separately by ordinary one-way ANOVA with Dunnett’s multiple-comparisons test versus M2rtTA −/−; TRE-EVRep −/−; ns, not significant. **(B)** Nanoparticle concentration, mean diameter, and mode diameter in serum from female and male mice of the indicated genotypes following 7 days of doxycycline treatment. Female group sizes, from left to right, were n = 4, 4, and 3; male group sizes were n = 5, 3, and 5. Each point represents one mouse; horizontal lines indicate means. Females and males were analyzed separately by ordinary one-way ANOVA with Tukey’s multiple-comparisons test; *P = 0.0291; ns, not significant.

**Supplementary Figure 3-3.**
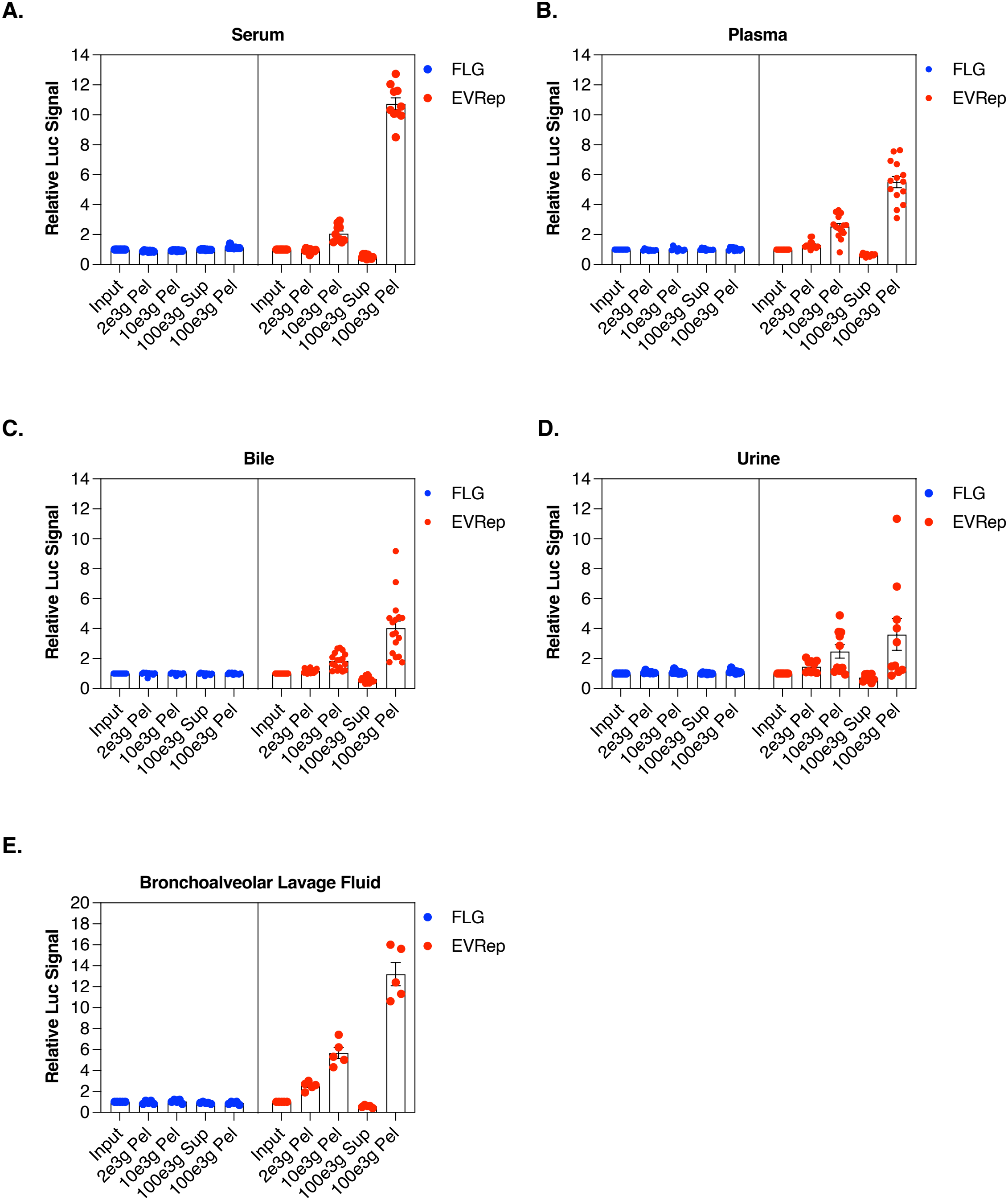
EVRep associates with extracellular vesicle-enriched fractions across physiological biofluids. **(A–E)** NanoLuc activity across sequential centrifugation fractions of serum (**A**; FLG, n = 9; EVRep, n = 10), plasma (**B**; FLG, n = 10; EVRep, n = 14), bile (**C**; FLG, n = 10; EVRep, n = 17), urine (**D**; FLG, n = 8; EVRep, n = 10), and bronchoalveolar lavage (BAL) fluid (**E**; FLG, n = 5; EVRep, n = 5) from systemic FLG- and EVRep-expressing mice following 7 days of doxycycline treatment. Biofluids were subjected to sequential centrifugation at 2,000 × *g*, 10,000 × *g*, and 100,000 × *g*. Reporter activity in each fraction was normalized to the corresponding input. Data are mean ± SEM; individual mice are shown as points. Pel, pellet; Sup, supernatant.

**Supplementary Figure 4-1.**
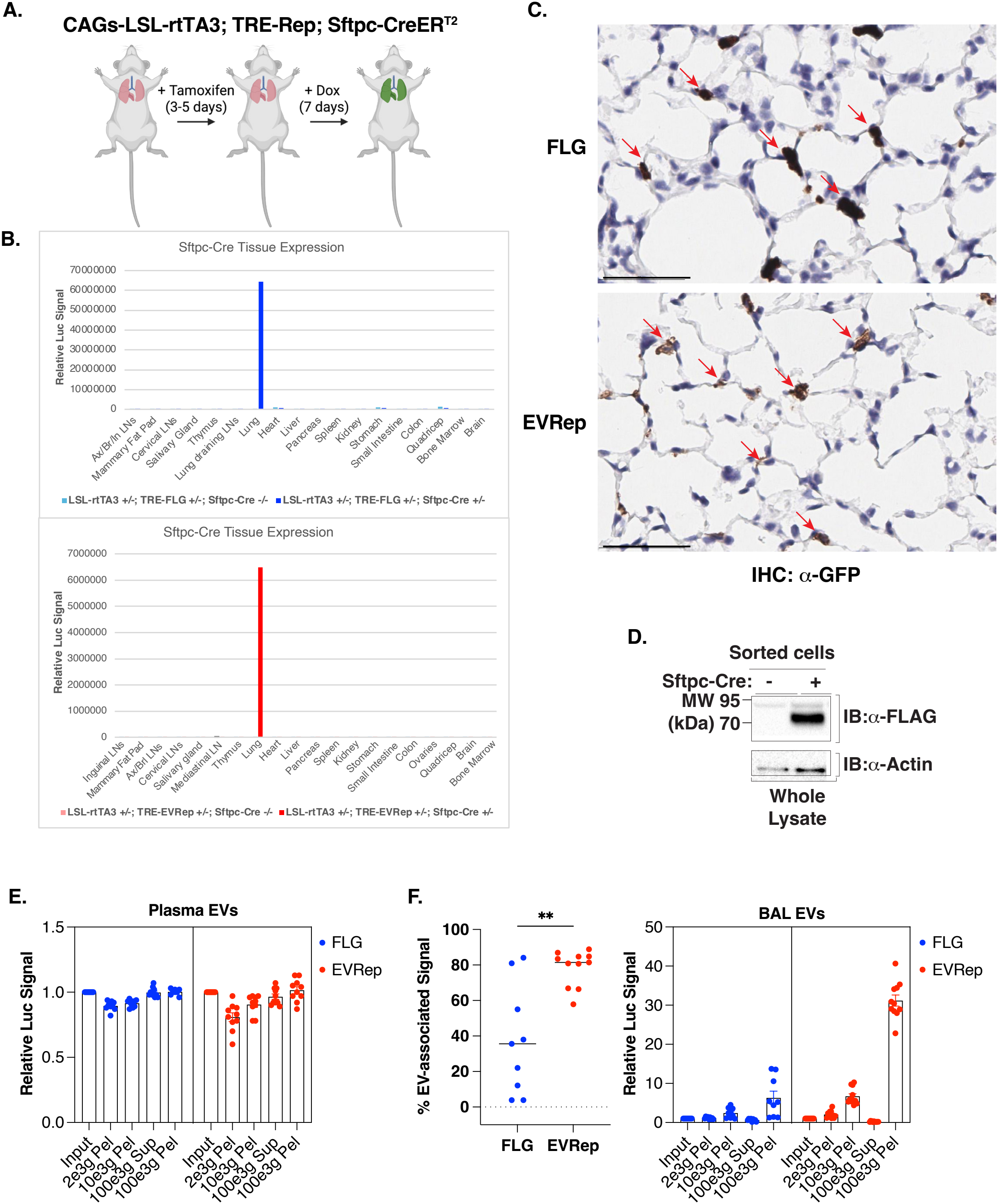
Sftpc-CreERT2 drives lung alveolar type II (AT2) cell-restricted reporter expression and EVRep-associated signal is enriched in BAL EV fractions. (A) Schematic of the CAGs-LSL-rtTA3; TRE-reporter; Sftpc-CreERT2 model and tamoxifen/doxycycline induction strategy. (B) NanoLuc activity across the indicated tissue lysates from Sftpc-CreERT2-negative and Sftpc-CreERT2-positive FLG (top) and EVRep (bottom) mice following reporter induction (n = 1/condition). Activity was normalized to protein concentration. Ax, axillary; Br, brachial; In, inguinal; LNs, lymph nodes. (C) Representative GFP immunohistochemistry of lungs from FLG- and EVRep-expressing Sftpc-CreERT2 mice. Arrows indicate GFP-positive cells. Scale bars, 50 μm. (D) Immunoblot of GFP-positive cells sorted from EVRep-expressing lungs. Blots were probed for FLAG and actin. (E) NanoLuc activity across plasma fractions from FLG- and EVRep-expressing Sftpc-CreERT2 mice (n = 10/group). Activity was normalized to input and is shown as mean ± SEM. Pel, pellet; Sup, supernatant. (F) EV-associated reporter signal (left) and NanoLuc activity across BAL fluid fractions (right) from FLG (n = 9) and EVRep (n = 11) Sftpc-CreERT2 mice. Fraction-associated activity was normalized to input and is shown as mean ± SEM. Left, horizontal lines indicate medians. Statistics: Welch’s t test; **P = 0.0035. Pel, pellet; Sup, supernatant.

**Supplementary Figure 4-2.**
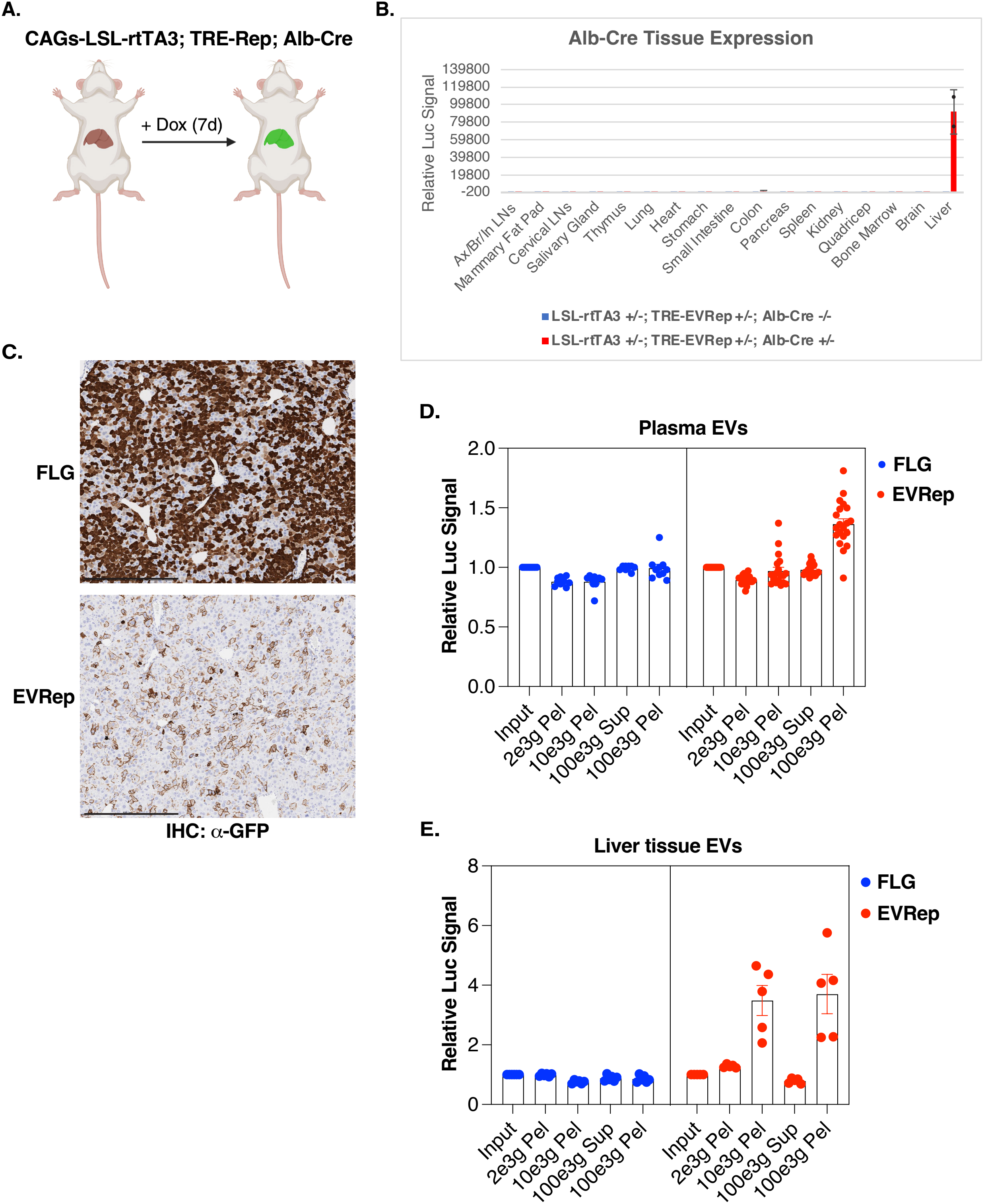
Alb-Cre drives robust reporter expression in hepatocytes and local EVRep-associated vesicles are detected. **(A)** Schematic of the CAGs-LSL-rtTA3; TRE-reporter; Alb-Cre model and doxycycline induction strategy. **(B)** NanoLuc activity across the indicated tissue lysates from Alb-Cre-negative and Alb-Cre-positive EVRep mice (n = 2/condition). Activity was normalized to protein concentration and is shown as mean ± SD; individual mice are shown. Ax, axillary; Br, brachial; In, inguinal; LNs, lymph nodes. **(C)** Representative GFP immunohistochemistry of liver from FLG- and EVRep-expressing Alb-Cre mice. Scale bars, 500 μm. **(D–E)** NanoLuc activity across plasma (**D**; FLG, n = 10; EVRep, n = 20) and liver-tissue (**E**; FLG, n = 6; EVRep, n = 5) fractions from FLG- and EVRep-expressing Alb-Cre mice. Activity was normalized to input and is shown as mean ± SEM. Pel, pellet; Sup, supernatant.

**Supplementary Figure 4-3.**
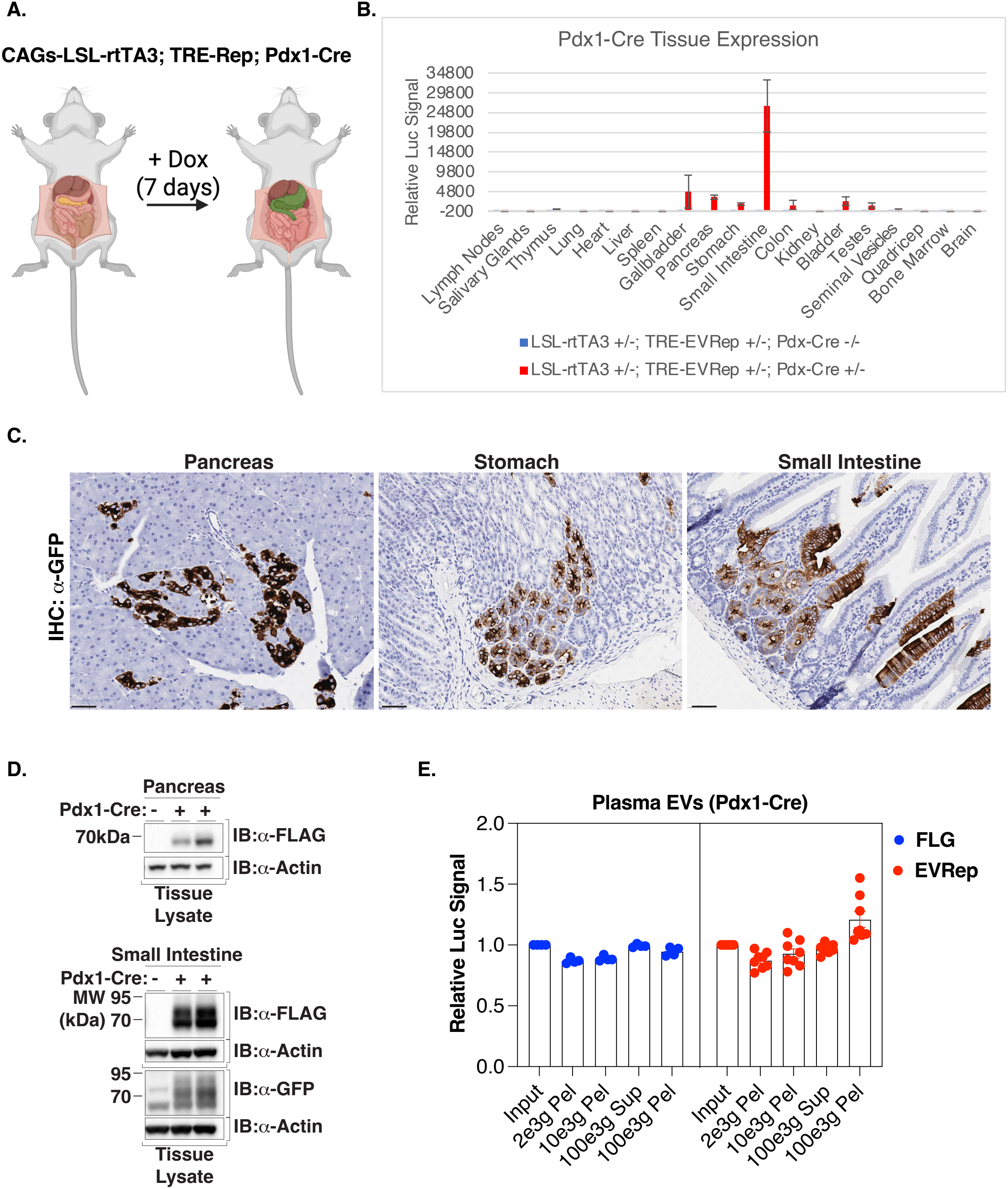
Pdx1-Cre drives robust EVRep expression in the digestive system. **(A)** Schematic of the CAGs-LSL-rtTA3; TRE-reporter; Pdx1-Cre model and doxycycline induction strategy. **(B)** NanoLuc activity across the indicated tissue lysates from Pdx1-Cre-negative (n = 1) and Pdx1-Cre-positive (n = 3) reporter mice. Activity was normalized to protein concentration. Pdx1-Cre-positive data are shown as mean ± SD; the Pdx1-Cre-negative value represents a single mouse. **(C)** Representative GFP immunohistochemistry of pancreas, stomach, and small intestine from Pdx1-Cre reporter mice. Scale bars, 100 μm. **(D)** Immunoblot of pancreas and small-intestine lysates from Pdx1-Cre reporter mice. Pancreas lysates were probed for FLAG and actin; small-intestine lysates were probed for FLAG, GFP, and actin. MW, molecular weight. **(E)** NanoLuc activity across plasma fractions from FLG- and EVRep-expressing Pdx1-Cre mice (FLG, n = 4; EVRep, n = 8). Activity was normalized to input and is shown as mean ± SEM. Pel, pellet; Sup, supernatant.

**Supplementary Figure 4-4.**
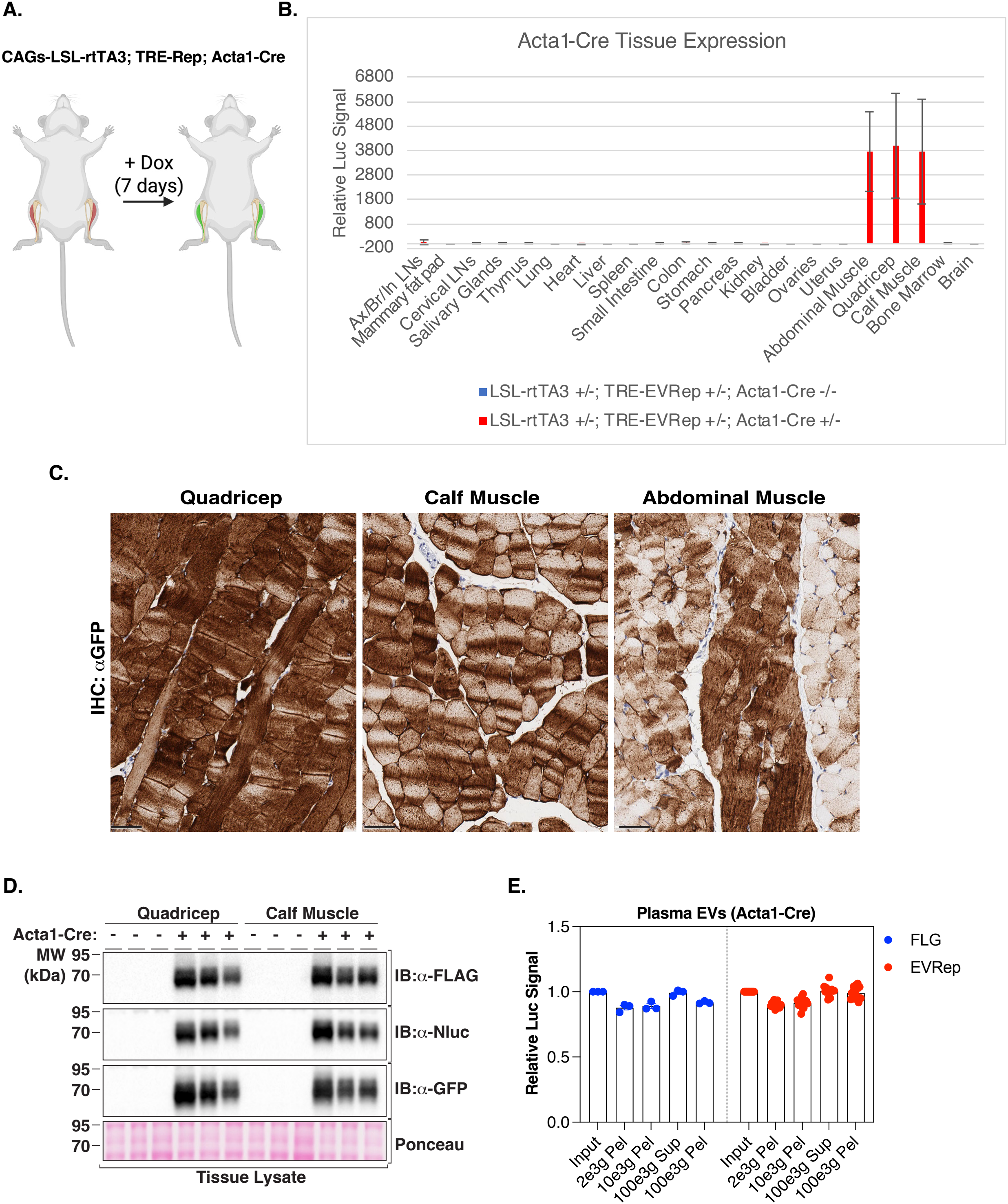
Acta1-Cre drives robust EVRep expression in skeletal muscle. **(A)** Schematic of the CAGs-LSL-rtTA3; TRE-reporter; Acta1-Cre model and doxycycline induction strategy. **(B)** NanoLuc activity across the indicated tissue lysates from Acta1-Cre-negative and -positive EVRep mice (n = 3/group). Activity was normalized to protein concentration and is shown as mean ± SD. Ax, axillary; Br, brachial; In, inguinal; LNs, lymph nodes. **(C)** Representative GFP immunohistochemistry of quadriceps, calf muscle, and abdominal muscle from Acta1-Cre reporter mice. Scale bars, 100 μm. **(D)** Immunoblot of quadriceps and calf-muscle lysates from Acta1-Cre-negative and -positive EVRep mice, probed for FLAG, NanoLuc, and GFP. Ponceau staining shows total protein. MW, molecular weight. **(E)** NanoLuc activity across plasma fractions from FLG- and EVRep-expressing Acta1-Cre mice (FLG, n = 3; EVRep, n = 14). Activity was normalized to input and is shown as mean ± SEM. Pel, pellet; Sup, supernatant.

**Supplementary Figure 4-5.**
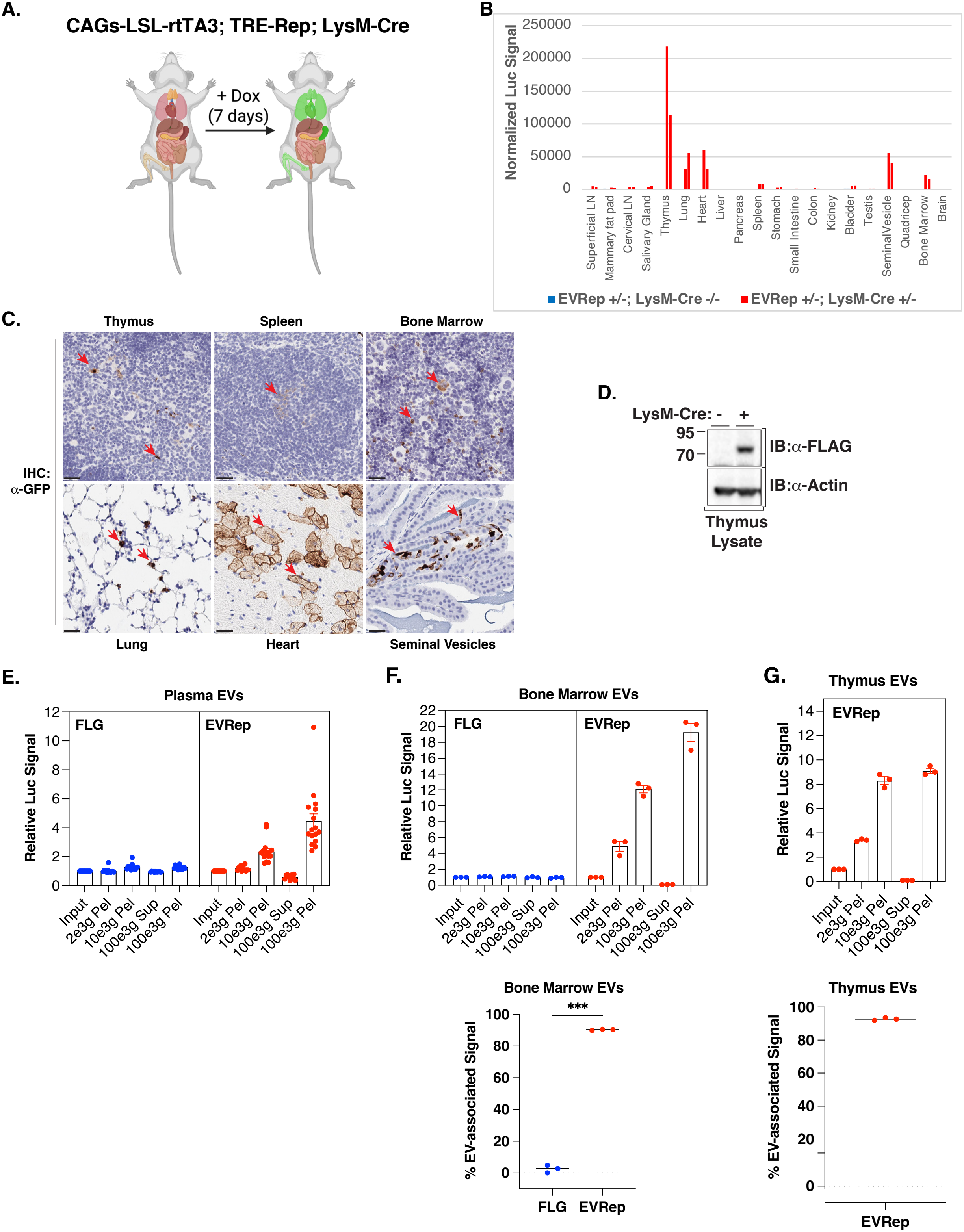
LysM-Cre drives reporter expression in hematopoietic and non-hematopoietic tissues. **(A)** Schematic of the CAGs-LSL-rtTA3; TRE-reporter; LysM-Cre model and doxycycline induction strategy. **(B)** NanoLuc activity across the indicated tissue lysates from LysM-Cre-negative and -positive EVRep mice (n = 2/condition). Activity was normalized to protein concentration; individual mice are shown. LN, lymph node. **(C)** Representative GFP immunohistochemistry of thymus, spleen, bone marrow, lung, heart, and seminal vesicles from LysM-Cre EVRep mice. Arrows indicate GFP-positive cells. Scale bars, 50 μm. **(D)** Immunoblot of thymus lysates from LysM-Cre-negative and -positive EVRep mice, probed for FLAG and actin. MW, molecular weight. **(E)** NanoLuc activity across plasma fractions from FLG- and EVRep-expressing LysM-Cre mice (FLG, n = 13; EVRep, n = 16). Activity was normalized to input and is shown as mean ± SEM. Pel, pellet; Sup, supernatant. **(F–G)** NanoLuc activity across bone marrow (**F**) and thymus (**G**) fractions (top) and EV-associated reporter signal (bottom) from LysM-Cre mice. Bone marrow analyses included FLG and EVRep mice (**F**; n = 3/group), whereas thymus analyses included EVRep mice (**G**; n = 3). Fraction-associated activity was normalized to input and is shown as mean ± SEM. Bottom, horizontal lines indicate medians. Statistics for bone marrow EV-associated reporter signal: Welch’s t test; ***P = 0.0002. Pel, pellet; Sup, supernatant.

**Supplementary Figure 4-6.**
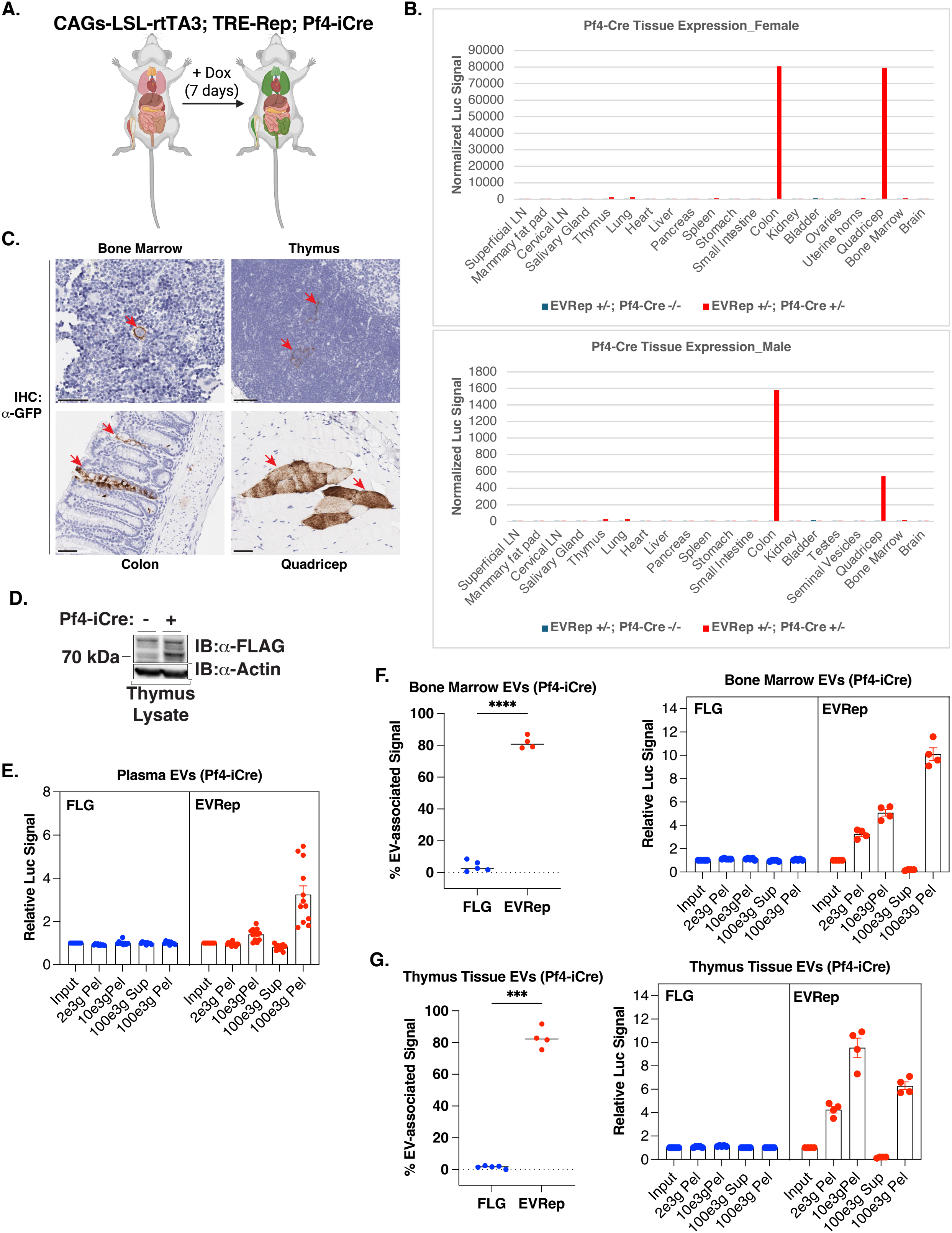
Pf4-iCre drives reporter expression in hematopoietic and non-hematopoietic tissues. **(A)** Schematic of the CAGs-LSL-rtTA3; TRE-reporter; Pf4-iCre model and doxycycline induction strategy. **(B)** NanoLuc activity across the indicated tissue lysates from female (top) and male (bottom) Pf4-iCre-negative and -positive EVRep mice (n = 1/condition). Activity was normalized to protein concentration. LN, lymph node. **(C)** Representative GFP immunohistochemistry of bone marrow, thymus, colon, and quadriceps from Pf4-iCre EVRep mice. Arrows indicate GFP-positive cells. Scale bars, 100 μm. **(D)** Immunoblot of thymus lysates from Pf4-iCre-negative and -positive EVRep mice, probed for FLAG and actin. **(E)** NanoLuc activity across plasma fractions from FLG- and EVRep-expressing Pf4-iCre mice (FLG, n = 9; EVRep, n = 12). Activity was normalized to input and is shown as mean ± SEM. Pel, pellet; Sup, supernatant. **(F–G)** EV-associated reporter signal (left) and NanoLuc activity across bone marrow (**F**) and thymus (**G**) fractions (right) from FLG- and EVRep-expressing Pf4-iCre mice (FLG, n = 5; EVRep, n = 4). Fraction-associated activity was normalized to input and is shown as mean ± SEM. Left, horizontal lines indicate medians. Statistics: Welch’s t tests; (**F**) ****P < 0.0001; (**G**) ***P = 0.00013. Pel, pellet; Sup, supernatant.

**Supplementary Figure 4-7.**
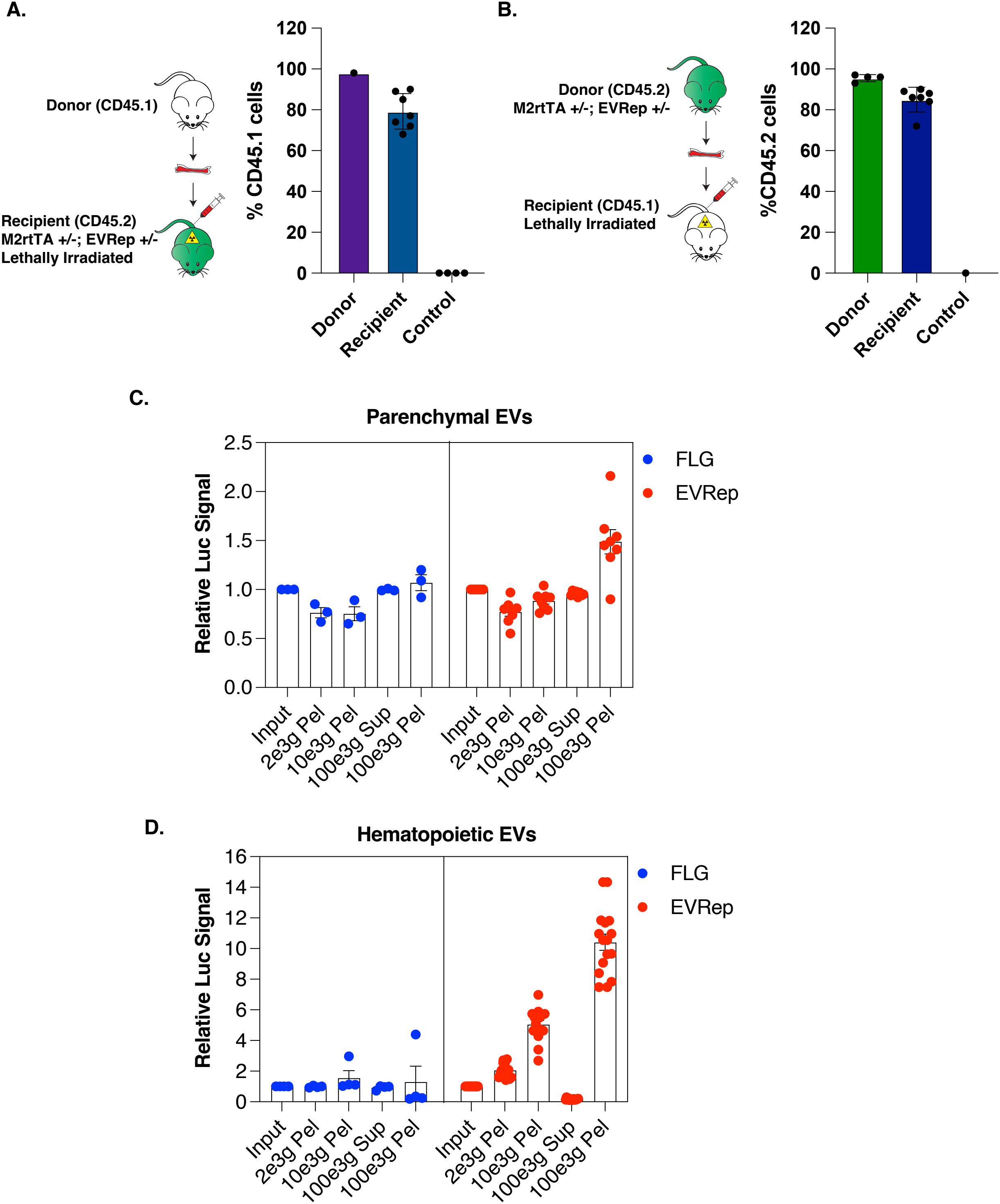
Circulating EV-associated reporter signal is strongly enriched when EVRep expression is restricted to hematopoietic cells. **(A–B)** Reciprocal bone marrow chimeras restricting reporter expression to radioresistant recipient tissues (**A**) or donor-derived hematopoietic cells (**B**). Donor chimerism was assessed in peripheral blood 43 days after transplantation. In **(A)**, CD45.2 EVRep recipients received CD45.1 bone marrow, and CD45.1+ cells were quantified (donor, n = 1; chimera, n = 7; control, n = 4). In **(B)**, CD45.1 recipients received CD45.2 EVRep bone marrow, and CD45.2+ cells were quantified (donor, n = 4; chimera, n = 7; control, n = 1). Controls were nonirradiated, nontransplanted recipient-matched mice. **(C–D)** NanoLuc activity across plasma fractions from reciprocal bone marrow chimeras with reporter expression restricted to radioresistant recipient tissues (**C**; FLG, n = 3; EVRep, n = 8) or donor-derived hematopoietic cells (**D**; FLG, n = 4; EVRep, n = 16). Activity was normalized to input and is shown as mean ± SEM. Pel, pellet; Sup, supernatant.

**Supplementary Figure 5-1.**
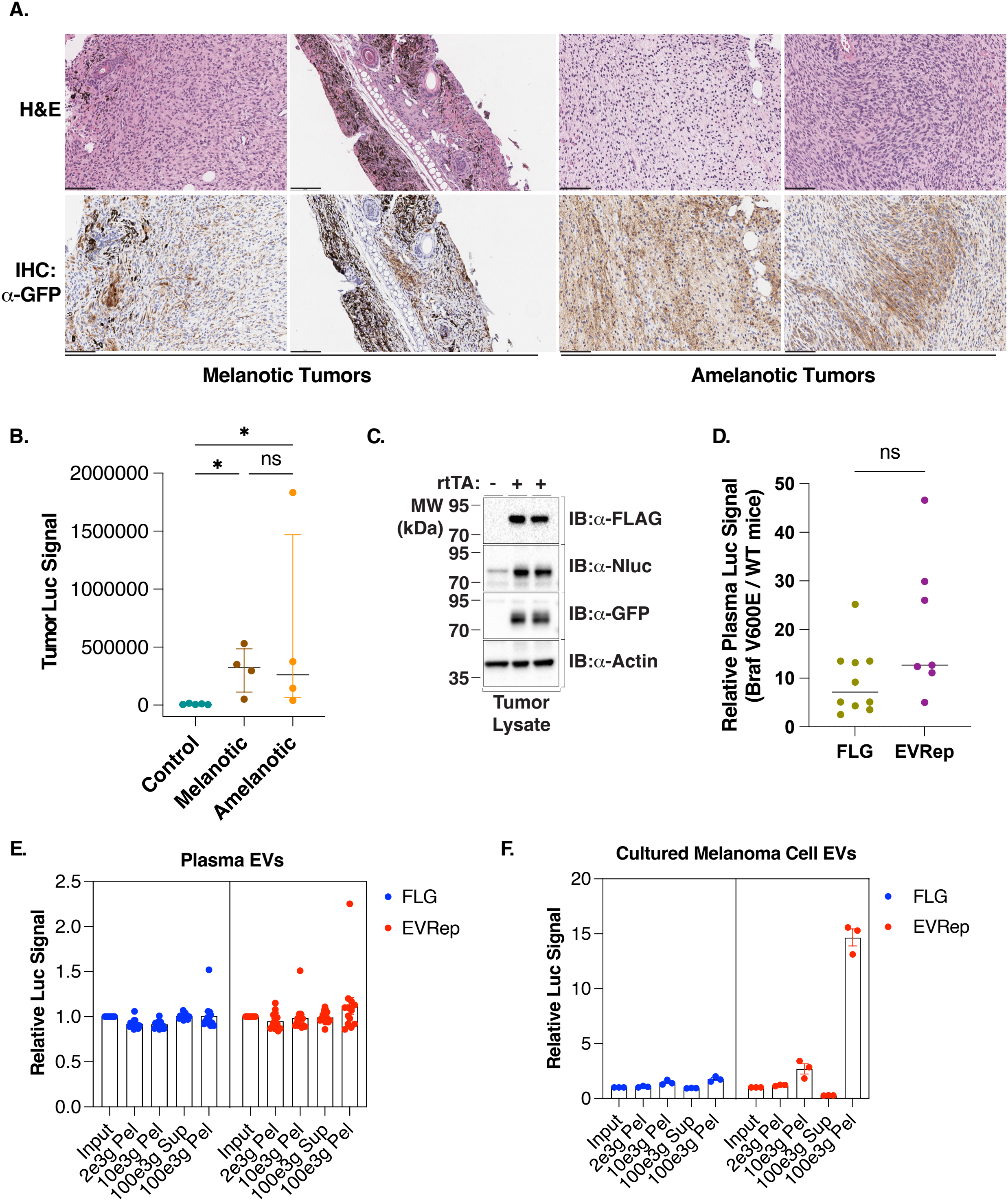
Characterization of EVRep expression and EV association in the melanoma model. **(A)** Representative H&E and GFP immunohistochemistry of melanotic and amelanotic tumors from the Braf^V600E^;Pten-deficient melanoma model. Scale bars, 100 μm. **(B)** NanoLuc activity in tumor lysates from Braf^V600E^;Pten-deficient mice with EVRep-negative control tumors (n = 5) or EVRep-positive melanotic (n = 4) and amelanotic (n = 4) tumors. Data are median with interquartile range. Statistics: Kruskal–Wallis test with Dunn’s multiple-comparisons test; *P = 0.0385; ns, not significant. **(C)** Immunoblot of tumor lysates from rtTA-negative and rtTA-positive EVRep Braf^V600E^;Pten-deficient melanoma-bearing mice, probed for FLAG, NanoLuc, GFP, and actin. MW, molecular weight. **(D)** Relative plasma NanoLuc signal in FLG (n = 10) and EVRep (n = 7) Braf^V600E^;Pten-deficient melanoma-bearing mice, normalized to Braf^WT^; Pten-deficient controls. Horizontal lines indicate medians. Statistics: Welch’s t test; ns, not significant. **(E)** NanoLuc activity across plasma fractions from FLG- and EVRep-expressing Braf^V600E^;Pten-deficient melanoma-bearing mice (n = 14/group). Activity was normalized to input and is shown as mean ± SEM. Pel, pellet; Sup, supernatant. **(F)** NanoLuc activity across conditioned-medium fractions from FLG- and EVRep-expressing melanoma cell lines (FLG, n = 3; EVRep, n = 3). Activity was normalized to input and is shown as mean ± SEM. Pel, pellet; Sup, supernatant.

**Supplementary Figure 5-2.**
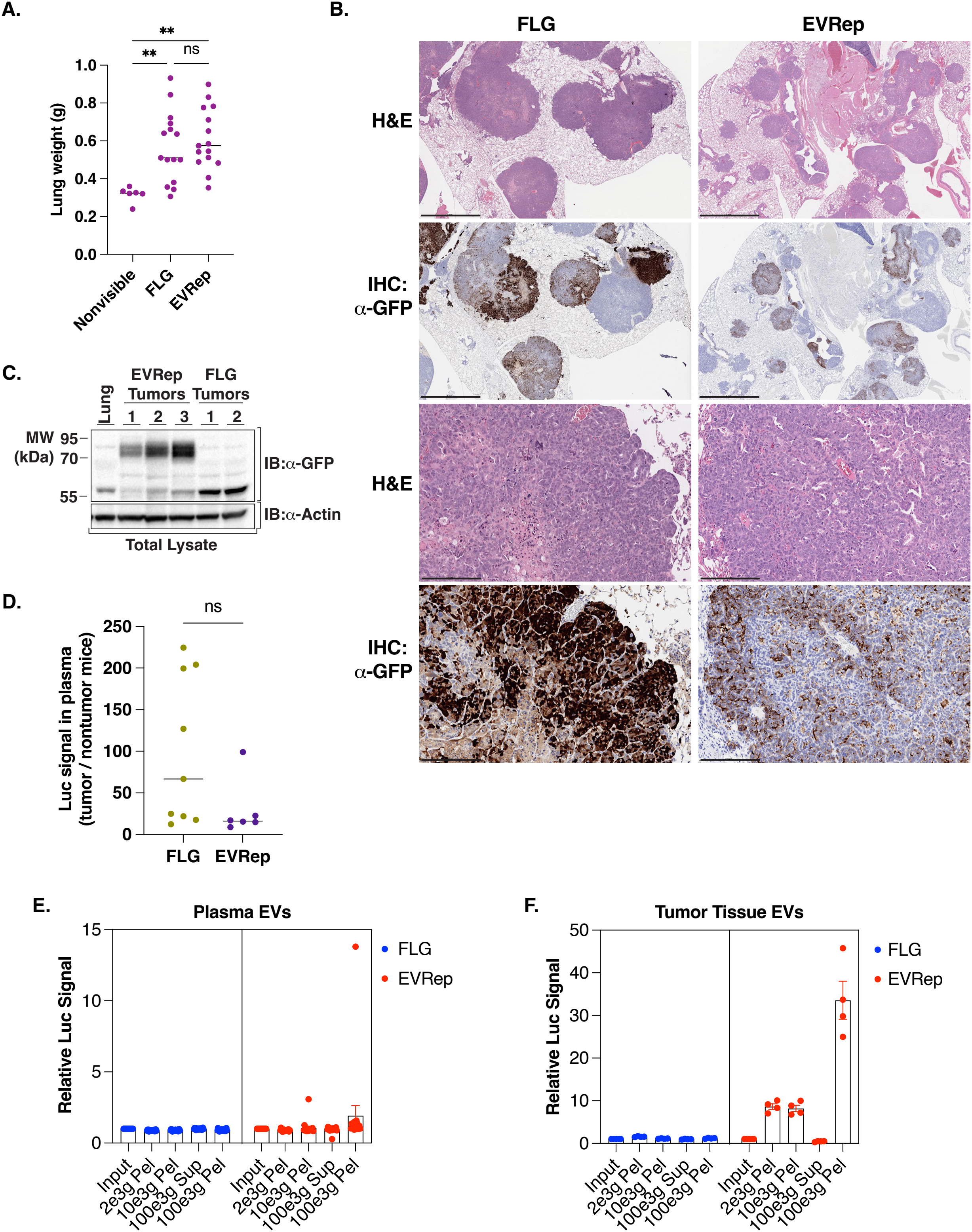
Characterization of EVRep expression and EV association in Rb1/Pten/Trp53-deficient lung tumors. **(A)** Lung weight in RbPP mice with nonvisible tumors (no macroscopically visible tumor and lung wet weight not exceeding that of Ad5CMVEmpty controls; n = 6) and mice with FLG- or EVRep-expressing visible lung tumors (n = 15/group). Horizontal lines indicate medians. Statistics: Kruskal–Wallis test with Dunn’s multiple-comparisons test; **P < 0.01; ns, not significant. **(B)** Representative H&E and GFP immunohistochemistry of FLG- and EVRep-expressing RbPP lung tumors. Scale bars, 2 mm (top panels; low magnification) and 200 μm (bottom panels; high magnification). **(C)** Immunoblot of normal lung and FLG- or EVRep-expressing RbPP lung tumor lysates, probed for GFP and actin. **(D)** Relative plasma NanoLuc signal in FLG (n = 9) and EVRep (n = 6) RbPP mice with visible tumors, normalized to mice with nonvisible tumors. Horizontal lines indicate medians. Statistics: Welch’s t test; ns, not significant. **(E)** NanoLuc activity across plasma fractions from FLG- and EVRep-expressing RbPP lung tumor-bearing mice (FLG, n = 20; EVRep, n = 18). Activity was normalized to input and is shown as mean ± SEM. Pel, pellet; Sup, supernatant. **(F)** NanoLuc activity across tumor-tissue fractions from FLG- and EVRep-expressing RbPP lung tumors (n = 4/group). Activity was normalized to input and is shown as mean ± SEM. Pel, pellet; Sup, supernatant.

**Supplementary Figure 5-3.**
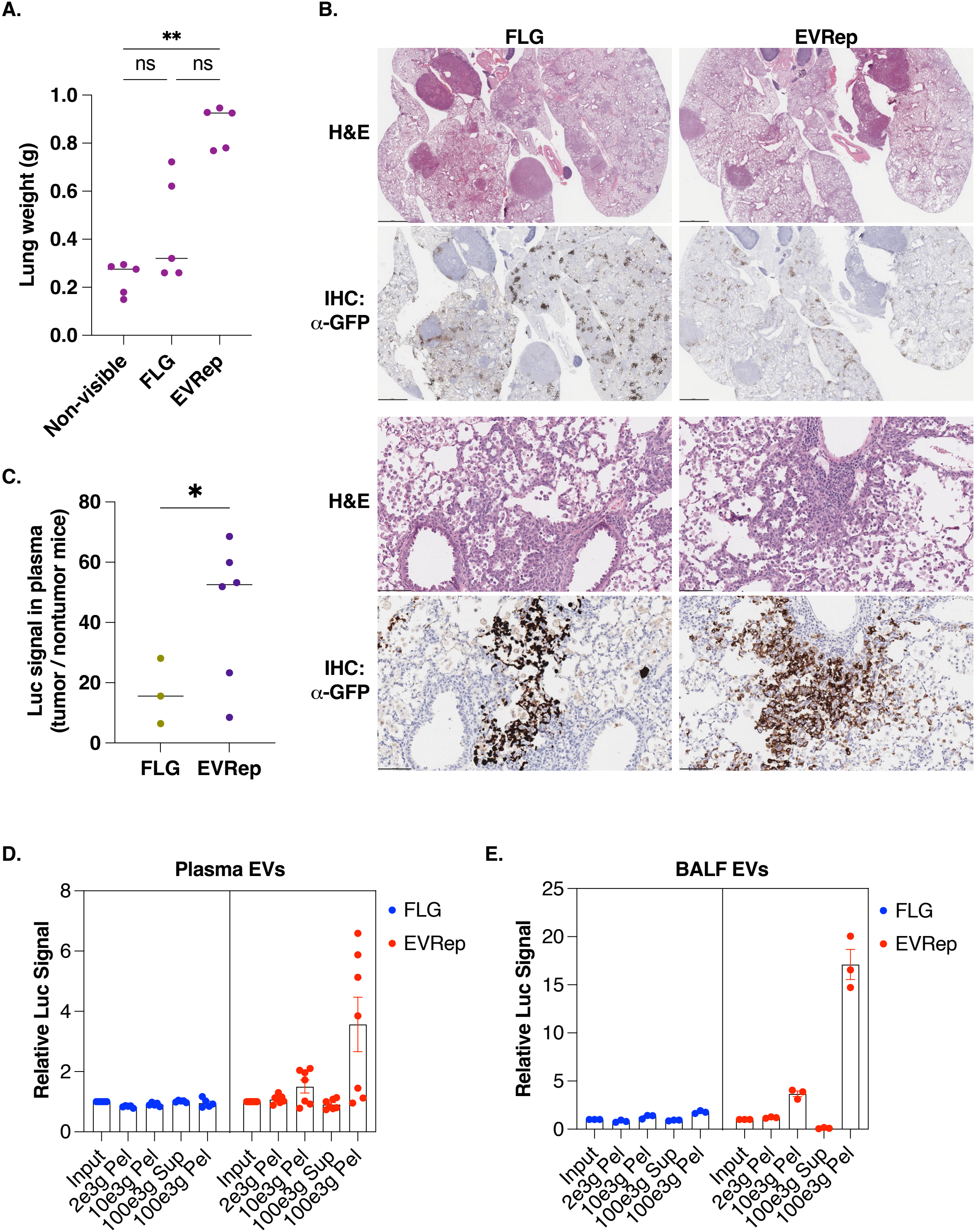
Characterization of EVRep expression and EV association in Kras/Stk11-deficient lung tumors. **(A)** Lung weight in KS mice with nonvisible tumors (no macroscopically visible tumor and lung wet weight not exceeding that of Ad5CMVEmpty controls; n = 5) and mice with FLG- or EVRep-expressing visible lung tumors (n = 5/group). Horizontal lines indicate medians. Statistics: Kruskal–Wallis test with Dunn’s multiple-comparisons test; **P = 0.0055; ns, not significant. **(B)** Representative H&E and GFP immunohistochemistry of FLG- and EVRep-expressing Kras^G12D^;Stk11-deficient lung tumors. Scale bars, 2 mm (top panels; low magnification) and 100 μm (bottom panels; high magnification). **(C)** Relative plasma NanoLuc signal in FLG (n = 3) and EVRep (n = 6) KS mice with visible tumors, normalized to mice with nonvisible tumors. Horizontal lines indicate medians. Statistics: Welch’s t test; *P = 0.0460. **(D)** NanoLuc activity across plasma fractions from FLG- and EVRep-expressing Kras^G12D^;Stk11-deficient lung tumor-bearing mice (FLG, n = 5; EVRep, n = 7). Activity was normalized to input and is shown as mean ± SEM. Pel, pellet; Sup, supernatant. **(E)** NanoLuc activity across BAL fluid fractions from FLG- and EVRep-expressing Kras^G12D^;Stk11-deficient lung tumor-bearing mice (n = 3/group). Activity was normalized to input and is shown as mean ± SEM. Pel, pellet; Sup, supernatant.

**Supplementary Figure 5-4.**
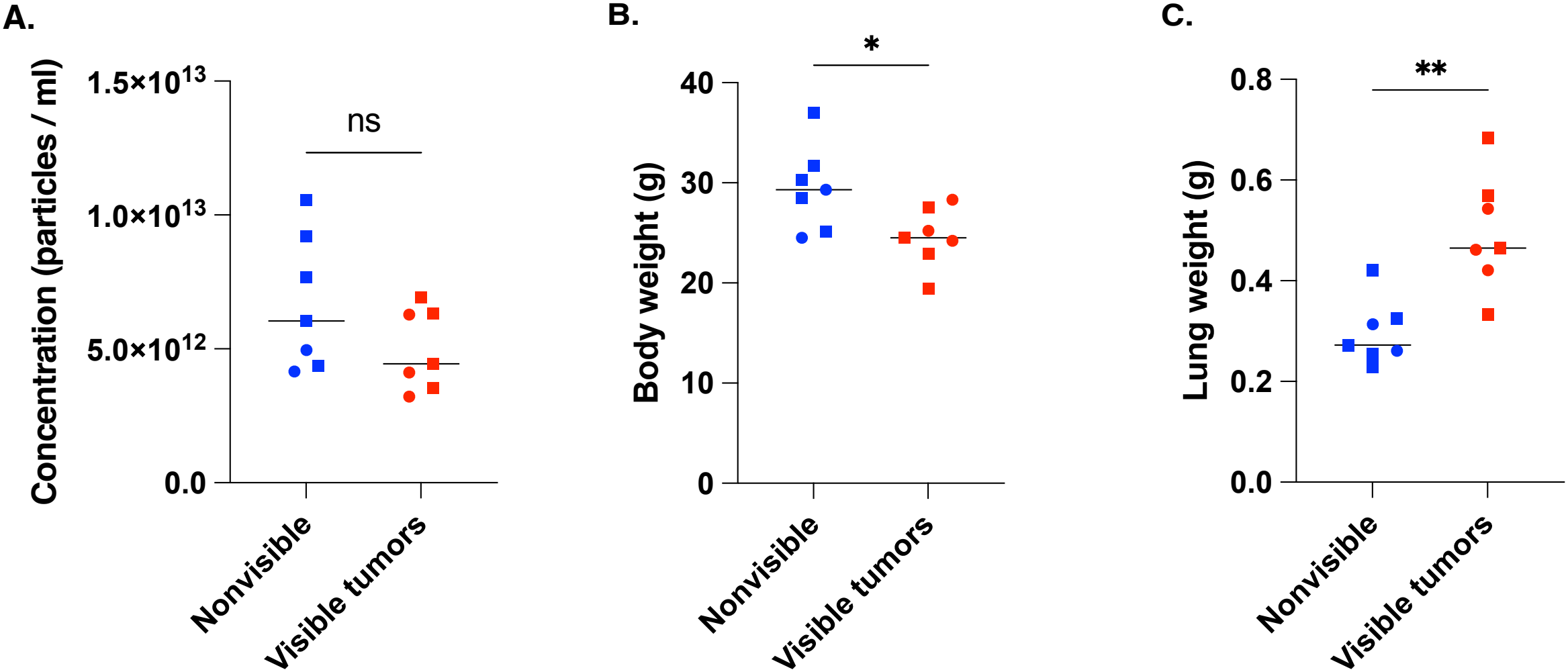
Plasma nanoparticle concentration is not increased in RbPP tumor-bearing mice. **(A–C)** Plasma nanoparticle concentration (**A**), body weight (**B**), and lung weight (**C**) in RbPP mice with nonvisible or visible tumors (n = 7/group). Horizontal lines indicate medians. Statistics: Welch’s t tests; (**A**) ns, not significant; (B) *P = 0.0289; (**C**) **P = 0.0025.

**Supplementary Figure 6-1.**
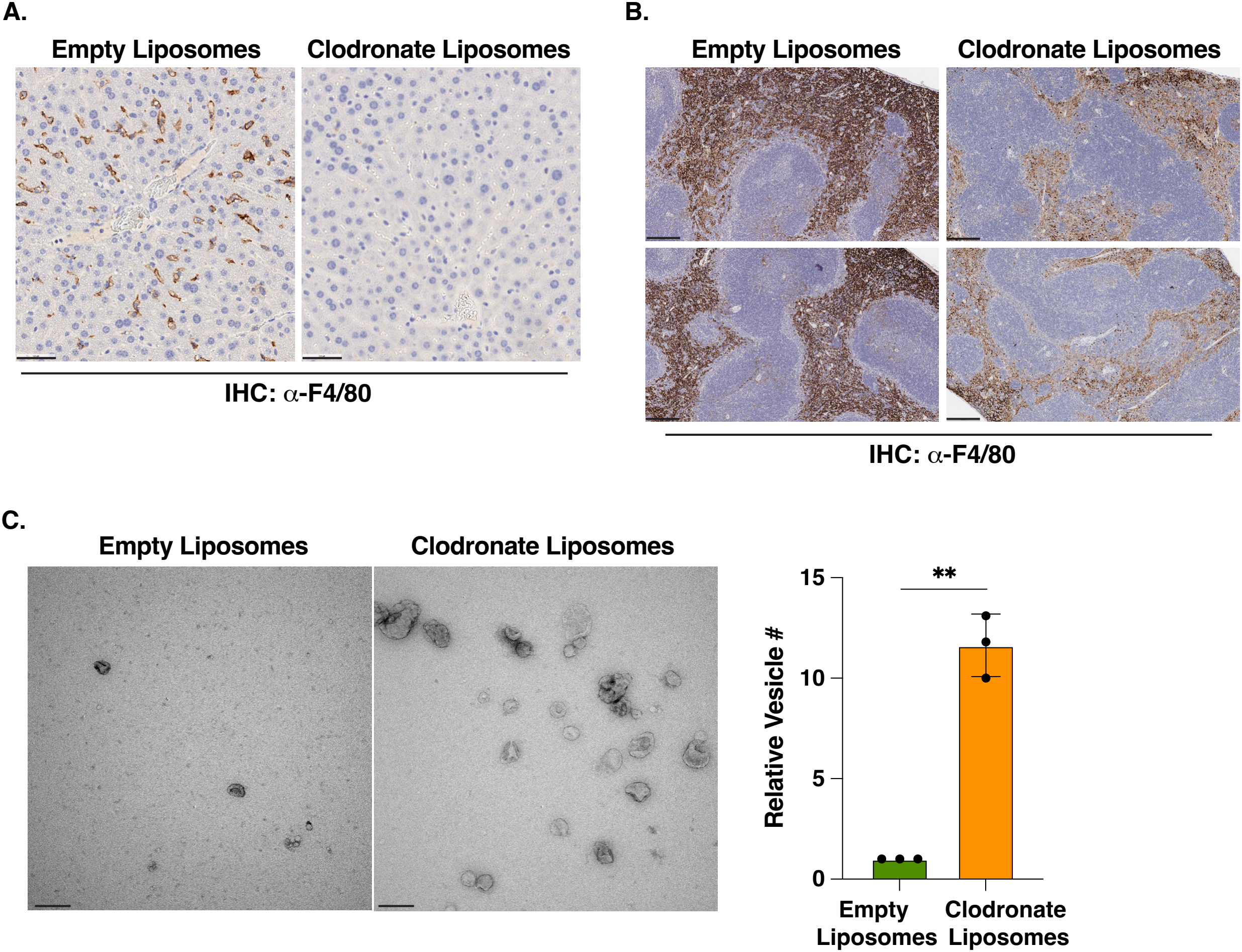
Clodronate treatment depletes F4/80 macrophages and increases plasma membrane-enclosed vesicular structures. **(A–B)** Representative F4/80 immunohistochemistry of liver (**A**) and spleen (**B**) from mice treated with empty or clodronate liposomes. Scale bars, 100 μm (**A**) and 200 μm (**B**). **(C)** Representative transmission electron microscopy of plasma EV-enriched preparations following empty- or clodronate-liposome treatment (left) and quantification of membrane-enclosed vesicular structures (right; n = 3 independent experiments). Scale bars, 200 nm. Vesicles were counted across 30 micrographs per condition per experiment, and clodronate-treated counts were normalized to the matched empty-liposome control. Data are mean ± SEM. Statistics: paired t test; **P = 0.0071.

**Supplementary Figure 6-2.**
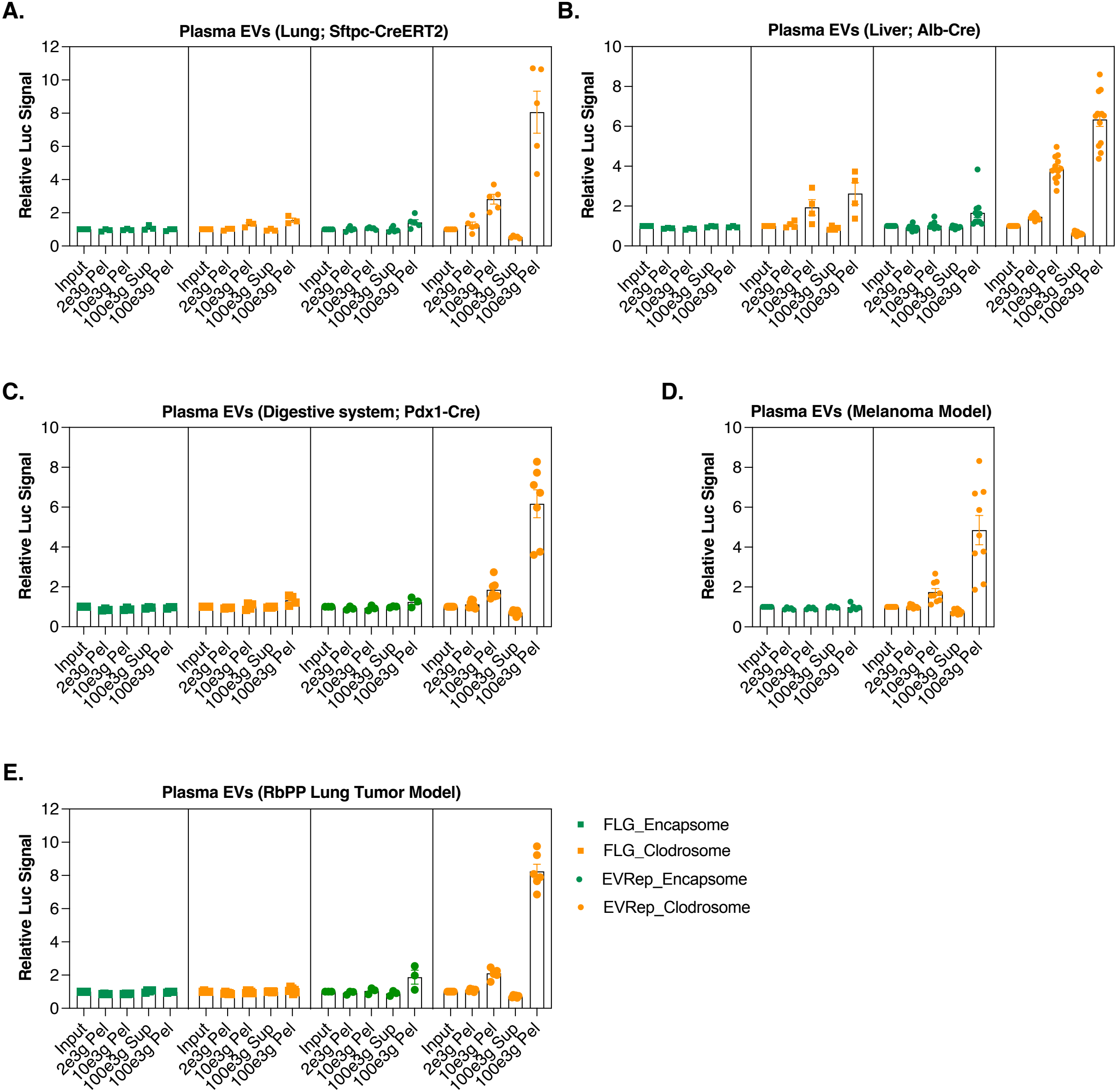
Tissue- and tumor EVRep-associated vesicles accumulate in plasma following clodronate treatment. **(A–E)** NanoLuc activity across plasma fractions following empty- or clodronate-liposome treatment in Sftpc-CreERT2 (**A**; FLG, n = 3/3; EVRep, n = 5/5), Alb-Cre (**B**; FLG, n = 3/4; EVRep, n = 11/13), Pdx1-Cre (**C**; FLG, n = 3/4; EVRep, n = 3/7), melanoma (**D**; EVRep, n = 5/9), and RbPP lung tumor (**E**; FLG, n = 4/7; EVRep, n = 3/6) models. n values indicate empty-/clodronate-liposome groups, respectively. Activity was normalized to input; data are mean ± SEM. Pel, pellet; Sup, supernatant.

**Supplementary Figure 6-3.**
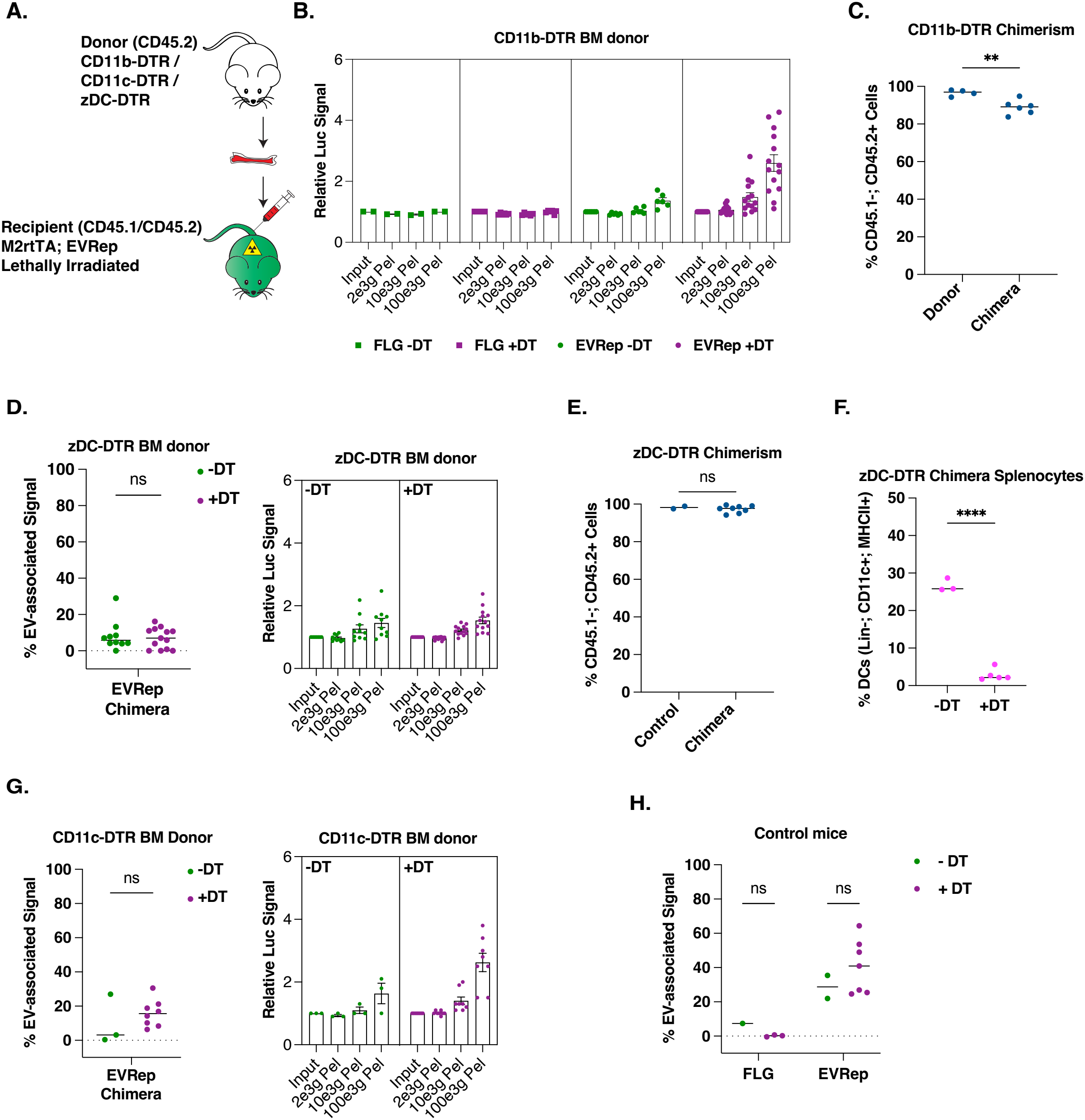
Depletion of bone marrow-derived myeloid populations has limited effects on tissue EV accumulation in plasma. **(A)** Bone marrow chimera strategy for DT-mediated depletion of donor-derived CD11b-DTR, CD11c-DTR, or zDC-DTR cells in EVRep-expressing recipients. **(B)** Plasma NanoLuc activity across fractions from CD11b-DTR chimeras treated with saline (−DT) or DT (+DT) (FLG, n = 2/6; EVRep, n = 6/14 for −DT/+DT, respectively). Activity was normalized to input; data are mean ± SEM. Pel, pellet. **(C)** Donor chimerism in spleens from CD11b-DTR bone marrow chimeras 43 days after transplantation, quantified as the percentage of CD45.1−CD45.2+ donor-derived cells. CD45.2 donor mice are shown as controls (control, n = 4; chimera, n = 6). Horizontal lines indicate medians. Statistics: Welch’s t test; P = 0.0058. **(D)** Plasma EV-associated reporter signal (left) and NanoLuc activity across plasma fractions (right) from zDC-DTR EVRep chimeras treated with saline (−DT; n = 10) or DT (+DT; n = 13). Fraction-associated activity was normalized to input and is shown as mean ± SEM. Left, horizontal lines indicate medians. Statistics: Welch’s t test; ns, not significant. Pel, pellet. **(E)** Donor chimerism in spleens from zDC-DTR bone marrow chimeras 16 weeks after transplantation, quantified as the percentage of CD45.1−CD45.2+ donor-derived cells. CD45.2 control mice are shown for comparison (control, n = 2; chimera, n = 8). Horizontal lines indicate medians. Statistics: Welch’s t test; ns, not significant. **(F)** Splenic Lin⁻CD11c⁺MHCII⁺ dendritic cells in zDC-DTR chimeras treated with saline (−DT; n = 3) or DT (+DT; n = 5). Horizontal lines indicate medians. Statistics: Welch’s t test; ****P < 0.0001. **(G)** Plasma EV-associated reporter signal (left) and NanoLuc activity across plasma fractions (right) from CD11c-DTR EVRep chimeras treated with saline (−DT; n = 3) or DT (+DT; n = 8). Fraction-associated activity was normalized to input and is shown as mean ± SEM. Left, horizontal lines indicate medians. Statistics: Welch’s t test; ns, not significant. Pel, pellet. **(H)** Plasma EV-associated reporter signal in control FLG (−DT, n = 1; +DT, n = 3) and EVRep (−DT, n = 2; +DT, n = 7) mice treated with saline (−DT) or DT (+DT). Horizontal lines indicate medians. Statistics: Welch’s t test for EVRep; ns, not significant. FLG is shown descriptively because n = 1 in the −DT group.

**Supplementary Figure 6-4.**
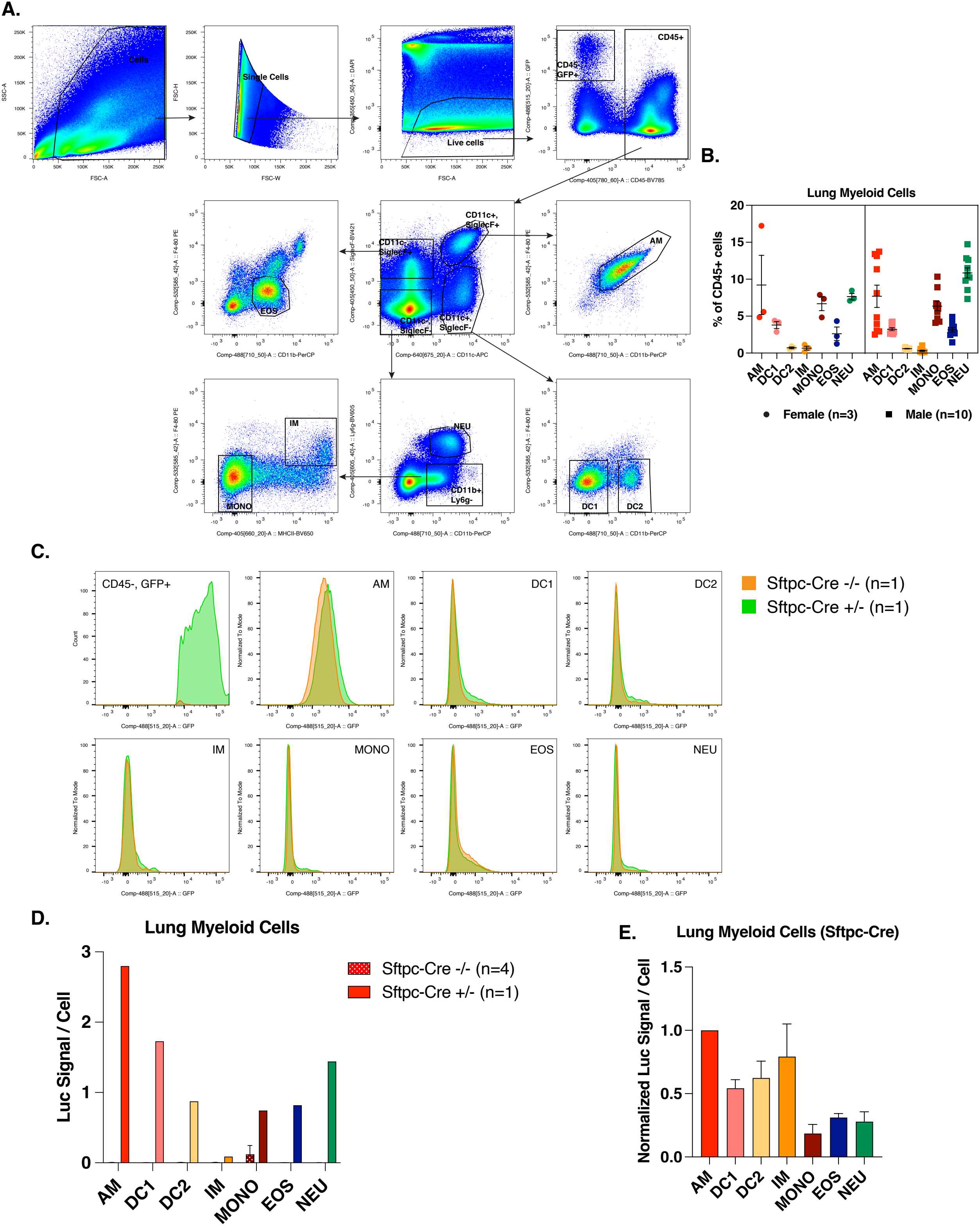
Lung phagocytes acquire epithelial EVRep signal. **(A)** Representative flow-cytometry gating strategy for CD45⁻GFP⁺ and lung myeloid populations from Sftpc-CreERT2; TRE-EVRep mice. Live singlets were separated into CD45⁻GFP⁺ and CD45⁺ populations; CD45⁺ cells were further resolved into AM, DC1, DC2, IM, MONO, EOS, and NEU populations as indicated. **(B)** Relative abundance of the indicated lung myeloid populations among CD45⁺ cells in female (n = 3) and male (n = 10) mice. Data are mean ± SEM. **(C)** Representative GFP fluorescence distributions in CD45⁻GFP⁺ cells and the indicated lung myeloid populations from Sftpc-CreERT2-positive and control mice. Note the minimal shift in GFP fluorescence intensity of AMs, which have previously been reported to be highly autofluorescent, in EVRep-expressing lungs. **(D)** NanoLuc signal per cell across the indicated lung myeloid populations from Sftpc-CreERT2-negative control (n = 4) and Sftpc-Cre-positive (n = 1) mice. Control data are mean ± SEM; the Sftpc-CreERT2-positive values represent a single mouse. No statistical comparisons were performed. **(E)** NanoLuc signal per cell across lung myeloid populations from Sftpc-CreERT2 mice (n = 11), normalized within each mouse to AM = 1. Data are mean ± SEM.

**Supplementary Figure 6-5.**
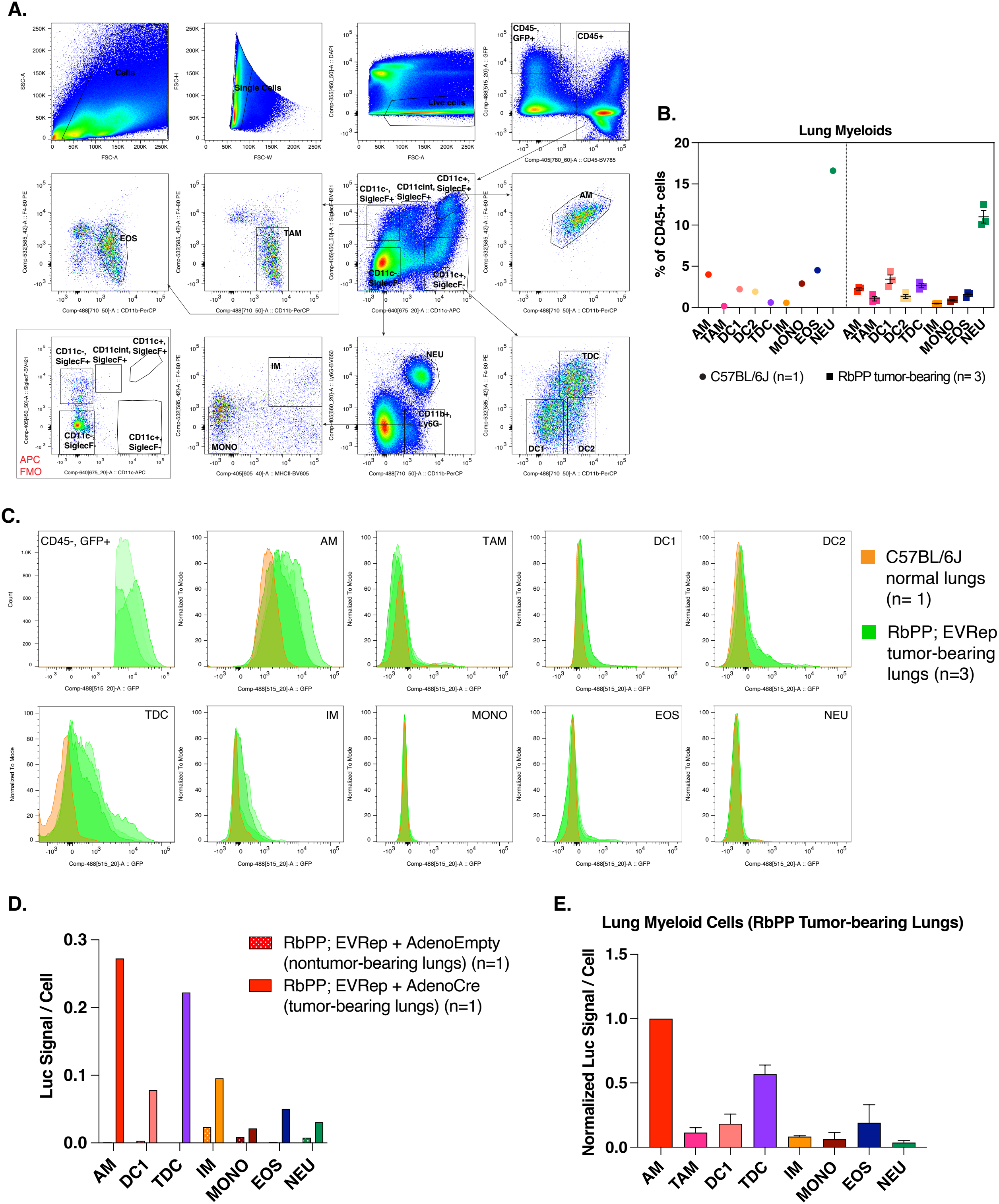
Lung phagocytes acquire tumor EVRep signal. **(A)** Representative flow-cytometry gating strategy for CD45⁻GFP⁺ and lung myeloid populations from RbPP tumor-bearing lungs. CD45⁺ cells were resolved into AM, TAM, DC1, DC2, TDC, IM, MONO, EOS, and NEU populations as indicated. CD11c fluorescence minus one (FMO) is shown to illustrate the CD11c immunophenotype of tumor-associated myeloid populations. **(B)** Relative abundance of the indicated lung myeloid populations among CD45⁺ cells in C57BL/6J control (n = 1) and RbPP tumor-bearing (n = 3) lungs. RbPP data are mean ± SEM; the control values represent a single mouse. No statistical comparisons were performed. **(C)** Representative GFP fluorescence distributions in CD45⁻GFP⁺ cells and AM, TAM, DC1, DC2, TDC, IM, MONO, EOS, and NEU populations from C57BL/6J control (n = 1) and RbPP;EVRep tumor-bearing (n = 3) lungs. **(D)** EVRep-associated NanoLuc signal per cell in lung myeloid populations from RbPP; EVRep mice given Ad5CMVCre (tumor-bearing lungs; n = 1) or Ad5CMVEmpty (non-tumor-bearing lungs; n = 1). No statistical comparisons were performed. **(E)** NanoLuc signal per cell across lung myeloid populations from RbPP tumor-bearing mice (n = 3), normalized within each mouse to AM = 1. Data are mean ± SEM.

**Supplementary Figure 6-6.**
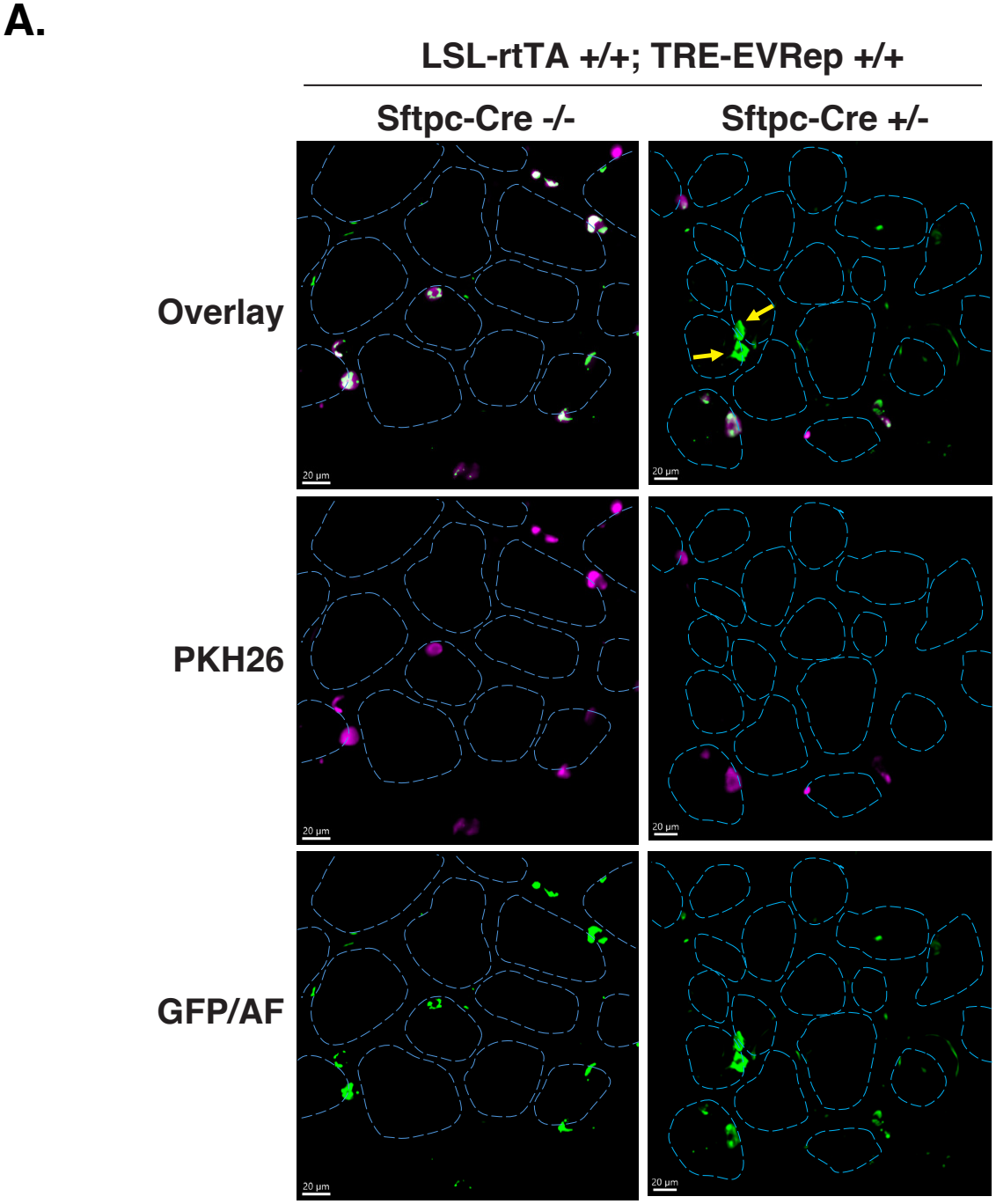
Intravital lung imaging of EVRep-expressing alveolar epithelial cells and alveolar macrophages. **(A)** Representative intravital lung microscopy of Sftpc-CreERT2-negative (n = 1) and -positive (n = 1) TRE-EVRep mice showing GFP/autofluorescence (AF) (green) and PKH26-labeled alveolar macrophages (magenta). White, merged image of the green and magenta channels. Cyan dashed lines outline the alveolar structure. Yellow arrows indicate EVRep-expressing AT2 epithelial cells. Scale bars, 20 μm.

## SUPPLEMENTAL MOVIE LEGENDS

**Movie S1. Live-cell imaging of FLG-expressing A549 cells (related to Figure 2B)**. Live-cell confocal imaging of A549 cells stably expressing FLG. GFP fluorescence is shown in green. Images were acquired at one frame per second for 60 s and are displayed at 15 frames per second (15-fold accelerated playback). FLG displays a predominantly diffuse intracellular distribution. Scale bar, 20 μm.

**Movie S2. Live-cell imaging of EVRep-expressing A549 cells (related to** **Figure 2B).** Live-cell confocal imaging of A549 cells stably expressing EVRep. GFP fluorescence is shown in green. Images were acquired at one frame per second for 60 s and are displayed at 15 frames per second (15-fold accelerated playback). EVRep displays a punctate intracellular distribution with dynamic movement of fluorescent puncta. Scale bar, 20 μm.

**Movie S3. Intravital lung imaging of a Cre-negative EVRep mouse (related to Figure 6E).**

Representative intravital lung imaging of an Sftpc-CreERT2-negative; TRE-EVRep mouse. Autofluorescence is shown in green and PKH26-labeled alveolar macrophages in magenta. The movie illustrates the intrinsic autofluorescence of PKH26-labeled alveolar macrophages.

**Movie S4. Intravital lung imaging of an Sftpc-CreERT2-positive EVRep mouse (related to Figure 6E).**

Representative intravital lung imaging of an Sftpc-CreERT2-positive; TRE-EVRep mouse. GFP/autofluorescence is shown in green and PKH26-labeled alveolar macrophages in magenta. EVRep-positive AT2 epithelial cells are visible within and between alveoli near PKH26-labeled alveolar macrophages.

**Movie S5. Intravital lung imaging of a second Sftpc-CreERT2-positive EVRep mouse (related to Figure 6E).**

Representative intravital lung imaging of a second Sftpc-CreERT2-positive; TRE-EVRep mouse. GFP/autofluorescence is shown in green and PKH26-labeled alveolar macrophages in magenta. EVRep-positive AT2 cells are visible within and between alveoli near PKH26-labeled alveolar macrophages.

## SUPPLEMENTAL TABLES

Table S1. Prostate cancer patient and healthy donor information (related to Figure 1B). Table S2. Lung cancer patient and healthy donor information (related to Figure 1C).

Table S3. Patient and healthy donor information (related to Supplemental Figure 1-3).

## REFERENCES

1. Abache, T., Le Naour, F., Planchon, S., Harper, F., Boucheix, C., & Rubinstein, E. (2007). The transferrin receptor and the tetraspanin web molecules CD9, CD81, and CD9P-1 are differentially sorted into exosomes after TPA treatment of K562 cells. Journal of Cellular Biochemistry, 102(3), 650–664. 10.1002/jcb.21318

2. Adem, B., Bastos, N., Ruivo, C. F., Sousa-Alves, S., Dias, C., Vieira, P. F., Batista, I. A., Cavadas, B., Saur, D., Machado, J. C., Cai, D., & Melo, S. A. (2024). Exosomes define a local and systemic communication network in healthy pancreas and pancreatic ductal adenocarcinoma. Nature Communications, 15(1), 1496. 10.1038/s41467-024-45753-7

3. Allenson, K., Castillo, J., San Lucas, F. A., Scelo, G., Kim, D. U., Bernard, V., Davis, G., Kumar, T., Katz, M., Overman, M. J., Foretova, L., Fabianova, E., Holcatova, I., Janout, V., Meric-Bernstam, F., Gascoyne, P., Wistuba, I., Varadhachary, G., Brennan, P., … Alvarez, H. (2017). High prevalence of mutant KRAS in circulating exosome- derived DNA from early-stage pancreatic cancer patients. Annals of Oncology, 28(4), 741–747. 10.1093/annonc/mdx004

4. Arraud, N., Linares, R., Tan, S., Gounou, C., Pasquet, J. M., Mornet, S., & Brisson, A. R. (2014). Extracellular vesicles from blood plasma: determination of their morphology, size, phenotype and concentration. Journal of Thrombosis and Haemostasis, 12(5), 614–627. 10.1111/jth.12554

5. Auber, M., & Svenningsen, P. (2022). An estimate of extracellular vesicle secretion rates of human blood cells. Journal of Extracellular Biology, 1(6), e46. 10.1002/jex2.46

6. Bajo-Santos, C., Brokāne, A., Zayakin, P., Endzeliņš, E., Soboļevska, K., Belovs, A., Jansons, J., Sperga, M., Llorente, A., Radoviča-Spalviņa, I., Lietuvietis, V., & Linē, A. (2023). Plasma and urinary extracellular vesicles as a source of RNA biomarkers for prostate cancer in liquid biopsies. Frontiers in Molecular Biosciences, 10, 980433. 10.3389/fmolb.2023.980433

7. Barpanda, A., Biswas, D., Verma, A., Parihari, S., Singh, A., Kapoor, S., Kantharia, C., & Srivastava, S. (2023). Integrative Proteomic and Pharmacological Analysis of Colon Cancer Reveals the Classical Lipogenic Pathway with Prognostic and Therapeutic Opportunities. Journal of Proteome Research, 22(3), 871–884. 10.1021/acs.jproteome.2c00646

8. Beard, C., Hochedlinger, K., Plath, K., Wutz, A., & Jaenisch, R. (2006). Efficient method to generate single-copy transgenic mice by site-specific integration in embryonic stem cells. Genesis, 44(1), 23–28. 10.1002/gene.20180

9. Berckmans, R. J., Lacroix, R., Hau, C. M., Sturk, A., & Nieuwland, R. (2019). Extracellular vesicles and coagulation in blood from healthy humans revisited. Journal of Extracellular Vesicles, 8(1), 1688936. 10.1080/20013078.2019.1688936

10. Boada-Romero, E., Martinez, J., Heckmann, B. L., & Green, D. R. (2020). The clearance of dead cells by efferocytosis. Nature Reviews. Molecular Cell Biology, 21(7), 398–414. 10.1038/s41580-020-0232-1

11. Bruderer, R., Bernhardt, O. M., Gandhi, T., Xuan, Y., Sondermann, J., Schmidt, M., Gomez-Varela, D., & Reiter, L. (2017). Optimization of Experimental Parameters in Data-Independent Mass Spectrometry Significantly Increases Depth and Reproducibility of Results. Molecular & Cellular Proteomics, 16(12), 2296–2309. 10.1074/mcp.RA117.000314

12. Casanova-Salas, I., Aguilar, D., Cordoba-Terreros, S., Agundez, L., Brandariz, J., Herranz, N., Mas, A., Gonzalez, M., Morales-Barrera, R., Sierra, A., Soriano-Navarro, M., Cresta, P., Mir, G., Simonetti, S., Rodrigues, G., Arce-Gallego, S., Delgado- Serrano, L., Agustí, I., Castellano-Sanz, E., … Mateo, J. (2024). Circulating tumor extracellular vesicles to monitor metastatic prostate cancer genomics and transcriptomic evolution. Cancer Cell, 42(7), 1301–1312.e7. 10.1016/j.ccell.2024.06.003

13. Charrin, S., Le Naour, F., Oualid, M., Billard, M., Faure, G., Hanash, S. M., Boucheix, C., & Rubinstein, E. (2001). The major CD9 and CD81 molecular partner. Identification and characterization of the complexes. The Journal of Biological Chemistry, 276(17), 14329–14337. 10.1074/jbc.M011297200

14. Chen, G., Huang, A. C., Zhang, W., Zhang, G., Wu, M., Xu, W., Yu, Z., Yang, J., Wang, B., Sun, H., Xia, H., Man, Q., Zhong, W., Antelo, L. F., Wu, B., Xiong, X., Liu, X., Guan, L., Li, T., … Guo, W. (2018). Exosomal PD-L1 contributes to immunosuppression and is associated with anti-PD-1 response. Nature, 560(7718), 382–386. 10.1038/s41586-018-0392-8

15. Chioccioli, M., Liu, S., Magruder, S., Tata, A., Borriello, L., McDonough, J. E., Konkimalla, A., Kim, S.-H., Nouws, J., Gonzalez, D. G., Traub, B., Ye, X., Yang, T., Entenberg, D. R., Krishnaswamy, S., Hendry, C. E., Kaminski, N., Tata, P. R., & Sauler, M. (2024). Stem cell migration drives lung repair in living mice. Developmental Cell, 59(7), 830–840.e4. 10.1016/j.devcel.2024.02.003

16. Cleary, S. J., Qiu, L., Seo, Y., Baluk, P., Liu, D., Serwas, N. K., Taylor, C. A., Zhang, D., Cyster, J. G., McDonald, D. M., Krummel, M. F., & Looney, M. R. (2025). Intravital imaging of pulmonary lymphatics in inflammation and metastatic cancer. The Journal of Experimental Medicine, 222(5). 10.1084/jem.20241359

17. Cui, M., Augert, A., Rongione, M., Conkrite, K., Parazzoli, S., Nikitin, A. Y., Ingolia, N., & MacPherson, D. (2014). PTEN is a potent suppressor of small cell lung cancer. Molecular Cancer Research, 12(5), 654–659. 10.1158/1541-7786.MCR-13-0554

18. Dankort, D., Curley, D. P., Cartlidge, R. A., Nelson, B., Karnezis, A. N., Damsky, W. E., You, M. J., DePinho, R. A., McMahon, M., & Bosenberg, M. (2009). Braf(V600E) cooperates with Pten loss to induce metastatic melanoma. Nature Genetics, 41(5), 544–552. 10.1038/ng.356

19. Demichev, V., Messner, C. B., Vernardis, S. I., Lilley, K. S., & Ralser, M. (2020). DIA- NN: neural networks and interference correction enable deep proteome coverage in high throughput. Nature Methods, 17(1), 41–44. 10.1038/s41592-019-0638-x

20. Dooley, K., McConnell, R. E., Xu, K., Lewis, N. D., Haupt, S., Youniss, M. R., Martin, S., Sia, C. L., McCoy, C., Moniz, R. J., Burenkova, O., Sanchez-Salazar, J., Jang, S. C., Choi, B., Harrison, R. A., Houde, D., Burzyn, D., Leng, C., Kirwin, K., … Williams, D. E. (2021). A versatile platform for generating engineered extracellular vesicles with defined therapeutic properties. Molecular Therapy, 29(5), 1729–1743. 10.1016/j.ymthe.2021.01.020

21. Dow, L. E., Nasr, Z., Saborowski, M., Ebbesen, S. H., Manchado, E., Tasdemir, N., Lee, T., Pelletier, J., & Lowe, S. W. (2014). Conditional reverse tet-transactivator mouse strains for the efficient induction of TRE-regulated transgenes in mice. Plos One, 9(4), e95236. 10.1371/journal.pone.0095236

22. Dror, S., Wortzel, I., Lucotti, S., Seo, Y., Li, J., Shaashua, L., Matei, I., Boudreau, N., Zhang, H., Astorkia-Amiama, M., Betel, D., Kim, H. S., Prakash, J., Bromberg, J., & Lyden, D. (2026). Tumoral extracellular vesicles and particles reprogram interstitial macrophages in the lung to promote vascular permeability and metastasis. Nature Cancer, 7(8), 1280–1299. 10.1038/s43018-026-01209-z

23. Duan, M., Li, W. C., Vlahos, R., Maxwell, M. J., Anderson, G. P., & Hibbs, M. L. (2012). Distinct macrophage subpopulations characterize acute infection and chronic inflammatory lung disease. Journal of Immunology, 189(2), 946–955. 10.4049/jimmunol.1200660

24. Fan, A. C., Thota, R. R., Serwas, N., Vykunta, V. S., Marchuk, K., Ruhland, M. K., Liu, L., Johnson, G., Edwards, A., & Krummel, M. F. (2026). Submicrometre sampling of living cells by macrophages. Nature, 654(8118), 495–503. 10.1038/s41586-026-10435-5

25. Ferguson, S., Yang, K. S., Zelga, P., Liss, A. S., Carlson, J. C. T., Del Castillo, C. F., & Weissleder, R. (2022). Single-EV analysis (sEVA) of mutated proteins allows detection of stage 1 pancreatic cancer. Science Advances, 8(16), eabm3453. 10.1126/sciadv.abm3453

26. Fordjour, F. K., Abuelreich, S., Hong, X., Chatterjee, E., Lallai, V., Ng, M., Saftics, A., Deng, F., Carnel-Amar, N., Wakimoto, H., Shimizu, K., Bautista, M., Phu, T. A., Vu, N. K., Geiger, P. C., Raffai, R. L., Fowler, C. D., Das, S., Christenson, L. K., … Gould, S. J. (2023). Exomap1 mouse: A transgenic model for in vivo studies of exosome biology. Extracellular Vesicle, 2. 10.1016/j.vesic.2023.100030

27. Greening, D. W., Xu, R., Rai, A., Suwakulsiri, W., Chen, M., & Simpson, R. J. (2025). Clinical relevance of extracellular vesicles in cancer - therapeutic and diagnostic potential. Nature Reviews. Clinical Oncology, 22(12), 924–952. 10.1038/s41571-025-01074-2

28. Hansen, D. R., Sabaratnam, R., Steffensen, L. B., & Svenningsen, P. (2026). A Sensitive Reporter Mouse Model to Study Adipocyte-Derived Extracellular Vesicles In Vivo. Journal of Extracellular Vesicles, 15(2), e70243. 10.1002/jev2.70243

29. Holcar, M., Marić, I., Tertel, T., Goričar, K., Čegovnik Primožič, U., Černe, D., Giebel, B., & Lenassi, M. (2025). Comprehensive Phenotyping of Extracellular Vesicles in Plasma of Healthy Humans - Insights Into Cellular Origin and Biological Variation. Journal of Extracellular Vesicles, 14(1), e70039. 10.1002/jev2.70039

30. Hoshino, A., Kim, H. S., Bojmar, L., Gyan, K. E., Cioffi, M., Hernandez, J., Zambirinis, C. P., Rodrigues, G., Molina, H., Heissel, S., Mark, M. T., Steiner, L., Benito-Martin, A., Lucotti, S., Di Giannatale, A., Offer, K., Nakajima, M., Williams, C., Nogués, L., … Lyden, D. (2020). Extracellular vesicle and particle biomarkers define multiple human cancers. Cell, 182(4), 1044–1061.e18. 10.1016/j.cell.2020.07.009

31. Imai, T., Takahashi, Y., Nishikawa, M., Kato, K., Morishita, M., Yamashita, T., Matsumoto, A., Charoenviriyakul, C., & Takakura, Y. (2015). Macrophage-dependent clearance of systemically administered B16BL6-derived exosomes from the blood circulation in mice. Journal of Extracellular Vesicles, 4, 26238. 10.3402/jev.v4.26238

32. Imanbekova, M., Sharma, M., & Wachsmann-Hogiu, S. (2025). On the dilemma of using single EV analysis for liquid biopsy: the challenge of low abundance of tumor EVs in blood. Theranostics, 15(16), 8031–8048. 10.7150/thno.115131

33. Jafri, S., Moore, S. D., Morrell, N. W., & Ormiston, M. L. (2017). A sex-specific reconstitution bias in the competitive CD45.1/CD45.2 congenic bone marrow transplant model. Scientific Reports, 7(1), 3495. 10.1038/s41598-017-03784-9

34. Ji, H., Ramsey, M. R., Hayes, D. N., Fan, C., McNamara, K., Kozlowski, P., Torrice, C., Wu, M. C., Shimamura, T., Perera, S. A., Liang, M.-C., Cai, D., Naumov, G. N., Bao, L., Contreras, C. M., Li, D., Chen, L., Krishnamurthy, J., Koivunen, J., … Wong, K.-K. (2007). LKB1 modulates lung cancer differentiation and metastasis. Nature, 448(7155), 807–810. 10.1038/nature06030

35. Karreth, F. A., Tay, Y., Perna, D., Ala, U., Tan, S. M., Rust, A. G., DeNicola, G., Webster, K. A., Weiss, D., Perez-Mancera, P. A., Krauthammer, M., Halaban, R., Provero, P., Adams, D. J., Tuveson, D. A., & Pandolfi, P. P. (2011). In vivo identification of tumor- suppressive PTEN ceRNAs in an oncogenic BRAF-induced mouse model of melanoma. Cell, 147(2), 382–395. 10.1016/j.cell.2011.09.032

36. Keerthikumar, S., Chisanga, D., Ariyaratne, D., Al Saffar, H., Anand, S., Zhao, K., Samuel, M., Pathan, M., Jois, M., Chilamkurti, N., Gangoda, L., & Mathivanan, S. (2016). ExoCarta: A Web-Based Compendium of Exosomal Cargo. Journal of Molecular Biology, 428(4), 688–692. 10.1016/j.jmb.2015.09.019

37. Kersten, K., You, R., Liang, S., Tharp, K. M., Pollack, J., Weaver, V. M., Krummel, M. F., & Headley, M. B. (2023). Uptake of tumor-derived microparticles induces metabolic reprogramming of macrophages in the early metastatic lung. Cell Reports, 42(6), 112582. 10.1016/j.celrep.2023.112582

38. Kretschmer, A., Kajau, H., Margolis, E., Tutrone, R., Grimm, T., Trottmann, M., Stief, C., Stoll, G., Fischer, C. A., Flinspach, C., Albrecht, A., Meyer, L., Priewasser, T., Enderle, D., Müller, R., Torkler, P., Alter, J., Skog, J., & Noerholm, M. (2022). Validation of a CE-IVD, urine exosomal RNA expression assay for risk assessment of prostate cancer prior to biopsy. Scientific Reports, 12(1), 4777. 10.1038/s41598-022-08608-z

39. Lai, C. P., Kim, E. Y., Badr, C. E., Weissleder, R., Mempel, T. R., Tannous, B. A., & Breakefield, X. O. (2015). Visualization and tracking of tumour extracellular vesicle delivery and RNA translation using multiplexed reporters. Nature Communications, 6, 7029. 10.1038/ncomms8029

40. Li, W., Wang, J., Yin, X., Shi, H., Sun, B., Ji, M., Song, H., Liu, J., Dou, Y., Xu, C., Jiang, X., Li, J., Li, L., Zhang, C.-Y., & Zhang, Y. (2022). Construction of a mouse model that can be used for tissue-specific EV screening and tracing in vivo. Frontiers in Cell and Developmental Biology, 10, 1015841. 10.3389/fcell.2022.1015841

41. Li, Y., He, X., Li, Q., Lai, H., Zhang, H., Hu, Z., Li, Y., & Huang, S. (2020). EV-origin: Enumerating the tissue-cellular origin of circulating extracellular vesicles using exLR profile. Computational and Structural Biotechnology Journal, 18, 2851–2859. 10.1016/j.csbj.2020.10.002

42. Loizou, E., Banito, A., Livshits, G., Ho, Y.-J., Koche, R. P., Sánchez-Rivera, F. J., Mayle, A., Chen, C.-C., Kinalis, S., Bagger, F. O., Kastenhuber, E. R., Durham, B. H., & Lowe, S. W. (2019). A Gain-of-Function p53-Mutant Oncogene Promotes Cell Fate Plasticity and Myeloid Leukemia through the Pluripotency Factor FOXH1. Cancer Discovery, 9(7), 962–979. 10.1158/2159-8290.CD-18-1391

43. Looney, M. R., Thornton, E. E., Sen, D., Lamm, W. J., Glenny, R. W., & Krummel, M. F. (2011). Stabilized imaging of immune surveillance in the mouse lung. Nature Methods, 8(1), 91–96. 10.1038/nmeth.1543

44. Luga, V., Zhang, L., Viloria-Petit, A. M., Ogunjimi, A. A., Inanlou, M. R., Chiu, E., Buchanan, M., Hosein, A. N., Basik, M., & Wrana, J. L. (2012). Exosomes mediate stromal mobilization of autocrine Wnt-PCP signaling in breast cancer cell migration. Cell, 151(7), 1542–1556. 10.1016/j.cell.2012.11.024

45. Luo, W., Dai, Y., Chen, Z., Yue, X., Andrade-Powell, K. C., & Chang, J. (2020). Spatial and temporal tracking of cardiac exosomes in mouse using a nano-luciferase-CD63 fusion protein. Communications Biology, 3(1), 114. 10.1038/s42003-020-0830-7

46. Melo, S. A., Luecke, L. B., Kahlert, C., Fernandez, A. F., Gammon, S. T., Kaye, J., LeBleu, V. S., Mittendorf, E. A., Weitz, J., Rahbari, N., Reissfelder, C., Pilarsky, C., Fraga, M. F., Piwnica-Worms, D., & Kalluri, R. (2015). Glypican-1 identifies cancer exosomes and detects early pancreatic cancer. Nature, 523(7559), 177–182. 10.1038/nature14581

47. Menz, A., Lony, N., Lennartz, M., Dwertmann Rico, S., Schlichter, R., Kind, S., Reiswich, V., Viehweger, F., Dum, D., Luebke, A. M., Kluth, M., Gorbokon, N., Hube-Magg, C., Bernreuther, C., Simon, R., Clauditz, T. S., Sauter, G., Hinsch, A., Jacobsen, F., … Weidemann, S. (2024). Epithelial Cell Adhesion Molecule (EpCAM) Expression in Human Tumors: A Comparison with Pan-Cytokeratin and TROP2 in 14,832 Tumors. Diagnostics (Basel), 14(10). 10.3390/diagnostics14101044

48. Men, Y., Yelick, J., Jin, S., Tian, Y., Chiang, M. S. R., Higashimori, H., Brown, E., Jarvis, R., & Yang, Y. (2019). Exosome reporter mice reveal the involvement of exosomes in mediating neuron to astroglia communication in the CNS. Nature Communications, 10(1), 4136. 10.1038/s41467-019-11534-w

49. Meuwissen, R., Linn, S. C., Linnoila, R. I., Zevenhoven, J., Mooi, W. J., & Berns, A. (2003). Induction of small cell lung cancer by somatic inactivation of both Trp53 and Rb1 in a conditional mouse model. Cancer Cell, 4(3), 181–189. 10.1016/s1535-6108(03)00220-4

50. Misharin, A. V., Morales-Nebreda, L., Mutlu, G. M., Budinger, G. R. S., & Perlman, H. (2013). Flow cytometric analysis of macrophages and dendritic cell subsets in the mouse lung. American Journal of Respiratory Cell and Molecular Biology, 49(4), 503–510. 10.1165/rcmb.2013-0086MA

51. Möller, A., & Lobb, R. J. (2020). The evolving translational potential of small extracellular vesicles in cancer. Nature Reviews. Cancer, 20(12), 697–709. 10.1038/s41568-020-00299-w

52. Neckles, V. N., Morton, M. C., Holmberg, J. C., Sokolov, A. M., Nottoli, T., Liu, D., & Feliciano, D. M. (2019). A transgenic inducible GFP extracellular-vesicle reporter (TIGER) mouse illuminates neonatal cortical astrocytes as a source of immunomodulatory extracellular vesicles. Scientific Reports, 9(1), 3094. 10.1038/s41598-019-39679-0

53. Neupane, A. S., Willson, M., Chojnacki, A. K., Vargas E Silva Castanheira, F., Morehouse, C., Carestia, A., Keller, A. E., Peiseler, M., DiGiandomenico, A., Kelly, M. M., Amrein, M., Jenne, C., Thanabalasuriar, A., & Kubes, P. (2020). Patrolling Alveolar Macrophages Conceal Bacteria from the Immune System to Maintain Homeostasis. Cell, 183(1), 110–125.e11. 10.1016/j.cell.2020.08.020

54. Nørgård, M. Ø., Steffensen, L. B., Hansen, D. R., Füchtbauer, E.-M., Engelund, M. B., Dimke, H., Andersen, D. C., & Svenningsen, P. (2022). A new transgene mouse model using an extravesicular EGFP tag enables affinity isolation of cell-specific extracellular vesicles. Scientific Reports, 12(1), 496. 10.1038/s41598-021-04512-0

55. Poggio, M., Hu, T., Pai, C.-C., Chu, B., Belair, C. D., Chang, A., Montabana, E., Lang, U. E., Fu, Q., Fong, L., & Blelloch, R. (2019). Suppression of Exosomal PD-L1 Induces Systemic Anti-tumor Immunity and Memory. Cell, 177(2), 414–427.e13. 10.1016/j.cell.2019.02.016

56. Pucci, F., Garris, C., Lai, C. P., Newton, A., Pfirschke, C., Engblom, C., Alvarez, D., Sprachman, M., Evavold, C., Magnuson, A., von Andrian, U. H., Glatz, K., Breakefield, X. O., Mempel, T. R., Weissleder, R., & Pittet, M. J. (2016). SCS macrophages suppress melanoma by restricting tumor-derived vesicle-B cell interactions. Science, 352(6282), 242–246. 10.1126/science.aaf1328

57. Punnen, S., Freedland, S. J., Presti, J. C., Aronson, W. J., Terris, M. K., Kane, C. J., Amling, C. L., Carroll, P. R., & Cooperberg, M. R. (2014). Multi-institutional validation of the CAPRA-S score to predict disease recurrence and mortality after radical prostatectomy. European Urology, 65(6), 1171–1177. 10.1016/j.eururo.2013.03.058

58. Rayamajhi, S., Sipes, J., Tetlow, A. L., Saha, S., Bansal, A., & Godwin, A. K. (2024). Extracellular Vesicles as Liquid Biopsy Biomarkers across the Cancer Journey: From Early Detection to Recurrence. Clinical Chemistry, 70(1), 206–219. 10.1093/clinchem/hvad176

59. Razzauti, A., & Laurent, P. (2021). Ectocytosis prevents accumulation of ciliary cargo in C. elegans sensory neurons. ELife, 10. 10.7554/eLife.67670

60. Ridder, K., Sevko, A., Heide, J., Dams, M., Rupp, A.-K., Macas, J., Starmann, J., Tjwa, M., Plate, K. H., Sültmann, H., Altevogt, P., Umansky, V., & Momma, S. (2015). Extracellular vesicle-mediated transfer of functional RNA in the tumor microenvironment. Oncoimmunology, 4(6), e1008371. 10.1080/2162402X.2015.1008371

61. Rikkert, L. G., Beekman, P., Caro, J., Coumans, F. A. W., Enciso-Martinez, A., Jenster, G., Le Gac, S., Lee, W., van Leeuwen, T. G., Loozen, G. B., Nanou, A., Nieuwland, R., Offerhaus, H. L., Otto, C., Pegtel, D. M., Piontek, M. C., van der Pol, E., de Rond, L., Roos, W. H., … Terstappen, L. W. M. M. (2020). Cancer-ID: Toward Identification of Cancer by Tumor-Derived Extracellular Vesicles in Blood. Frontiers in Oncology, 10, 608. 10.3389/fonc.2020.00608

62. Rikkert, L. G., de Rond, L., van Dam, A., van Leeuwen, T. G., Coumans, F. A. W., de Reijke, T. M., Terstappen, L. W. M. M., & Nieuwland, R. (2020). Detection of extracellular vesicles in plasma and urine of prostate cancer patients by flow cytometry and surface plasmon resonance imaging. Plos One, 15(6), e0233443. 10.1371/journal.pone.0233443

63. Scott, A., Sueiro Ballesteros, L., Bradshaw, M., Tsuji, C., Power, A., Lorriman, J., Love, J., Paul, D., Herman, A., Emanueli, C., & Richardson, R. J. (2021). In vivo characterization of endogenous cardiovascular extracellular vesicles in larval and adult zebrafish. *Arteriosclerosis*, Thrombosis, and Vascular Biology, 41(9), 2454–2468. 10.1161/ATVBAHA.121.316539

64. Sharma, P., Diergaarde, B., Ferrone, S., Kirkwood, J. M., & Whiteside, T. L. (2020). Melanoma cell-derived exosomes in plasma of melanoma patients suppress functions of immune effector cells. Scientific Reports, 10(1), 92. 10.1038/s41598-019-56542-4

65. Skog, J., Würdinger, T., van Rijn, S., Meijer, D. H., Gainche, L., Sena-Esteves, M., Curry, W. T., Carter, B. S., Krichevsky, A. M., & Breakefield, X. O. (2008). Glioblastoma microvesicles transport RNA and proteins that promote tumour growth and provide diagnostic biomarkers. Nature Cell Biology, 10(12), 1470–1476. 10.1038/ncb1800

66. Takahashi, Y., Nishikawa, M., Shinotsuka, H., Matsui, Y., Ohara, S., Imai, T., & Takakura, Y. (2013). Visualization and in vivo tracking of the exosomes of murine melanoma B16-BL6 cells in mice after intravenous injection. Journal of Biotechnology, 165(2), 77–84. 10.1016/j.jbiotec.2013.03.013

67. Thomou, T., Mori, M. A., Dreyfuss, J. M., Konishi, M., Sakaguchi, M., Wolfrum, C., Rao, T. N., Winnay, J. N., Garcia-Martin, R., Grinspoon, S. K., Gorden, P., & Kahn, C. R. (2017). Adipose-derived circulating miRNAs regulate gene expression in other tissues. Nature, 542(7642), 450–455. 10.1038/nature21365

68. Tiash, S., Patel, S. A., Russo, M., Suresh, A., Pang, B., Pai, Y.-L., Jia, W., Field, R. L., Pietka, T., Abumrad, N. A., Smith, G. I., Samovski, D., Klein, S., Brestoff, J. R., & Crewe, C. (2026). Immune cells regulate circulating adipocyte extracellular vesicle levels in response to metabolic shifts. Cell Metabolism, 38(5), 929–943.e8. 10.1016/j.cmet.2026.02.008

69. Tkach, M., & Théry, C. (2016). Communication by extracellular vesicles: where we are and where we need to go. Cell, 164(6), 1226–1232. 10.1016/j.cell.2016.01.043

70. van Niel, G., Carter, D. R. F., Clayton, A., Lambert, D. W., Raposo, G., & Vader, P. (2022). Challenges and directions in studying cell-cell communication by extracellular vesicles. Nature Reviews. Molecular Cell Biology, 23(5), 369–382. 10.1038/s41580-022-00460-3

71. Van Rooijen, N., & Sanders, A. (1994). Liposome mediated depletion of macrophages: mechanism of action, preparation of liposomes and applications. Journal of Immunological Methods, 174(1–2), 83–93. 10.1016/0022-1759(94)90012-4

72. Verweij, F. J., Revenu, C., Arras, G., Dingli, F., Loew, D., Pegtel, D. M., Follain, G., Allio, G., Goetz, J. G., Zimmermann, P., Herbomel, P., Del Bene, F., Raposo, G., & van Niel, G. (2019). Live Tracking of Inter-organ Communication by Endogenous Exosomes In Vivo. Developmental Cell, 48(4), 573–589.e4. 10.1016/j.devcel.2019.01.004

73. Vitale, S. R., Helmijr, J. A., Gerritsen, M., Coban, H., van Dessel, L. F., Beije, N., van der Vlugt-Daane, M., Vigneri, P., Sieuwerts, A. M., Dits, N., van Royen, M. E., Jenster, G., Sleijfer, S., Lolkema, M., Martens, J. W. M., & Jansen, M. P. H. M. (2021). Detection of tumor-derived extracellular vesicles in plasma from patients with solid cancer. BMC Cancer, 21(1), 315. 10.1186/s12885-021-08007-z

74. Wang, W.-L. W., Sorokin, I., Aleksic, I., Fisher, H., Kaufman, R. P., Winer, A., McNeill, B., Gupta, R., Tilki, D., Fleshner, N., Klotz, L., DiRienzo, A. G., & Tenniswood, M. (2020). Expression of Small Noncoding RNAs in Urinary Exosomes Classifies Prostate Cancer into Indolent and Aggressive Disease. The Journal of Urology, 204(3), 466–475. 10.1097/JU.0000000000001020

75. Yang, S., Che, S. P. Y., Kurywchak, P., Tavormina, J. L., Gansmo, L. B., Correa de Sampaio, P., Tachezy, M., Bockhorn, M., Gebauer, F., Haltom, A. R., Melo, S. A., LeBleu, V. S., & Kalluri, R. (2017). Detection of mutant KRAS and TP53 DNA in circulating exosomes from healthy individuals and patients with pancreatic cancer. Cancer Biology & Therapy, 18(3), 158–165. 10.1080/15384047.2017.1281499

76. Yoshimura, A., Adachi, N., Matsuno, H., Kawamata, M., Yoshioka, Y., Kikuchi, H., Odaka, H., Numakawa, T., Kunugi, H., Ochiya, T., & Tamai, Y. (2018). The Sox2 promoter-driven CD63-GFP transgenic rat model allows tracking of neural stem cell- derived extracellular vesicles. Disease Models & Mechanisms, 11(1). 10.1242/dmm.028779

77. Yoshimura, A., Kawamata, M., Yoshioka, Y., Katsuda, T., Kikuchi, H., Nagai, Y., Adachi, N., Numakawa, T., Kunugi, H., Ochiya, T., & Tamai, Y. (2016). Generation of a novel transgenic rat model for tracing extracellular vesicles in body fluids. Scientific Reports, 6, 31172. 10.1038/srep31172

78. Yuana, Y., Böing, A. N., Grootemaat, A. E., van der Pol, E., Hau, C. M., Cizmar, P., Buhr, E., Sturk, A., & Nieuwland, R. (2015). Handling and storage of human body fluids for analysis of extracellular vesicles. Journal of Extracellular Vesicles, 4, 29260. 10.3402/jev.v4.29260

79. Zarovni, N., Mladenović, D., Brambilla, D., Panico, F., & Chiari, M. (2025). Stoichiometric constraints for detection of EV-borne biomarkers in blood. Journal of Extracellular Vesicles, 14(2), e70034. 10.1002/jev2.70034

